# A zero-parameter biophysical model outperforms learned protein structural alignments

**DOI:** 10.64898/2026.12.03.771265

**Authors:** Ron S. Boger, Jennifer A. Doudna

## Abstract

Protein structure search identifies distant homologs with shared biological activities. Across hundreds of millions of predicted structures, fast tools increasingly rely on deep learning to embed proteins or compress 3D folds into discrete structural alphabets. Here we show that a simple, training-free, zero-parameter biophysical model (`0p`), built directly from local *C*_*α*_-only backbone geometry and paired with standard Smith–Waterman alignment, outperforms Foldseek’s 3Di in remote fold retrieval and exact residue alignment while prefiltering faster at comparable search speed. `0p` extends unchanged to multi-domain proteins and complexes. On deeply divergent CRISPR–Cas nucleases, `0p` recovers 22 of 40 ancestral Cas13an pairs among the top five database hits (versus 2 of 40 for exhaustive Foldseek) and improves exact RuvC/HNH active-site alignment accuracy (15 of 30 versus 9 of 30). Free of learned structural parameters, `0p` offers an accurate, fast, and interpretable foundation for protein discovery across structural databases.

## 1 Introduction

Comparing 3D protein structures reveals evolutionary relationships that sequence alignment misses. Because folds and catalytic geometries evolve far more slowly than amino-acid sequences, structure search allows biologists to annotate proteins of unknown function, map distant families across the tree of life, and trace protein ancestry. With AlphaFold2 [1] and the AlphaFold Protein Structure Database [2] providing hundreds of millions of predicted structures, two practical questions emerge: can a search recover distant relatives fast enough for proteome-scale databases, and does its alignment place catalytic residues in the right register? Classical 3D aligners such as DALI [3, 4] and TM-align [5] recover many remote relatives, but pairwise coordinate optimization is too slow for large databases and struggles across multi-domain rearrangements [6, 7]. Two fast search strategies have addressed this. Neural embedding models map proteins into learned vector spaces that capture global fold similarity [8–10]. In parallel, Foldseek [11] adapted fast sequence-search software (MMseqs2 [12]) by translating 3D backbones into a learned 20-letter structural alphabet (3Di) for word-based prefiltering and Smith–Waterman local alignment [13, 14]. Structure-aware protein language models and aligners (including SaProt [15], ProstT5 [16], and LoL-align [17]) now build on 3Di directly.

Discretizing 3D structure into 20 letters loses geometric information at four points. First, assigning each residue to a single nearest spatial neighbor creates a step function: small backbone shifts can swap the winning neighbor and flip a residue’s letter. Second, collapsing continuous 3D poses into 20 discrete states flattens contact distances and angles inside each state while introducing hard score jumps at letter boundaries. Third, Foldseek’s 10 input features are mirror-invariant and unnormalized by chain length, so they cannot distinguish right- from left-handed crossovers or separate a short hairpin from a domain-spanning contact across chains of different sizes. Fourth, Foldseek’s discrete prefilter requires matching short 3Di words on the same diagonal and caps shortlists at 1,000 candidates [11, 12]; when loops or packing angles drift across letter boundaries, half of distant same-Fold relatives (50.0% on SCOPe40) are missed by the prefilter (Supplementary Table S1c).

We wondered whether learned weights, discrete structural alphabets, or database-fitted statistics are needed for fast and sensitive structure search, or whether simple, closed-form biophysical geometry alone is sufficient. We replace Foldseek’s learned 3Di alphabet with a training-free, zero-parameter geometric representation (`0p`) over each residue’s four closest spatial neighbors, computed from *C*_*α*_ coordinates alone: 10 geometric measurements (angles, distance, sequence separation, and mirror-sensitive handedness), standardized into dimensionless *z*-scores against an idealized unfolded polymer [18], expanded with all 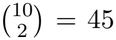 pairwise products, and blended across neighbors with smooth Gaussian weights. Each residue becomes an interpretable 55-dimensional unit vector whose dot products feed directly into standard Smith–Waterman alignment, while each chain’s residue vectors are aggregated via fixed projections into a 512-dimensional vector for fast cosine prefiltering [19, 20]. This continuous representation cuts coordinate-noise descriptor flips 68-fold (*K* = 4 versus *K* = 1 in 55D), retains 5.6–10.6× more long-range contact geometry than 3Di, and runs prefiltering 14 × –66× faster in zero-fit `float32` (9.7 × –28.5× in 4×-smaller 8-bit; 0.059–0.323 versus 3.12–3.90 ms/query) with higher remote recall, at comparable end-to-end latency for matched 3D-alignment counts (or 1.26 × –1.35× faster than default Foldseek at a 500-candidate shortlist). Across monomer, multi-domain, and quaternary complex benchmarks, `0p` achieves stronger remote fold detection and curated residue alignment quality than Foldseek’s 3Di alphabet while performing comparably to Foldseek-Multimer on quaternary complex retrieval. On highly divergent Class 2 CRISPR–Cas nucleases with conserved catalytic cores [21], `0p` recovers 22 of 40 canonical-to-ancestral Cas13–Cas13an pairs with fewer than five false positives (versus 2 of 40 for exhaustive Foldseek; comparable to slow `DaliLite.v5` at 23 of 40), aligns all eight Cas13 catalytic clefts within four residues, and improves exact RuvC/HNH active-site alignment accuracy (15 of 30 versus 9 of 30; 50.0% versus 30.0%), even when catalytic residues are mutated.

## 2 Results

`0p` searches in two stages. Stage 1 selects candidate chains: it pools each chain’s 55-dimensional residue vectors via fixed random projections into one 512-dimensional unit vector (Methods) and shortlists targets by cosine similarity. Stage 2 aligns individual residues within each candidate: it forms the all-pairs residue dot-product matrix (*QT*^*⊤*^) between a query of length *L*_*Q*_ and a target of length *L*_*T*_ and finds the best local alignment by affine-gap Smith–Waterman dynamic programming [13, 14], similar to Foldseek and other bioinformatic search tools. Throughout, **local-only** scoring aligns residues from their 55D local neighborhood vectors alone without 3D coordinate fitting, whereas **3D-rescored** alignment multiplies that score by a combined TM-score [5] and LDDT [22] after rigid-body 3D superposition. Both modes are tested with structure alone (**structure-only**) or with BLOSUM62 sequence weights (**+sequence**, at Foldseek’s weight *w*_AA_ = 1.4), and benchmarked against both **default** (prefiltered) and **exhaustive** (no-dropout) Foldseek.

`0p` contains zero trained weights, learned alphabets, or database-fitted statistics; its four fixed architectural settings (*K* = 4 neighbors, the 55D basis, the 512D pooling layout, and the 55 cos −20 alignment score, with Gaussian scale *σ*_vc_ = 4.0 Å set a priori and a constant-free *C*_*α*_ virtual center) were verified on development panels (999 SCOPe40 v2.01 queries across 89 folds and 1,000 CATH v4.2.0 S40 queries; Methods) while holding out 10,203 SCOPe40 queries. Following Foldseek [11], we benchmark database-scale monomer search against fast structure-to-structure aligners (Foldseek and LoL-align) rather than label-supervised retrieval embeddings [8–10], while evaluating slow pairwise 3D optimizers (`DaliLite.v5` [3, 4] and `TM-align` [5]) on our CRISPR–Cas benchmarks below. Across both databases, evaluation levels progress from close sequence-recognizable relatives (**Family** in SCOPe; **S35**, the 35% sequence-identity cluster forming the finest evaluated level of non-redundant CATH S40), to distant evolutionary homologs (**Superfamily** / **Homology**), to proteins sharing the same overall 3D architecture (**Fold** / **Topology**). For each query, **ROC5** averages the fraction of true relatives recovered before the first through fifth false hit, with differences reported in percentage points (pp; ROC1 in Extended Data Fig. 1). Throughout, **exclusive** Fold or Topology positives share Fold/Topology while differing at Superfamily/Homology, whereas **inclusive** positives include all relatives at that level. Unless otherwise noted, all reported retrieval and alignment gains have 95% fold- or topology-cluster bootstrap confidence intervals excluding zero (full CIs in Supplementary Tables S1–S7).

### 2.1 *C*_*α*_-only four-neighbor geometry and polymer-null centering

We first asked what local geometry a residue needs to describe its 3D environment without training a neural network. For each residue *i*, 0p finds up to *K* = 4 closest spatial partner residues *j*_*a*_ and blends them with smooth Gaussian weights (*σ*_vc_ = 4.0 Å; Fig. 1a, Table 1, and Methods), so small backbone shifts cannot abruptly swap a residue’s single nearest partner. Partners are ranked by distance between **virtual side-chain centers**, computed for each residue *i* from *C*_*α*_ coordinates alone by reflecting the midpoint of its two chain neighbors *x*_*i−*1_ and *x*_*i*+1_ through 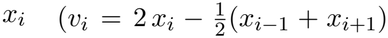, with *v*_*i*_ = *x*_*i*_ at chain termini or missing-residue backbone breaks). Excluding adjacent peptide-bonded residues (*i* ± 1) keeps partner selection focused on side-chain packing rather than covalent backbone proximity. Unlike Foldseek’s virtual center, which sits 3.07 Å from *C*_*α*_ at an angle and scale selected on SCOPe and requires backbone *N* and *C* atoms, this midpoint reflection has no fitted constants and adapts to local curvature (about 2.7 Å outward from *α*-helices, under 2 Å on extended *β*-strands). As a result, *C*_*α*_-only traces (such as cryo-EM backbones or coarse-grained models) yield bit-identical descriptors to full-backbone inputs. For each partner *j*, we compute 10 physical measurements from the local *C*_*α*_ backbones around *i* and *j* using unit bond vectors *u*_1_–*u*_5_ (length 1, encoding bond direction only, not bond length): four backbone angles, one *C*_*α*_–*C*_*α*_ distance, three sequence-separation terms, and two mirror-sensitive handedness terms (Fig. 1a,b and Table 1). Seven match Foldseek’s inputs (computed here between 0p’s reflected virtual-center partners); 0p drops three redundant Foldseek terms (central bend *u*_1_ · *u*_2_, which over-weights generic helix-to-helix matching once four neighbors are blended, and connector cosines *u*_1_ · *u*_5_, *u*_3_ · *u*_5_; Supplementary Table S1b(i)) and adds fractional contact span (| *j*_*a*_ − *i*| */L*, separating local hairpins from domain-spanning contacts), crossing twist *χ*_1_ (right- versus left-handed strand crossover), and sheet-face hemisphere *χ*_2_ (which face of the local backbone plane a neighbor packs onto; Fig. 1b and Table 1).

**Table 1:**
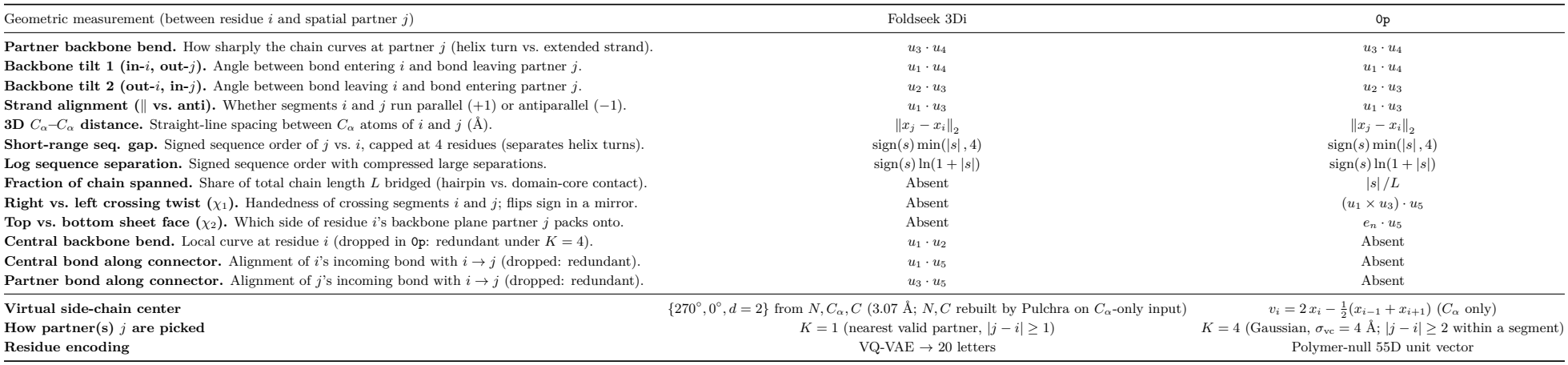
Side-by-side comparison of local geometric features and residue encoding in Foldseek 3Di and 0p. Here *i* is the residue being encoded and *j* is a spatial partner ranked by virtual side-chain center distance (virtual-center and partner-selection conventions in the last rows). Using *C*_*α*_ coordinates *x*_*k*_, signed sequence gap *s* = *j* − *i*, and chain length *L*, unit bond vectors are 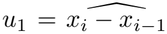 and 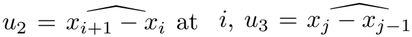 and 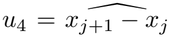 at *j*, connector 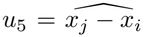, and bend-plane normal 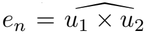 (all unit length, where 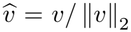 normalizes a vector to length 1). Stock Foldseek 3Di accepts any valid partner *j* ≠ *i*, including adjacent residues (|*j* − *i*| ≥ 1), and keeps only the single nearest (*K* = 1); `0p` excludes adjacent peptide-bonded residues within the same contiguous segment (|*j* − *i*| ≥ 2) and blends the *K* = 4 nearest with Gaussian weights. All 45 pairwise cross-products and their geometric meanings are catalogued in Supplementary Table S1b(ii), with fallback rules and pruning ablations in Methods and Supplementary Table S1b(i).

| Geometric measurement (between residue *i* and spatial partner *j*) | Foldseek 3Di | 0p |
|---|---|---|
| **Partner backbone bend.** How sharply the chain curves at partner *j* (helix turn vs. extended strand). | *u*<sub>3</sub> · *u*<sub>4</sub> | *u*<sub>3</sub> · *u*<sub>4</sub> |
| **Backbone tilt 1 (in-*i*, out-*j*).** Angle between bond entering *i* and bond leaving partner *j*. | *u*<sub>1</sub> · *u*<sub>4</sub> | *u*<sub>1</sub> · *u*<sub>4</sub> |
| **Backbone tilt 2 (out-*i*, in-*j*).** Angle between bond leaving *i* and bond entering partner *j*. | *u*<sub>2</sub> · *u*<sub>3</sub> | *u*<sub>2</sub> · *u*<sub>3</sub> |
| **Strand alignment (∥ vs. anti).** Whether segments *i* and *j* run parallel (+1) or antiparallel (−1). | *u*<sub>1</sub> · *u*<sub>3</sub> | *u*<sub>1</sub> · *u*<sub>3</sub> |
| **3D** *C*<sub>α</sub>–*C*<sub>α</sub> **distance.** Straight-line spacing between *C*<sub>α</sub> atoms of *i* and *j* (Å). | ‖*x*<sub>*j*</sub> − *x*<sub>*i*</sub>‖<sub>2</sub> | ‖*x*<sub>*j*</sub> − *x*<sub>*i*</sub>‖<sub>2</sub> |
| **Short-range seq. gap.** Signed sequence order of *j* vs. *i*, capped at 4 residues (separates helix turns). | sign(*s*) min(\|*s*\|, 4) | sign(*s*) min(\|*s*\|, 4) |
| **Log sequence separation.** Signed sequence order with compressed large separations. | sign(*s*) ln(1 + \|*s*\|) | sign(*s*) ln(1 + \|*s*\|) |
| **Fraction of chain spanned.** Share of total chain length *L* bridged (hairpin vs. domain-core contact). | Absent | \|*s*\|/*L* |
| **Right vs. left crossing twist (*χ*<sub>1</sub>).** Handedness of crossing segments *i* and *j*; flips sign in a mirror. | Absent | (*u*<sub>1</sub> × *u*<sub>3</sub>) · *u*<sub>5</sub> |
| **Top vs. bottom sheet face (*χ*<sub>2</sub>).** Which side of residue *i*'s backbone plane partner *j* packs onto. | Absent | *e*<sub>*n*</sub> · *u*<sub>5</sub> |
| **Central backbone bend.** Local curve at residue *i* (dropped in 0p: redundant under *K* = 4). | *u*<sub>1</sub> · *u*<sub>2</sub> | Absent |
| **Central bond along connector.** Alignment of *i*'s incoming bond with *i* → *j* (dropped: redundant). | *u*<sub>1</sub> · *u*<sub>5</sub> | Absent |
| **Partner bond along connector.** Alignment of *j*'s incoming bond with *i* → *j* (dropped: redundant). | *u*<sub>3</sub> · *u*<sub>5</sub> | Absent |
| **Virtual side-chain center** | {270°, 0°, *d* = 2} from *N*, *C*<sub>α</sub>, *C* (3.07 Å; *N*, *C* rebuilt by Pulchra on *C*<sub>α</sub>-only input) | *v*<sub>*i*</sub> = 2 *x*<sub>*i*</sub> − ½(*x*<sub>*i*−1</sub> + *x*<sub>*i*+1</sub>) (*C*<sub>α</sub> only) |
| **How partner(s) *j* are picked** | *K* = 1 (nearest valid partner, \|*j* − *i*\| ≥ 1) | *K* = 4 (Gaussian, *σ*<sub>vc</sub> = 4 Å; \|*j* − *i*\| ≥ 2 within a segment) |
| **Residue encoding** | VQ-VAE → 20 letters | Polymer-null 55D unit vector |

**Figure 1:**
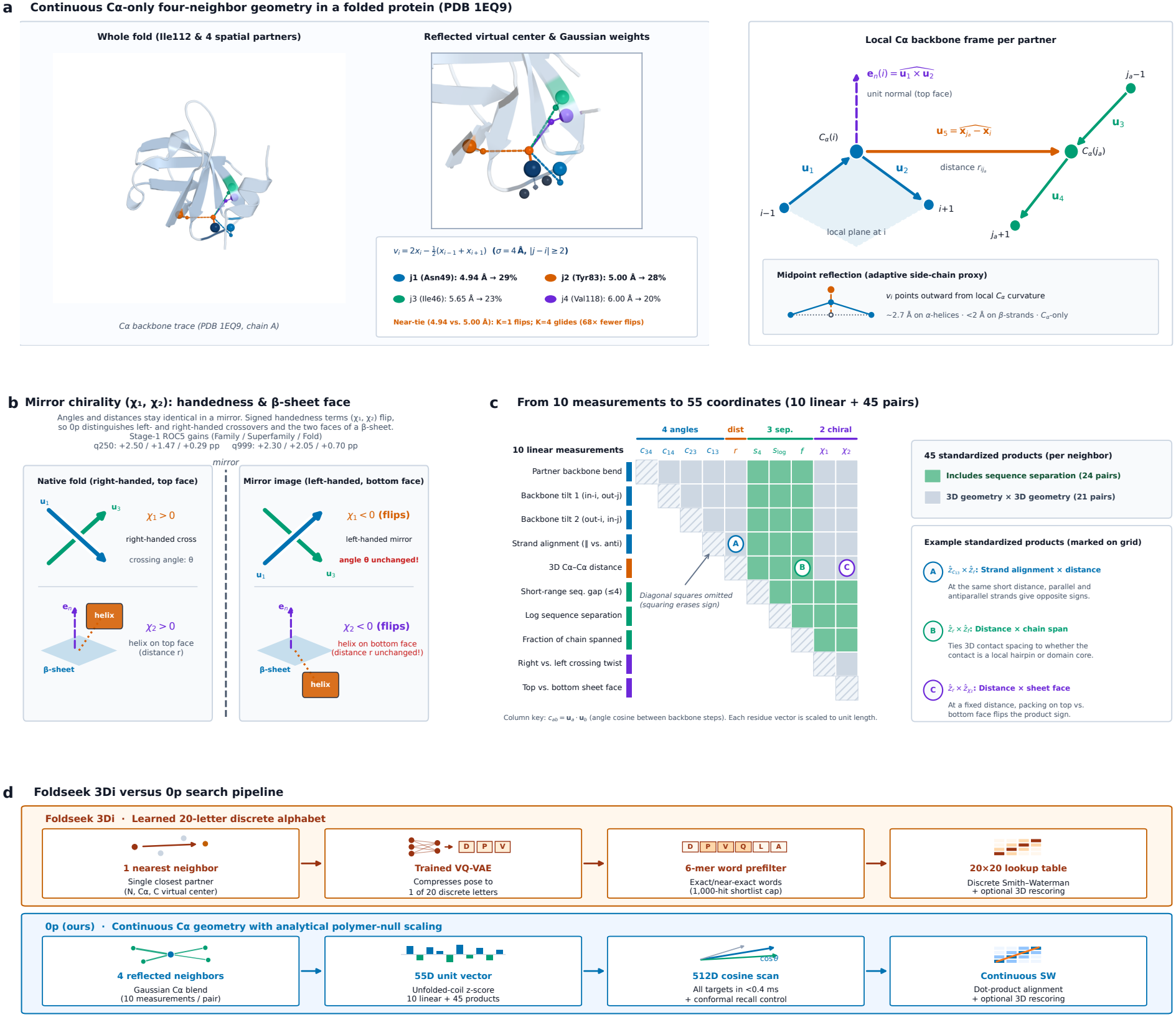
Zero-parameter (0p) local 3D geometry, 55D coordinate anatomy, and Foldseek versus 0p pipeline. **a**, Real-protein example (PDB `1EQ9`, chain A, residue Ile112) showing the *C*_*α*_ midpoint-reflection virtual center 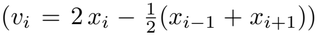 and its *K* = 4 closest non-adjacent spatial partners weighted by a *σ*_vc_ = 4.0 Å Gaussian kernel (left and middle, highlighting the 4.94 versus 5.00 Å near-tied closest-partner pair where single-partner *K* = 1 flips while *K* = 4 glides, cutting coordinate-noise flips 68-fold across 999 SCOPe40 domains), paired with the local *C*_*α*_ backbone vectors (**u**_1_–**u**_5_), plane normal **e**_*n*_(*i*), and distance 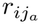 (right). **b**, Mirror-odd chirality terms (*χ*_1_, *χ*_2_) invert under reflection while angles and distances remain unchanged; removing them lowers standalone Stage-1 Family / Superfamily / Fold ROC5 by 2.50 / 1.47 / 0.29 pp on the 250-query SCOPe40 panel (2.30 / 2.05 / 0.70 pp on 999 queries). **c**, The 10 linear measurements plus 45 off-diagonal pairwise products (24 separation-coupled in teal; 21 pure 3D in light grey; 10 diagonal squares hatched out) and three example products (`A–C`; ablations in Supplementary Table S1b). **d**, Visual comparison of the four-step Foldseek 3Di and continuous `0p` search pipelines.

Before averaging across the four neighbors, each measurement is converted to a dimensionless *z*-score using closed-form reference means and standard deviations from an idealized unfolded 3D **polymer null** [18] (a random, unfolded chain of the same length *L* with no folded secondary structure; Supplementary Note 1), preserving contrast across *α*-helices and *β*-sheets without fitting to known structures. We then compute all 45 pairwise products of these 10 *z*-scores (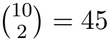, *z*_*r*_*z*_*c*_ for *r < c*; Fig. 1c and Supplementary Table S1b(ii)). Each product captures joint deviations of two features at the same contact (for instance, at a shorter-than-average distance, parallel and antiparallel backbone steps take opposite signs for distance times orientation) without mixing features across different neighbors. Gaussian-averaging the 10 linear terms and 45 off-diagonal products across the four neighbors and normalizing to unit length gives a 55-dimensional unit vector (omitting self-squares 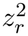; Fig. 1c and Supplementary Table S1b) that replaces Foldseek’s learned 20-letter pipeline with continuous vector prefiltering and alignment (Fig. 1d).

Ablations isolate the contribution of each component (Fig. 1a,b, Extended Data Fig. 2, and Supplementary Tables S1, S1a,b,e). Reducing *K* = 4 to *K* = 1, dropping pairwise products, or omitting contact span each lowers local-only exhaustive SCOPe40 Superfamily and Fold ROC5 by 2.3–20.1 pp (Extended Data Fig. 2c and Supplementary Table S1b(i)), while chirality lifts standalone Stage-1 Superfamily ROC5 by +1.47 to +2.05 pp (Fig. 1b and Supplementary Table S1b(iii)). Within pairwise terms, every cross-product family contributes positively to +sequence 3D-rescored Fold ROC5 on the 250-query ablation control, with 65% of the +2.6 pp gain over the 10D linear basis (0.223 versus 0.196) coming from the 24 separation-coupled products (Supplementary Table S1b(vi)). Neighbor-count and smooth-decay sensitivity sweeps confirm that *K* = 4 gives the highest local-only Family and Superfamily ROC5 and reaches the 3D-rescored Fold plateau (0.223 versus 0.153 at *K* = 1, matching 0.223 at *K* = 6) while avoiding distant-tail blurring from uncapped Gaussian decay or an 8 Å hard radius (Supplementary Table S1b(vii)). In two-stage search, scaling against an unfolded polymer beats raw Ångström inputs, uncentered unitless bounds, and empirical PDB standardization (110 fitted statistics) on SCOPe40 Fold ROC5 (0.223 versus 0.122, 0.189, and 0.194 on 250 queries; 0.209 versus 0.178 unitless and 0.176 corpus *z* on 999 queries) and MALISAM exact *F*_1_ (0.435 versus 0.385 and 0.410; Extended Data Fig. 2a,b and Supplementary Table S1), because folded-protein centering subtracts away shared *α*-helix and *β*-sheet geometry (in local-only exhaustive alignment without 3D rescoring, the two pruned 55D bases are close at 0.174 versus 0.182; Extended Data Fig. 2c).

Two direct tests show why smooth four-neighbor 55D descriptors outperform single-partner 3Di. In a folded core, a residue’s first and second closest spatial neighbors are often nearly tied in distance, so a 0.20 Å coordinate shift swaps which neighbor is closer on 14.5% of residues across 999 SCOPe40 domains (159,857 residues). A single-partner encoder (*K* = 1) discards the runner-up and abruptly switches to describing an unrelated neighbor (flipping 11.20% of descriptors past cos *<* 0.5), whereas smooth four-neighbor Gaussian averaging turns a near-tie swap into a small weight shift, cutting flips 68-fold to 0.16% (Fig. 1a and Supplementary Table S1e(ii)). Separately, across 71,617 nearest long-range contacts in 599 domains (|*j*_1_ − *i*| ≥ 6), 3Di retains local backbone bend (63.1% *R*^2^ versus 54.1% for 0p) but discards 83.5–92.0% of distance, contact-span, and handedness variance, whereas linear readouts from 0p’s 55D vector retain 83.7–93.2% of that variance, 5.6–10.6× higher *R*^2^ than 3Di (Supplementary Table S1e(i)).

Replacing Foldseek’s *N, C*-dependent virtual center with the constant-free *C*_*α*_ midpoint reflection removes all dependence on backbone *N* and *C* atoms: descriptors are bit-identical on *C*_*α*_-only traces without the Pulchra reconstruction required by stock Foldseek, avoiding the drop to 0.114 Fold ROC5 seen in a no-reconstruction control in which Foldseek’s virtual center falls back to *C*_*α*_. It also improves held-out SCOPe40 and CATH S40 retrieval (+0.70 pp held-out SCOPe40 Fold, +1.19 pp CATH Homology) and curated alignment on all three panels (exact *F*_1_ +0.95 / +2.06 / +5.86 pp on HOMSTRAD / MALIDUP / MALISAM), at the cost of shorter local extensions across deeply split CRISPR–Cas domains (Extended Data Fig. 2d, Supplementary Note 7.3, and Supplementary Table S1b(v)). Excluding adjacent peptide-bonded residues (*i* ± 1) matters as well: without it, these immediate chain neighbors occupy 17.4% of *K* = 4 slots and Fold ROC5 drops by 1.2 pp (0.223 versus 0.211 under a Δ ≥ 1 polymer null; 0.216 under the Δ ≥ 2 null; Supplementary Table S1b(viii)).

### 2.2 Two-stage homology retrieval across SCOPe40 and CATH S40

Finding distant evolutionary relatives in a proteome database requires a fast prefilter that retains divergent folds and an aligner that ranks true homologs above unrelated decoys. Stage 1 pools four chain-level summaries of each chain’s *L* × 55 residue descriptors (mean, feature covariances, lagged autocorrelations, and coarse positional Fourier modes) via fixed deterministic projections into one 512-dimensional unit vector (Methods). Comparing Stage-1 shortlists at identical candidate budgets (*k*_*q*_) shows substantial prefilter loss in 3Di word indexing: Foldseek omits 50.0% of exclusive same-Fold positives in all-vs-all SCOPe40 and 71.8% of exclusive same-Topology positives in CATH S40 (Extended Data Table 1 and Supplementary Table S1c). At matched budgets, cosine similarity over `0p` domain vectors lifts shortlist recall by +9.3 pp on SCOPe40 Fold (59.3% versus 50.0% in zero-fit `float32`) and +6.9 pp on CATH Topology (35.1% versus 28.2%), while trailing slightly on all-vs-all SCOPe40 Superfamily recall (76.4% versus 76.9%) and matching CATH S35 (99.2% versus 99.1%).

In Stage 2, continuous 0p replaces 3Di’s 20 × 20 lookup table with the linear score 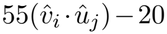 on Foldseek’s (21.0, 2.1) gap scale (Methods, Supplementary Note 7.3, and Supplementary Tables S8c,d), so matching cores 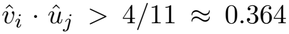, the zero-score threshold rounded from the analytical unfolded random-coil polymer-null offset) score positively while unrelated pairs terminate cleanly. In exhaustive all-pairs search without any prefilter (999 SCOPe40 development queries against 11,202 domains; 1,000 CATH S40 queries against 30,744 domains), 3D-rescored 0p outperforms exhaustive Foldseek at every SCOPe40 level (structure-only Family / Superfamily / Fold ROC5 0.901 / 0.674 / 0.235, +4.22 / +7.14 / +5.95 pp; +sequence 0.912 / 0.688 / 0.235, +1.58 / +5.66 / +6.47 pp). On CATH S40, 0p lifts Homology and Topology by +5.71 and +4.21 pp structure-only (0.752 and 0.191) and by +4.82 and +4.55 pp +sequence (0.760 and 0.190), while trailing by 0.30 pp on near-saturated +sequence S35 (0.995 versus 0.998; Supplementary Table S1d). Even in local-only 1D Smith–Waterman alignment without 3D superposition or rescoring, structure-only 0p (*w*_AA_ = 0) outperforms local-only Foldseek 3Di across all six SCOPe40 and CATH levels by +1.1 to +11.1 pp (0.870 / 0.602 / 0.184 on SCOPe40; 0.991 / 0.714 / 0.162 on CATH S40); adding sequence scoring (*w*_AA_ = 1.4, BLOSUM62) keeps 0p ahead on SCOPe40 Family, Superfamily, and Fold (+1.5 / +5.9 / +6.0 pp) and CATH Homology and Topology (+5.8 / +4.9 pp), while 3Di+AA leads narrowly on near-saturated CATH S35 (0.998 versus 0.994; Supplementary Table S1d(i)).

In full two-stage 3D-rescored search at matched candidate counts *k*_*q*_ (Fig. 2a,b, Extended Data Fig. 1, Extended Data Table 1, and Supplementary Table S1d), 0p lifts +sequence Fold ROC5 on the 10,203 held-out SCOPe40 queries by +5.00 pp (0.144 to 0.194; 95% CI [+3.15, +6.67] pp) and structure-only Fold ROC5 by +4.34 pp (0.149 to 0.192), while held-out Superfamily rises +2.27 pp (0.583 to 0.606). Restricting to the 6,089 queries across the 1,105 folds unseen during development preserves the Fold gain (+6.41 pp +sequence, +5.33 pp structure-only), and excluding SCOPe40 queries that share a PDB chain with CATH development queries leaves it intact (+4.34 / +4.94 pp structure-only / +sequence on 9,935 held-out queries; +5.32 / +6.40 pp on 5,930 fold-disjoint queries; Supplementary Table S1d). On CATH S40 (1,000 queries), +sequence Homology ROC5 rises +4.47 pp (0.651 to 0.696) and Topology rises +4.02 pp (0.120 to 0.160; structure-only +3.96 pp), while S35 remains within 0.1 pp (0.989 versus 0.990). Classical coordinate aligners such as DaliLite.v5 require 1.15–4.11 CPU-core-hours per query against SCOPe40 decoys (Supplementary Tables S9a,b) and are evaluated directly on the targeted CRISPR–Cas panels below.

**Figure 2:**
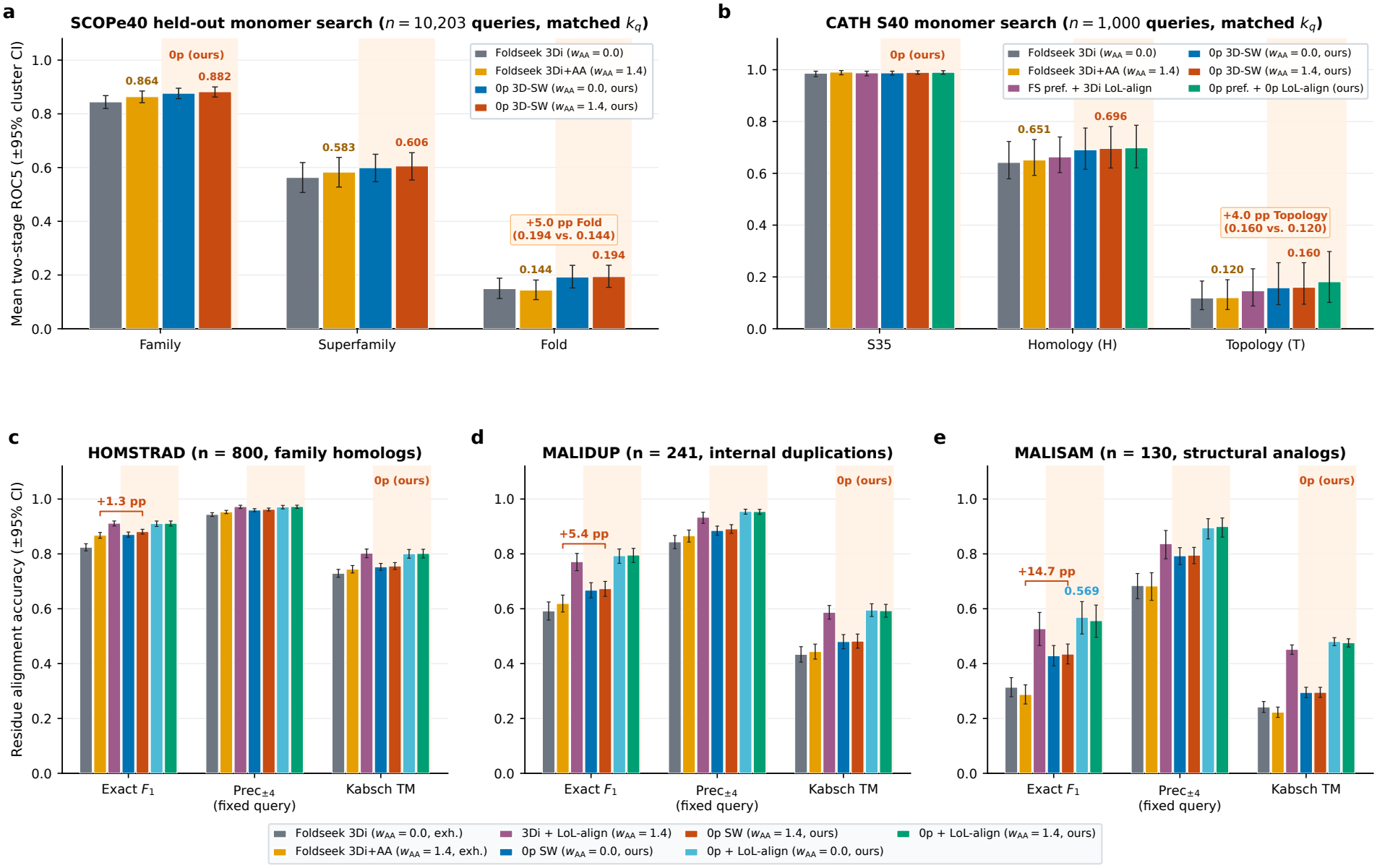
Monomer homology retrieval and curated per-residue alignment accuracy. **a**,**b**, Mean two-stage 3D-rescored ROC5 (±95% fold- or topology-cluster bootstrap CIs, 10,000 draws) at exact Foldseek-matched candidate counts *k*_*q*_ on 10,203 held-out SCOPe40 queries (**a**; Foldseek 3Di, Foldseek 3Di+AA, and `0p` at *w*_AA_ = 0.0 and 1.4; fold-disjoint subsets in the text and Supplementary Table S1d) and 1,000 CATH S40 development queries (**b**, also showing end-to-end LoL-align with each method’s own prefilter, purple `FS pref. + 3Di LoL-align` versus green `0p` `pref`. + `0p` `LoL-align;` the paired comparison on the shared `0p` shortlist is in Extended Data Fig. 1 and Supplementary Table S3d; ROC1 in Extended Data Fig. 1, latency in Extended Data Table 1). Light orange bands labeled `0p` `(ours)` mark `0p` arms in **a–e. c–e**, Exact residue-pair *F*_1_, fixed-query shift-tolerant precision (Prec_*±*4_, fraction of predicted pairs (*i, j*) whose target residue *j* lies within ±4 residues of query residue *i*’s reference partner *j*^*\**^, |*j* − *j*^*\**^| ≤ 4; two-chain Prec_*±*4_ in Supplementary Tables S3a–c), and rigid-body Kabsch TM-score computed over predicted aligned pairs (±95% grouped bootstrap CIs; Supplementary Tables S3a–c) on HOMSTRAD (*n* = 800, **c**), MALIDUP (*n* = 241, **d**), and MALISAM (*n* = 130, **e**), comparing `0p` Smith–Waterman and `0p` + LoL-align (*w*_AA_ = 0.0 and 1.4) against exhaustive Foldseek (`--exhaustive-search 1 -e inf`) and 3Di + LoL-align (*w*_AA_ = 1.4); brackets mark +sequence exact-*F*_1_ gains of `0p` over exhaustive Foldseek 3Di+AA (+1.3 / +5.4 / +14.7 pp).

A two-by-two prefilter-by-aligner swap at matched *k*_*q*_ separates candidate selection from alignment (Supplementary Table S1d(iii)). On the 999-query SCOPe40 development panel, 0p’s Stage-2 aligner carries the Fold gain even on Foldseek’s shortlist (0.205 versus 0.160 structure-only and 0.205 versus 0.157 +sequence; +4.49 and +4.83 pp), whereas 0p Stage 1 adds speed and conformal control with little additional Fold lift (+0.42 pp at both weights, CIs spanning zero; Foldseek on the 0p shortlist reaches 0.167 and 0.168) and a negligible Superfamily change (0.07 to 0.08 pp). On the larger CATH gallery, both stages contribute positively (Stage 1 adding +2.1 to +2.7 pp Topology and +1.6 to +2.4 pp Homology across both aligners; Stage 2 adding +2.1 to +2.7 pp Homology and +1.3 to +1.4 pp Topology on Foldseek’s shortlist, with the +sequence Topology CI spanning zero). 0p also plugs directly into external global aligners such as LoL-align [17]: on CATH S40, 0p + LoL-align reaches S35 / Homology / Topology ROC5 0.990 / 0.698 / 0.181, outperforming stock 3Di + LoL-align on the same 0p shortlist by +0.89 pp Homology (0.698 versus 0.689; 95% CI [+0.51, +1.39] pp; Supplementary Table S3d) at equal Topology (0.181 versus 0.182) and native Foldseek by +4.69 pp Homology (0.698 versus 0.651; Fig. 2b and Extended Data Fig. 1), while matching stock 3Di + LoL-align on single-domain SCOPe40 (250 queries: 0.876 / 0.633 / 0.242 versus 0.874 / 0.630 / 0.242; Supplementary Table S3d).

### 2.3 Residue-level alignment across curated structural panels

Accurate ranking alone is insufficient if the residue alignment is shifted: building structural models, transferring annotations, and designing mutants require placing individual residues in the right register. We evaluated local-only alignment accuracy on three human-curated benchmarks of increasing divergence: HOMSTRAD homologs (*n* = 800) [23], MALIDUP internal duplications (*n* = 241) [24], and MALISAM structural analogs (*n* = 130) [25] (Fig. 2c–e and Supplementary Tables S3a–c).

The gain in exact residue-pair *F*_1_ grows on more divergent pairs, even against exhaustive Foldseek (no prefilter). Structure-only 0p lifts exact *F*_1_ by +4.7 pp on HOMSTRAD (0.824 to 0.870), +7.6 pp on MALIDUP (0.592 to 0.668), and +11.5 pp on MALISAM (0.314 to 0.429); with +sequence scoring, gains are +1.3 pp, +5.4 pp, and +14.7 pp (0.287 to 0.435 on MALISAM, where BLOSUM62 pulls Foldseek down). Aligned LDDT also favors 0p on all three panels at both weights (structure-only / +sequence: HOMSTRAD 0.783 / 0.786 versus 0.754 / 0.770; MALIDUP 0.643 / 0.646 versus 0.602 / 0.630; MALISAM 0.504 / 0.510 versus 0.475 / 0.505). Under prefiltered Foldseek (`-e inf`), 3Di word matching drops 25/800 HOMSTRAD, 25/241 MALIDUP, and 34/130 MALISAM pairs, lowering +sequence *F*_1_ to 0.843, 0.567, and 0.229. Pairing either representation with the slower global aligner LoL-align [17] lifts *F*_1_ sharply on divergent pairs, since global aligners enforce whole-chain distance consistency across long loops and hinges. 0p + LoL-align matches stock 3Di + LoL-align on HOMSTRAD (0.911 +sequence and 0.911 structure-only versus 0.912) and outperforms it on MALIDUP (0.796 versus 0.771, +2.4 pp; 0.793 structure-only) and MALISAM (0.556 versus 0.527, +2.9 pp; 0.569 structure-only, +4.2 pp; paired CIs on the 130-pair panel span zero; Fig. 2c–e).

### 2.4 Ancestral Cas13an and divergent Class 2 CRISPR–Cas nucleases

To test whether these retrieval and alignment gains carry over to biological discovery, we examined divergent microbial defense nucleases, where sequence identity falls into the twilight zone and function depends on aligning a handful of split catalytic residues. In the study that identified ancestral Cas13an [21], Foldseek did not recover significant hits between canonical Cas13 ribonucleases and Cas13an candidates; slow DALI searches instead detected their conserved bipartite R-X_4–5_-H HEPN ribonuclease motifs, guiding biochemical validation. We evaluated Cas13an discovery alongside two Class 2 nuclease benchmarks constructed here (Fig. 3 and Supplementary Note 8).

**Figure 3:**
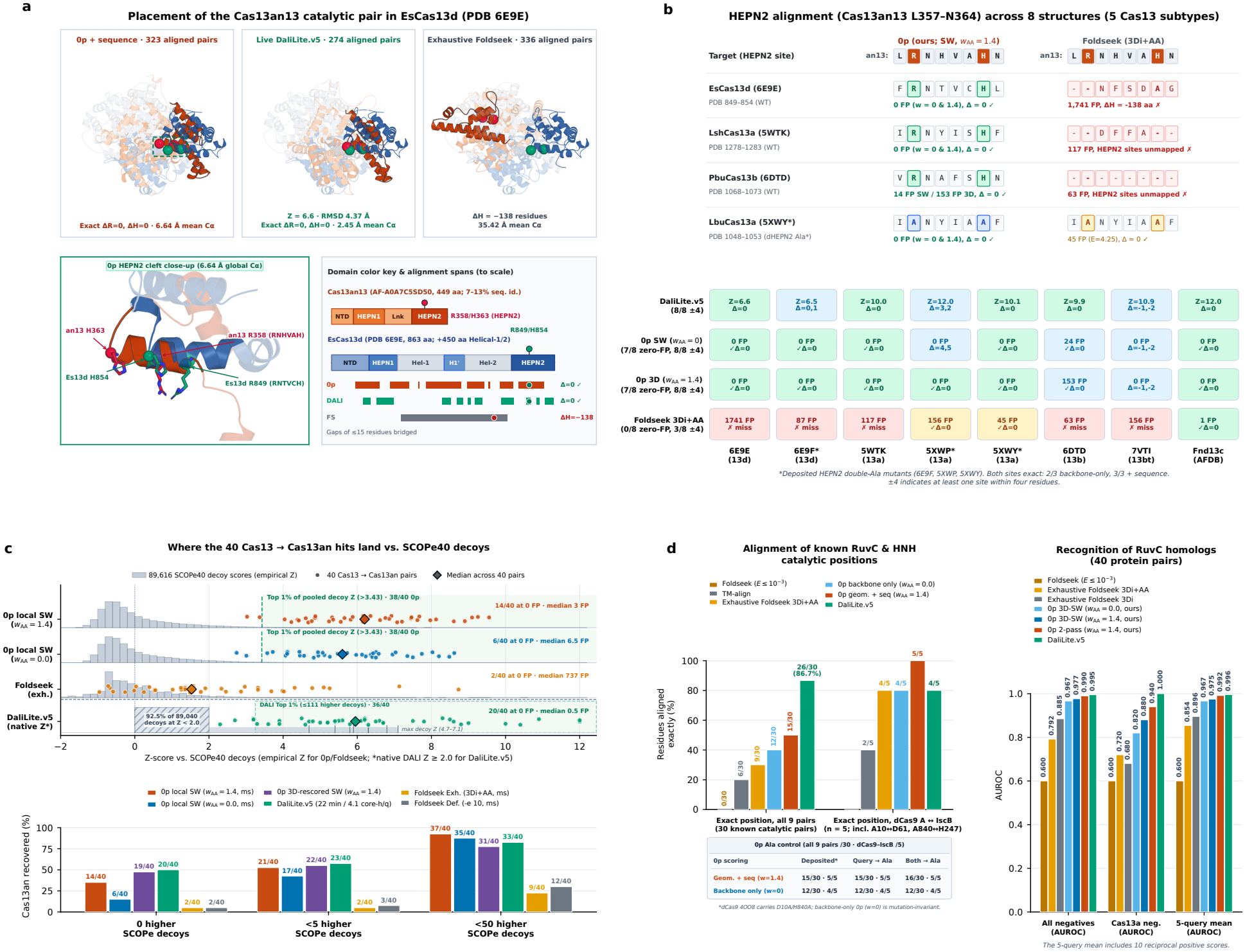
Recovery of ancestral Cas13an ribonucleases and catalytic alignment across Class 2 CRISPR–Cas, IscB, and TnpB nucleases. **a**, Placement of Cas13an13 (AF-A0A7C5SD50, 449 aa; orange) onto EsCas13d (PDB 6E9E, 863 aa; blue HEPN domains, faded Helical-1/2 lobe) using the same camera and scale after rigid superposition on each method’s aligned pairs (top, left to right): `0p` + sequence (323 pairs, exact Δ*R* = 0, Δ*H* = 0 HEPN2 register, 6.64 Å mean R/H *C*_*α*_ displacement), live `DaliLite.v5` (274 pairs, *Z* = 6.6, RMSD 4.37 Å, exact register, 2.45 Å), and exhaustive Foldseek (336 pairs, *−*138-residue H offset, 35.42 Å). Bottom: close-up of the HEPN2 catalytic cleft under the whole-chain `0p` superposition (left) and each method’s aligned target spans to scale, drawn as merged continuous blocks (right). **b**, HEPN2 alignment across eight structures from five Cas13 subtypes in 11,202 SCOPe40 decoys, including exact placement of two of three deposited double-alanine mutants by backbone-only `0p` (all three with at least one HEPN2 catalytic residue aligned within *±*4 residues; the backbone-only `5XWP` offsets are +4 and +5). **c**, Top: per-query *Z*-scores across 40 canonical-to-ancestral pairs (empirical decoy *Z* across 11,202 common SCOPe40 decoys for local-only `0p` at *w*_AA_ = 1.4 and 0.0 and for Foldseek; native DALI *Z ≥* 2.0 across 11,130 importable decoys for `DaliLite.v5`, where 72 domains fail DALI import, 92.5% of decoys fall below *Z* = 2.0, and all 40 target pairs exceed *Z* = 2.0 with 36/40 inside DALI’s Top 1% *≤* 111 decoys). Bottom: decoy-rank recovery bars for +sequence 3D-rescored `0p` (19/40 above every decoy; 22/40 with fewer than five higher-scoring decoys), local-only +sequence `0p` (14/40; 21/40), local-only structure-only `0p`, exhaustive and default Foldseek, and live `DaliLite.v5` (22.0 min wall time / 4.11 core-hours per query). **d**, Left: exact alignment of 30 known RuvC/HNH catalytic residue pairs across nine alignments (five chains from four proteins, including chains A and D of the same dCas9 4oo8 crystal structure) plus a fixed-backbone dead-nuclease alanine control (catalytic residue identities changed to alanine with backbone coordinates held fixed; Supplementary Table S9c). Right: paired Class 2 RuvC vs. HEPN discrimination on the same 40 pairs (10 RuvC positives, 30 decoys) for seven methods (default Foldseek *E ≤* 10^*−*3^, exhaustive Foldseek 3Di+AA and 3Di, single-pass `0p` at *w*_AA_ = 0.0 and 1.4, two-pass `0p`, and `DaliLite.v5`), reporting pooled AUROC against all 30 decoys, AUROC against the 5 Cas13a HEPN negatives, and five-query mean per-query AUROC (Supplementary Table S9d).

First, we embedded five ancestral Cas13an orthologs, eight canonical Cas13 structures spanning five subtypes (Cas13a/b/bt/c/d), and two single-HEPN defense nucleases inside 11,202 unrelated SCOPe40 decoys (merged 11,217-entry database). Querying with *Thermopetrobacter* Cas13an13 (449 aa), 3D-rescored 0p places 7 of 8 canonical Cas13 structures above every SCOPe40 decoy, assigning SCOPe-calibrated Venn–Abers probabilities of *P* (Fold) = 0.76–0.94 without recalibration (Conformal recall control; median decoy rank 1.0; the eighth, PbuCas13b, lands behind 153 decoys, or 14 in +sequence local-only mode; Supplementary Table S9b). Those higher-scoring SCOPe40 decoys are overwhelmingly all-*α* helical bundles (86%, 132 of 153 in Cas13an13–PbuCas13b, led by Ferritin-like a.25 and Globin-like a.1 domains), matching HEPN’s all-*α* four-helix-bundle fold and Cas13’s helical lobes rather than unrelated RNase H-like folds (*<* 0.3% across all 80 directed pairs spanning both query directions between the eight canonical Cas13 and five Cas13an structures; Supplementary Note 8). Across all eight canonical structures (including three deposited catalytically dead double-alanine HEPN2 mutants: `6E9F, 5XWP`, and `5XWY`), 0p aligns at least one HEPN2 catalytic residue within ±4 residues on every target (7 of 8 at exact Δ*R* = 0, Δ*H* = 0 register at *w*_AA_ = 1.4, and 6 of 8 from backbone geometry alone at *w*_AA_ = 0, versus 3 of 8 for exhaustive Foldseek; Fig. 3a,b), matching `DaliLite.v5`’s 8/8 (±4; 5/8 exact) register. Whole-chain superposed catalytic displacements are larger for 0p than for DALI (6.64–25.05 Å versus 1.36–5.79 Å; Supplementary Table S9b), because rigid-body fitting across all ~319 aligned residues (including shifted peripheral helical lobes) pulls the catalytic cleft off-center in 3D space even when the residue-to-residue alignment register (Δ = 0) is exact; this register, not 3D displacement, governs active-site annotation and mutagenesis.

Querying in the canonical-to-ancestral direction across all 40 pairs (eight canonical Cas13 queries against five Cas13an orthologs in this 11,217-entry database), default Foldseek (`-e 10 --max-seqs` 1000) misses 26 of 40 pairs and returns 0 of 40 at *E* ≤ 1.0 (only 3/40 with fewer than five higher-scoring decoys). Exhaustive Foldseek likewise returns 0 of 40 at *E* ≤ 1.0, ranking true homologs behind a median of 737 unrelated decoys (2/40 with fewer than five higher-scoring decoys; Supplementary Table S9a). Running live `DaliLite.v5` [3, 4] against the 11,130 SCOPe40 decoys it can import (72 of 11,202 fail: 66 fall below its 30-residue minimum, 5 fail `dsspcmbi` atom parsing, and 1 fails `PUU; 0p` and Foldseek counts are unchanged on this intersection) ranks 23 of 40 canonical-to-ancestral pairs (57.5%, median 0.5 decoys) with fewer than five higher-scoring decoys, in 22.0 min wall time on 12 CPUs (4.11 CPU-core-hours/query). In the reverse (ancestral-to-canonical) direction, DALI ranks 29 of 40 (72.5%, median 0.0) in 8.1 min (1.49 core-hours/query), including all 8 canonical targets of Cas13an13 at 0 decoys (*Z* = 6.5–12.0; 6.2 min, 1.15 core-hours). No target pair is censored: all 40/40 pairs in both directions exceed DALI’s *Z* = 2.0 reporting cutoff (min *Z* = 2.3), and any pair below it receives *Z* = 0 and ranks behind all *Z* ≥ 2.0 hits (Supplementary Tables S9a,b). At an empirical transfer threshold of cosine ≥ 0.640 (the rounded mean of the SCOPe40 Fold Stage-1 calibration cutoffs at *α* = 0.10, applied without retuning; the formal recall guarantee covers only the fold-disjoint calibration procedure; Conformal recall control), the `0p` Stage-1 prefilter retains all 40 of 40 canonical-to-ancestral Cas13an pairs (cosine 0.675–0.843, including all 8 Cas13an13 pairs at 0.757–0.843). In Stage 2, +sequence 3D-rescored `0p` ranks 22 of 40 canonical-to-ancestral pairs (55%, median 3.0 decoys) with fewer than five higher-scoring decoys in milliseconds, comparable to DALI’s 23 of 40, including 19 of 40 above every decoy; local-only +sequence `0p` ranks 21 of 40 (median 3.0; Fig. 3c and Supplementary Table S9a). In the reverse (ancestral-to-canonical) direction, local-only scoring helps (20 versus 11 of 40 pairs for 3D rescoring) because rigid superposition penalizes the large size gap between compact Cas13an queries and full-length canonical Cas13.

Second, on the CRISPR–Transposon RuvC/HNH Catalytic Benchmark (nine divergent pairs spanning five chains of four proteins, including chains A and D of catalytically dead dCas9 `4oo8` carrying D10A/H840A alongside LbCas12a, OgeuIscB, and ISDra2 TnpB; 30 known catalytic residue pairs; Fig. 3d and Supplementary Table S9c), Foldseek at *E* ≤ 10^*−*3^ misses all nine pairs, whereas the same unretuned empirical transfer threshold (cosine ≥ 0.640) retains all 9 of 9 (cosine 0.745–0.912). Single-pass 3D-rescored `0p` aligns 15 of 30 (50.0%) catalytic positions exactly (12/30 structure-only), versus 9 of 30 (30.0%) for single-pass exhaustive Foldseek 3Di+AA and 6 of 30 (20.0%) for TM-align; two-pass `0p`, which runs a second alignment pass after masking the first aligned segment (Generalization to multi-domain proteins and multimers), is unchanged at 15/30. Live `DaliLite.v5` leads at 26/30 exact sites (missing SpCas9–LbCas12a and, on `dCas9` `A`–OgeuIscB, the HNH position corresponding to His840, deposited as Ala840 in dCas9, where `0p` aligns all 5/5 including Ala10–Asp61 and Ala840–His247), because multi-hundred-residue domain insertions split the RuvC-I/II/III motifs across distances that stretch local affine gap penalties. Like Foldseek’s 3Di, `0p’s` geometric term encodes local 3D backbone coordinates rather than side-chain chemical identity, so mutating catalytic Asp, Glu, His, or Arg residues to alanine in a catalytically dead nuclease leaves the backbone descriptor unchanged; however, `0p’s` continuous four-neighbor geometry aligns the surrounding cleft more accurately than 3Di, pinpointing those positions without sequence identity. In a direct control, mutating all catalytic residues to alanine in silico while holding backbone coordinates fixed leaves +sequence `0p` at 15/30 (5/5 on `dCas9 A–IscB`) when the query is mutated and 16/30 (5/5) when both chains are mutated, while backbone-only `0p` (*w*_AA_ = 0) is strictly invariant at 12/30 (4/5; Fig. 3d and Supplementary Table S9c).

Third, on the Class 2 RuvC vs. HEPN Effector Benchmark (Fig. 3d and Supplementary Table S9d), all methods score the same paired 40-pair panel of 10 RuvC positives against 30 decoys (25 SCOPe40 domains and 5 cross-class Cas13a HEPN negatives). Pooled AUROC reaches 0.967 for structure-only single-pass 3D-rescored `0p`, 0.977 for +sequence single-pass `0p`, and 0.990 for two-pass `0p`, well ahead of default Foldseek (*E* ≤ 10^*−*3^; 0.600), exhaustive Foldseek 3Di+AA (0.792), and exhaustive structure-only 3Di (0.885), and approaching slow live `DaliLite.v5` (0.995). Against the cross-fold Cas13a HEPN negatives alone, `0p` reaches 0.820 / 0.880 / 0.940 versus 0.600 / 0.720 / 0.680 for default, exhaustive 3Di+AA, and exhaustive 3Di Foldseek (1.000 for DALI); the five-query mean per-query AUROC is 0.967 / 0.975 / 0.992 versus 0.600 / 0.854 / 0.896 (0.996 for DALI; expanded 56,010-decoy control in Supplementary Table S9d).

### 2.5 Database footprint, prefilter speedup, and end-to-end latency

Unlike multi-hour DALI searches, richer residue geometry is practical at proteome scale only if databases stay compact and queries finish in milliseconds (Fig. 4, Extended Data Table 1, and Supplementary Tables S8a,b,e). Unindexed Foldseek uses 8.55 bytes per residue (B/res) and preindexed Foldseek takes 55–70 B/res. On SCOPe40, a calculated compact `0p` layout with 8-bit descriptors requires an estimated 65.3 B/res (within 0.07 pp of full precision), 4-bit packing cuts calculated storage to 37.8 B/res (Family / Superfamily / Fold ROC5 0.872 / 0.614 / 0.219), holding Stage-2 retrieval within 0.38 pp of full-precision `0p`, and fixed-width 2-bit quantization (24.1 B/res) beats default Foldseek on SCOPe40 Fold ROC5 by +1.6 pp (0.177 versus 0.161; a five-level prefix-coded variant in the same byte budget reaches 0.193, +3.2 pp; 250-query panel, Fig. 4a and Supplementary Table S8e). Our timed memory-mapped command-line store keeps uncompressed 8-bit descriptors and 32-bit *C*_*α*_ coordinates at 78.3–79.0 B/res; because `0p` uses only *C*_*α*_ coordinates, no *N* or *C* atoms are needed at database build time. Both 8-bit CLI descriptors and the optional 1-pass `--tm-fast1` TM-score reproduce full-precision two-stage ROC5 within 0.0004 on SCOPe40 and CATH S40 across both *w*_AA_ settings (Supplementary Table S8b).

**Figure 4:**
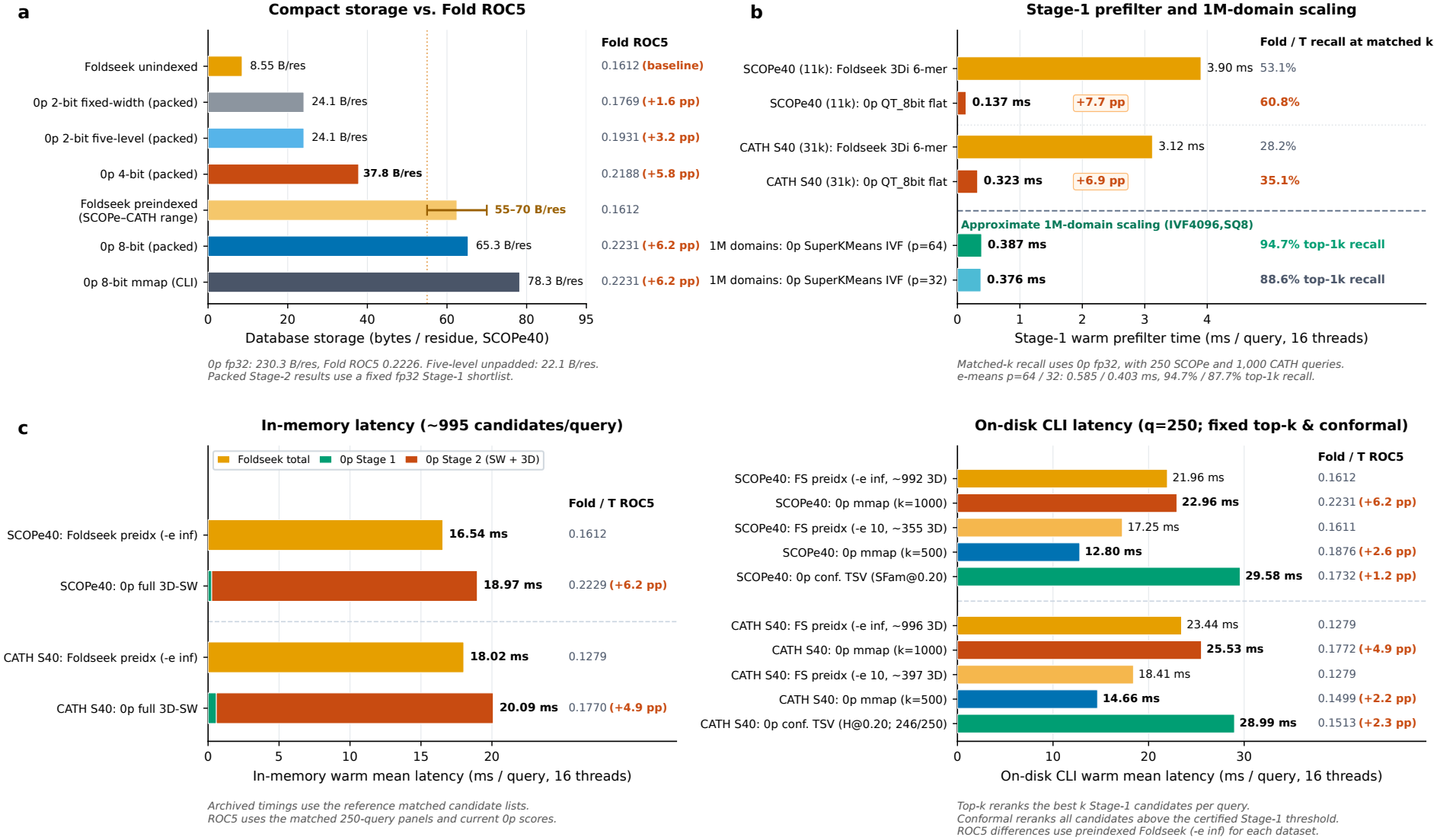
Database storage, Stage-1 prefilter scaling, and end-to-end latency. **a**, SCOPe40 database footprint (B/res) paired with 250-query pure polymer-null Fold ROC5 across unindexed and preindexed Foldseek, compact `0p` fixed-width 2-bit (0.177), five-level prefix-coded, 4-bit, and 8-bit layouts, and the timed 8-bit `mmap` CLI store (Supplementary Table S8e). **b**, Warm mean Stage-1 prefilter latency on 16 CPU threads paired with matched-*k*_*q*_ remote shortlist recall on SCOPe40 (11,202 domains; 250-query panel, 53.1% versus 60.8%) and CATH S40 (30,744 domains; 1,000-query panel) for Foldseek 3Di 6-mers versus flat 8-bit FAISS `0p`; 8-bit latency is paired with `float32` matched-*k*_*q*_ recall (measured QT_8bit recall 60.9% on SCOPe40 and 35.1% on CATH S40; zero-fit `float32` latency in Supplementary Table S8a), alongside approximate 10^6^-domain `IVF4096,SQ8` scaling with `SuperKMeans` or `e-means` centroids (0.387 ms/query at 94.7% exact top-1,000 recall, `nprobe` = 64; Supplementary Table S8a). **c**, Warm mean end-to-end latency on 16 CPU threads in memory at ~995 3D calls/query (left) and in disk-backed CLI searches on matched 250-query panels (right; ROC5 labels use the 250-query timing panels, while 1,000-query CATH values are in Extended Data Table 1), comparing fixed-budget `0p` `top-1000` and fast `top-500` shortlists and variable-size conformal cutoffs against preindexed Foldseek `-e inf` and default `-e 10` (Extended Data Table 1 and Supplementary Table S8b).

Stage-1 candidate selection runs quickly on 16 CPU threads (Fig. 4b and Supplementary Table S8a). Scanning the full database in gallery-calibrated 8-bit FAISS (`QT_8bit`, 4× smaller than `float32`) [19] takes 0.137 ms/query on SCOPe40 and 0.323 ms/query on CATH S40, 28.5× and 9.7× faster than Foldseek’s in-memory prefilter (3.90 and 3.12 ms/query), while exact zero-fit `float32` BLAS scans avoid 8-bit decoding to run 66× and 14× faster (0.059 and 0.222 ms/query) with higher remote recall. On a simulated one-million-domain gallery of 512D `0p` vectors, an approximate `IVF4096,SQ8` index with `SuperKMeans`-trained centroids runs in 0.387 ms/query while recovering 94.7% of the exact top 1,000 neighbors at `nprobe` = 64 (0.376 ms/query and 88.6% at nprobe = 32), and `SuperKMeans` and `e-means` [20] train the 4,096 spherical centroids 2.3× and 4.2× faster than standard Lloyd *k*-means (Supplementary Table S8a).

Most end-to-end time goes into 3D superposition (excluding raw-PDB featurization; Fig. 4c, Extended Data Table 1, and Supplementary Table S8b). Below, `top-k` denotes a fixed candidate budget per query (Stage 2 aligns the *k* highest-cosine targets), whereas conformal cutoffs keep a variable number of candidates per query above a calibrated cosine threshold (Conformal recall control). At matched ~995 3D superpositions/query, disk-backed `0p` (top-1000) stays within 5– 9% of preindexed Foldseek `-e inf` (22.96 versus 21.96 ms/query on SCOPe40; 25.53 versus 23.44 ms/query on CATH S40; in-memory totals 18.97 and 20.09 versus 16.54 and 18.02 ms/query), and is 33–39% slower than preindexed default Foldseek (`-e 10`, 17.25 and 18.41 ms/query, which skips 3D superposition on roughly two-thirds of candidates). Shortening `0p`’s shortlist to `top-500` runs 1.26 ×–1.35× faster than default Foldseek (12.80 and 14.66 ms/query; 10.23 and 11.67 ms/query with `--tm-fast1`) while retaining +2.6 pp Fold and +1.6 pp Topology gains, matching CATH Homology (0.650 versus 0.651), and trading 1.5–1.8 pp on SCOPe40 Family and Superfamily. Skipping 3D superposition runs in 5.91 and 6.41 ms/query in memory (2.0 ×faster than default Foldseek); this +sequence local-only mode (*w*_AA_ = 1.4) gains +0.6 pp SCOPe40 Fold (0.167) and +1.8 pp CATH Topology (0.138) over default Foldseek while trading 2.6 pp SCOPe40 Family and 3.4 pp Superfamily (Extended Data Table 1 and Supplementary Table S8b). Certified conformal Stage-1 cutoffs (*α* = 0.20; SCOPe40 Superfamily and CATH Homology) keep on average 1,026 and 932 candidates per query and run in 29.6 and 29.0 ms/query through the `mmap` CLI (Fig. 4c).

### 2.6 Conformal recall control and calibrated probabilities

When a search returns a borderline hit or misses a divergent family, a biologist needs to know both whether true relatives were dropped during prefiltering and how likely each surviving hit is to be genuine. Where labeled reference folds are available, two optional calibration steps provide these guarantees on top of `0p` (Fig. 5 and Supplementary Note 3) [26]. First, **conformal risk control** [26, 27] uses calibration fold clusters to set a Stage-1 cosine cutoff (evaluated on held-out fold clusters; Fig. 5a) that bounds the expected fraction of missed relatives in a new, exchangeable fold cluster below a chosen risk level *α* (a guarantee in expectation over exchangeable clusters rather than per individual query; 10 fold-disjoint splits for Foldseek, 20 for `0p`). Foldseek’s 1,000-hit prefilter cap leaves 30.7% of inclusive same-Fold SCOPe40 relatives per cluster unscored (versus 50.0% of exclusive same-Fold positives missed at matched budgets; Two-stage homology retrieval), so 0 of 10 Fold or Topology splits certify at *α* ≤ 0.20 and 0 of 10 Superfamily or Homology splits at *α* ≤ 0.10. At *α* = 0.20 on closer levels, Foldseek certifies 7/10 SCOPe40 Superfamily splits and 10/10 CATH Homology splits, pruning more aggressively than `0p` on CATH Homology (98.8% versus 96.7%; Supplementary Table S4c). Because `0p` scores every target continuously, its unclipped `float32` Stage-1 cutoff (primary *C*_1_, *K*_max_ = ∞, invariant to the Stage-2 score offset) certifies 20 of 20 splits across all tested levels, eliminating 68.2–96.7% of the database in under a millisecond per query (3.32× and 7.98× fewer candidates for SCOPe40 Fold at *α* = 0.10 and 0.20, 11.08× for Superfamily at *α* = 0.20; 3.14×, 7.49×, and 30.71× for the matching CATH levels). Observed fold-cluster miss rates (`cFNR`) stay below *α* on SCOPe40 (0.096–0.097 at *α* = 0.10; 0.193–0.194 at *α* = 0.20) and sit marginally above target on CATH (0.101–0.104 at *α* = 0.10; 0.205–0.211 at *α* = 0.20; Supplementary Table S4c). Capping the Stage-1 shortlist at 4,096 candidates before a second Stage-2 cutoff (*C*_1_ → *C*_2_) is an optional pragmatic safeguard for 100M+-entry galleries such as AFDB, but because a fixed cap can prevent certification on populous folds (0 of 20 CATH Topology splits at *α* = 0.10), we keep unclipped *C*_1_ as the primary procedure (Supplementary Note 3).

**Figure 5:**
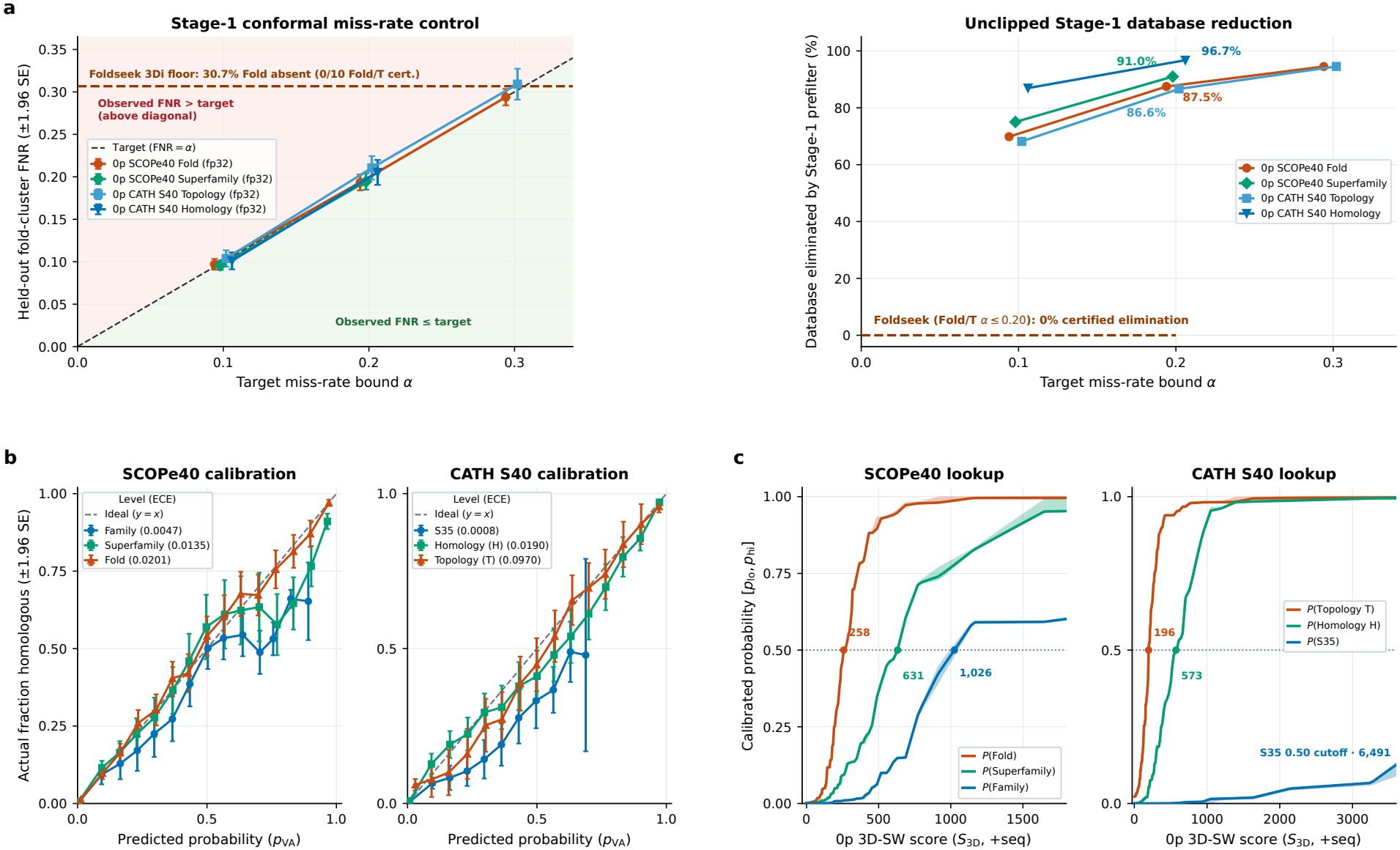
Distribution-free conformal recall control and Stage-2 Venn–Abers probability calibration. **a**, Left: held-out fold-cluster miss rate (`cFNR`, mean ±1.96 SE across 20 fold-disjoint splits for `float32` `0p`) versus target miss-rate bound *α* (dashed diagonal) on SCOPe40 and CATH S40, with Foldseek’s 30.7% same-Fold shortlist-absence floor (dashed line; 0/10 Fold or Topology splits certified). Right: database eliminated by the Stage-1 prefilter (%) versus *α* (68.2–96.7% at *α* ∈ {0.10, 0.20}, 3.14× –30.71× fewer candidates, in under a millisecond while certifying 20/20 splits), against 0% certified elimination for Foldseek on Fold and Topology at *α* ≤ 0.20 (query-averaged `qFNR` in Supplementary Table S4c). **b**, Held-out Stage-2 Simplified Venn–Abers reliability curves (error bars ±1.96 SE across 20 random 50/50 fold-disjoint splits; bins with *n* ≥ 100 pairs shown) for SCOPe40 (left) and CATH S40 (right). **c**, Precomputed 276-knot monotone lookup curves converting +sequence 3D-rescored `0p` alignment scores (*S*_3D_) into homology probability bands [*p*_lo_, *p*_hi_] (Supplementary Table S4b).

Second, **Simplified Venn–Abers** calibration [26, 28] converts raw Stage-2 `0p` alignment scores into calibrated homology probabilities (*p*_VA_) with tight multiprobability intervals in *<* 0.005 ms/query (Fig. 5b,c and Supplementary Tables S4a,b). We measure probability accuracy using expected calibration error (ECE, the average gap between predicted probabilities and observed true-positive rates; lower is better). Across 20 fold-disjoint 50/50 splits, overall 15-bin ECE is low (+sequence: 0.0047 / 0.0135 / 0.0201 on SCOPe40 Family / Superfamily / Fold; 0.0008 / 0.0190 / 0.0970 on CATH S35 / Homology / Topology), though heavy density near zero masks localized overconfidence in high-probability bins (on SCOPe40 Superfamily, the highest-probability bins predict 0.771–0.903 but observe 0.577–0.766; Supplementary Table S4a). The higher CATH Topology ECE (0.0970) reflects a base-rate shift across fold-disjoint splits dominated by a few superfolds (such as the Rossmann-like 3.40.50 topology) rather than miscalibration of the score-to-probability map: on random pair-level 50/50 splits the same ECE falls to 0.0040. Calibrated Foldseek bit scores achieve slightly lower ECE on SCOPe40 Family, Superfamily, and Fold (0.0040, 0.0122, and 0.0180) and CATH Homology (0.0137), tie on CATH S35 (0.0008), and are slightly worse on remote CATH Topology (0.1004 versus 0.0970; Brier 0.0922 versus 0.0896; Supplementary Table S4a).

### 2.7 Generalization to multi-domain proteins and multimers

Beyond single-domain monomers, many proteins function as multi-domain chains whose domains rearrange, swap order, or sit beside unrelated partners, or assemble into multi-subunit complexes, testing whether a local monomer descriptor transfers without retraining. On 260 intact 2–4 domain CATH crystal chains (Fig. 6a and Supplementary Note 6), querying 100 single domains against intact multi-domain chains tests single-domain-to-full-length mismatch directly (where `0p`’s contact span |*s*| */L* depends on chain length *L*, unlike length-invariant 3Di). Under this length mismatch, single-pass +sequence 3D-rescored `0p` numerically leads exhaustive Foldseek 3Di+AA across all four CATH levels (Class / Architecture / Topology / Homology ROC5 0.210 / 0.234 / 0.629 / 0.780 versus 0.201 / 0.211 / 0.594 / 0.751; paired 95% CIs exclude zero only for Architecture, +2.3 pp) and on true-domain TM-score (0.356 versus 0.350), and outperforms default Foldseek on Architecture, Topology (+7.9 pp, 0.550 to 0.629), and Homology (+7.9 pp, 0.701 to 0.780; Supplementary Tables S7a,c). Foldseek 3Di+AA, however, localizes domain boundaries more tightly: `0p` extends past a homologous domain’s true boundary into adjacent unrelated domains (**alignment overhang**) in 10.1% of pairs, versus 5.3% for exhaustive Foldseek 3Di+AA (4.9% default), and removing polymer-null centering raises this to 18.2% as shared helix or sheet composition drives false extension (Supplementary Note 6 and Supplementary Table S1b(iv)). On 276 full-architecture homolog chain pairs, `0p` matches Foldseek’s domainwise TM-score (0.627 versus 0.606–0.616) while recovering slightly fewer residues inside matching domain blocks (boundary *F*_1_ 0.906 versus 0.933– 0.944; Supplementary Table S7a). On 200 synthetic two-domain chimeras with random hinge rotations (Fig. 6b), single-pass `0p` improves colinear A-B residue *F*_1_ over single-pass exhaustive Foldseek 3Di+AA (0.740 versus 0.694; +4.64 pp, 95% CI [+3.52, +5.78] pp), though it more often extends alignments across the domain boundary into an unrelated second domain on single-domain-shared decoys (28.1% versus 18.9%; Supplementary Table S7b). Because standard single-pass Smith– Waterman enforces strictly increasing residue order, neither single-pass `0p` nor single-pass Foldseek can align both domains when two proteins swap their domain order (such as `A-B` aligned to `B-A`; swapped *F*_1_ 0.586 versus 0.563). Masking the first aligned segment and running a second alignment pass (**two-pass domain alignment**; Methods), a general zero-parameter extension of local Gotoh Smith–Waterman that applies equally to Foldseek’s 3Di+AA alignments, recovers both domains (*F*_1_ ≥ 0.25 in each; mean *F*_1_ = 0.738) on 91.5% (183/200) of domain-swapped `B-A` chimeras (Fig. 6b).

**Figure 6:**
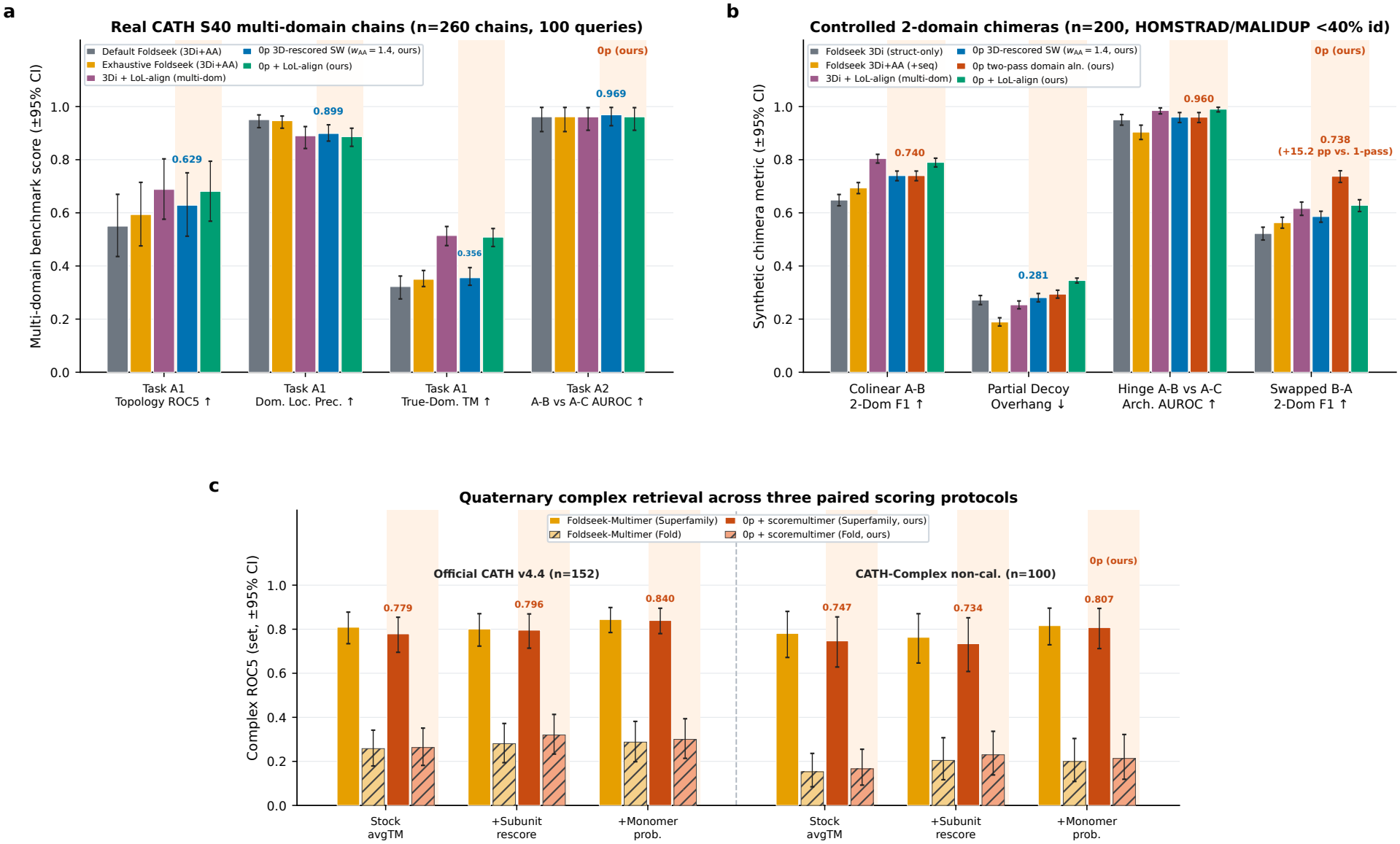
Generalization to multi-domain proteins and quaternary complexes. **a**, Intact 2–4 domain CATH crystal chains (*n* = 260, 100 queries) scored on four metrics (Task A1 Topology ROC5, domain-localization precision, and true-domain TM-score; Task A2 `A-B` versus `A-C` architecture AUROC; ±95% CIs) for default and exhaustive Foldseek 3Di+AA, 3Di + LoL-align, 3D-rescored `0p` (*w*_AA_ = 1.4), and `0p` + LoL-align (Supplementary Tables S7a,c). **b**, Controlled 2-domain chimeras (*n* = 200 `GGSGGS`-linked chimeras under random hinge rotations) scored across colinear A-B residue *F*_1_, partial-decoy alignment overhang, hinge architecture discrimination, and swapped B-A residue *F*_1_ for Foldseek 3Di and 3Di+AA, 3Di + LoL-align, single- and two-pass `0p` (*w*_AA_ = 1.4), and `0p` + LoL-align, showing **two-pass domain alignment** recovery (running a second alignment pass after masking the first aligned segment; single-pass `0p` is compared with single-pass Foldseek; Supplementary Table S7b). **c**, Quaternary complex retrieval across three paired scoring protocols: Foldseek-free Official CATH v4.4.0 (*n* = 152, left) and our 200-complex CATH quaternary benchmark (*n* = 100 non-calibration queries, right), showing complex ROC5 (Superfamily solid, Fold hatched; ±95% query-bootstrap CIs; light orange bands mark `0p` across **a–c**; matched 81.3% survival; 3DComplex alignment comparisons in Extended Data Fig. 3; paired cluster CIs in Supplementary Tables S6a and S6a-cath).

`0p` also transfers to multi-subunit quaternary assemblies with zero multimer-specific training (Fig. 6c and Supplementary Note 5). On complexes labeled directly from Foldseek-free Official CATH v4.4.0 domain assignments (*n* = 152 complexes, 413 chains; Fig. 6c, left), `0p` is statistically comparable to Foldseek-Multimer [29]: it trails slightly under unweighted complex `avgTM` (0.776–0.779 versus 0.809 Superfamily ROC5) and is comparable to Foldseek-Multimer once matched-subunit rescoring or monomer-calibrated probabilities are included (0.796–0.840 versus 0.801–0.844; Supplementary Table S6a-cath). On Kim et al.’s [29] public 3DComplex alignment benchmark (*n* = 931 pairs, mostly rigid, near-identical oligomers), passing *C*_*α*_-only monomer `0p` chain alignments into Foldseek-Multimer’s assembler tracks `US-align` [30] closely (MAE = 0.044, 12% lower than with Foldseek’s virtual center; Pearson *r* = 0.914, Spearman *ρ* = 0.938) with zero *C*_*α*_-only fallbacks across all 931 pairs, though it trails Foldseek-Multimer (*r* = 0.959, MAE = 0.028; Extended Data Fig. 3 and Supplementary Table S6c) because `0p`’s strict 55*c* − 20 mismatch floor trims shifted loop residues that `US-align` and Foldseek-Multimer still align. Across our full 200-complex CATH quaternary homology benchmark (512 chains, 100 non-calibration queries inspected during development, at matched 81.3% complex-pair prefilter survival; Fig. 6c, right), `0p` is likewise statistically comparable to Foldseek-Multimer across all three paired scoring protocols: under stock complex `avgTM`, it reaches 1.000 Family, 0.747 Superfamily (Foldseek-Multimer: 0.781), and 0.166 Fold ROC5 (Foldseek-Multimer: 0.153; paired CIs span zero), with comparable ROC5 across matched-subunit rescoring and monomer-calibrated probabilities, though `0p` + Venn–Abers trails Foldseek + `CalcProbTP` on stricter ROC1 (by 2.5–2.8 pp Fold and 6.1–7.1 pp Superfamily; Supplementary Table S6a). Confidence intervals across both quaternary retrieval panels are wide because the immunoglobulin superfamily `2.60.40.10` accounts for 64.3% of Superfamily positive pairs (Supplementary Note 5).

## 3 Discussion

`0p` shows that fast, accurate structure search requires neither learned discrete alphabets nor trained weights: continuous, training-free backbone geometry retains structural detail that 20-letter alphabets discard while keeping the speed of sequence-style alignment. Pairing closed-form local 3D geometry directly with standard continuous Smith–Waterman alignment improves remote monomer retrieval, curated residue alignments, and CRISPR–Cas active-site recovery while generalizing unchanged to multi-domain proteins and quaternary complexes.

Separate mechanisms drive `0p`’s gains in alignment and prefiltering. First, swapping prefilters and aligners confirms that most of the SCOPe40 Fold gain comes from Stage-2 alignment. Four design choices improve alignment quality directly: a constant-free *C*_*α*_ midpoint reflection selects packing neighbors from *C*_*α*_ coordinates alone, smooth four-neighbor averaging suppresses coordinate-noise flips, unfolded-polymer centering prevents false helix-to-helix extensions, and the continuous 55D descriptor preserves contact distance, sequence span, and handedness that 20 discrete letters collapse. Excluding adjacent peptide-bonded residues (*i* ± 1) also prevents immediate chain neighbors from diluting *K* = 4 packing slots (Supplementary Table S1b(viii)). Second, discrete structural alphabets were introduced largely to reuse sequence *k*-mer indices; pooling chains into continuous 512D vectors speeds up Stage-1 candidate search and removes the word-matching dropout floor when remote homologs share no identical 3Di words. Third, unclipped continuous Stage-1 scores enable optional distribution-free conformal recall control [26, 27] at remote levels where Foldseek’s capped prefilter cannot certify, alongside calibrated Stage-2 Venn–Abers probabilities [26, 28] with ECE close to, though mostly slightly above, calibrated Foldseek bit scores.

Our approach has four main limitations. First, because local Smith–Waterman scores residue pairs independently along a 1D path, global distance-matrix aligners such as `DaliLite.v5` [3, 4] stay ahead on heavily split active sites (26/30 versus 15/30) and on paired RuvC vs. HEPN discrimination (0.995 versus 0.977 single-pass and 0.990 two-pass `0p`). The midpoint reflection widens this gap: its lower background cosine shortens local extensions across deeply diverged chains, so local-only `0p` ranks 21 of 40 Cas13an pairs with fewer than five false positives, versus 36 of 40 with Foldseek’s virtual center (Supplementary Table S1b(v)). Two-pass domain alignment partly offsets split domains, though Foldseek could adopt the same strategy. Top `0p` hits can be refined with external global aligners such as LoL-align [17] or `DaliLite.v5`; coupling `0p` residue dot products directly with whole-chain 3D distance consistency is a clear next step. Second, on quaternary complexes, `0p`-Multimer is comparable to rather than better than Foldseek-Multimer on remote retrieval ROC5 with zero multimer-fitted parameters, and trails on rigid, near-identical oligomers in 3DComplex (*r* = 0.914 versus 0.959 against `US-align`), where `0p`’s strict mismatch floor trims shifted loop residues that `US-align` and Foldseek-Multimer still align. Third, the best operating mode depends on the task: 3D rescoring maximizes monomer retrieval on SCOPe40 and CATH, whereas local-only `0p` is needed when large domain-size differences penalize rigid-body fits, as on Cas13–Cas13an; Foldseek 3Di+AA also localizes multi-domain boundaries more tightly (alignment overhang 5.3% versus 10.1%). Fourth, although `0p` fits no continuous parameters to data, its architecture reflects four fixed design settings verified on development panels (*K* = 4 neighbors, the 55D basis, the 512D pooling layout, and the 55 cos −20 alignment score rounded from a zero-PDB polymer-null Karlin–Altschul scale, with *σ*_vc_ = 4.0 Å set a priori; Methods), while optional data-dependent modules (BLOSUM62, gallery-calibrated 8-bit quantization ranges, `e-means` clustering, and labeled conformal or Venn–Abers calibration) layer on top without altering the core representation. For extreme-length multi-domain targets where strict length invariance is preferred, omitting |*s*|*/L* and fixing the loop-closure scale makes Stage-2 per-residue descriptors strictly chain-length-invariant, while Stage-1 whole-chain pooling continues to summarize full chains unless windowed; length-normalized or length-conditioned Venn–Abers calibration could similarly sharpen probabilities for variable-length multi-domain chains.

Because every coordinate of `0p` has a direct physical meaning, the representation may also prove useful beyond database search. Replacing discrete 3Di tokens in structure-aware protein language models such as SaProt [15] and ProstT5 [16] with smooth `0p` geometry could eliminate single-neighbor flip noise and restore discarded distance and handedness cues, while learning task-specific weights over `0p`’s continuous features could further improve remote homology detection, function annotation, and protein design.

## 4 Methods

### 4.1 Local backbone frame, virtual center, and *K* = 4 neighborhood

Throughout Methods, ∥*v*∥ _2_ denotes the Euclidean norm, 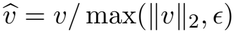 denotes guarded unit-vector normalization (*ϵ* = 10^*−*10^ for 3D geometry vectors *u*_1_–*u*_5_, *e*_*n*_, and *ϵ* = 10^*−*8^ for 55D/512D descriptor normalization), *a* · *b* denotes the 3D inner (dot) product, *a* × *b* denotes the 3D cross product, ∝ denotes proportionality up to unit normalization, and S^*d−*1^ = {*x* ∈ ℝ^*d*^ : ∥*x*∥_2_ = 1} denotes the unit sphere in ℝ^*d*^. Given ordered *C*_*α*_ coordinates *x*_1_, …, *x*_*L*_ ∈ ℝ^3^ within contiguous chain segments, unit incoming and outgoing steps 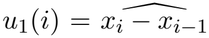 and 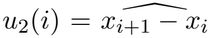 define the local *C*_*α*_ bend-plane normal 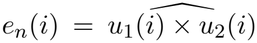. Contiguous chain segments are split at every chain change and wherever the consecutive *C*_*α*_–*C*_*α*_ distance falls outside the open interval (2.5, 4.5) Å (that is, ≤ 2.5 Å or ≥ 4.5 Å); a residue is interior when both chain neighbors *i* ± 1 lie in its segment, and chain-terminal or segment-boundary residues map to zero vectors. Only *C*_*α*_ coordinates are used. Side-chain virtual centers are the midpoint reflection 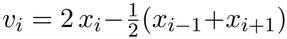, which reflects the midpoint of *x*_*i−*1_ and *x*_*i*+1_ through *x*_*i*_, with *v*_*i*_ = *x*_*i*_ whenever *i* − 1 or *i*+1 is absent or lies in a different contiguous segment. The offset 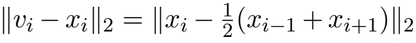 grows with local backbone curvature (about 2.7 Å in *α*-helices, under 2 Å on extended *β*-strands) and shrinks continuously to zero on straight segments, with no normalization and therefore no singularity. The construction contains no fitted or inherited constants and commutes with every rotation, reflection, and translation of the input (*O*(3)-equivariant), so *C*_*α*_-only traces and full-backbone inputs give bit-identical descriptors without backbone reconstruction. It replaces Foldseek’s virtual center [11] (an idealized *C*_*β*_ built from *N, C*_*α*_, *C*, rotated 270^*°*^ and scaled by *d* = 2 to nominal 3.07 Å from *C*_*α*_, with {*α* = 270^*°*^, *β* = 0^*°*^, *d* = 2} selected on SCOPe training/validation data), which requires backbone *N* and *C* atoms: stock Foldseek rebuilds missing *N* and *C* with Pulchra on *C*_*α*_-only inputs, and only in our no-reconstruction control does its virtual center fall back to *C*_*α*_ (0.114 Fold ROC5; Supplementary Table S1b(v)). Stock Foldseek 3Di also accepts adjacent residues as partners (|*j* − *i*| ≥ 1). For each interior residue *i*, all interior residues *j* excluding same-segment adjacent positions (| *j* − *i*| ≥ 2 whenever *i* and *j* share a contiguous segment, while permitting interior partners across segment breaks; whenever a row has no non-adjacent interior partner, including length-4 chains, it falls back to any other interior residue *j* ≠ *i*) are ranked by virtual-center distance *d*_vc_(*i, j*), retaining the *K* = 4 nearest spatial neighbors {*j*_1_, …, *j*_4_} weighted by 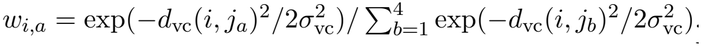. The Gaussian width *σ*_vc_ = 4.0 Å is set a priori as a round physical length scale spanning one local peptide contact shell, bracketed by the ≈3.80 Å virtual-bond distance between consecutive *C*_*α*_ atoms across a *trans* peptide bond and the 4.5–5.0 Å inter-strand backbone spacing in *β*-sheets, while *K* = 4, the pruned 55D basis, and the 512D pooling layout were chosen, and the integer 55*c* − 20 score (derived from the polymer null; see below) was verified, during development on the SCOPe40 250-/1,000-query and CATH S40 panels with the 10,203 held-out SCOPe40 queries excluded from development.

### 4.2 Closed-form polymer-null 55D descriptor and quantization

Virtual-center distance *d*_vc_ is used exclusively to select and weight neighbors. For each neighbor *j*_*a*_ (*a* ∈ {1, …, 4}), all 10 partner primitives *z*_*i,a*_ ∈ ℝ^10^ are computed from *C*_*α*_ backbone vectors (*u*_3_ = *u*_1_(*j*_*a*_), *u*_4_ = *u*_2_(*j*_*a*_), 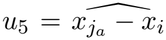, *s* = *j*_*a*_ − *i*): partner chain bend *u*_3_ · *u*_4_, cross-segment *C*_*α*_-step cosines (*u*_1_ · *u*_4_, *u*_2_ · *u*_3_), inter-segment cosine *u*_1_ · *u*_3_, local *C*_*α*_–*C*_*α*_ distance 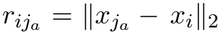, clipped signed separation sign(*s*) min(|*s*|, 4), logarithmic signed separation sign(*s*) ln(1 + |*s*|), fractional contact span |*s*|*/L*, signed packing torque *χ*_1_ = (*u*_1_ × *u*_3_) · *u*_5_, and local-frame hemisphere *χ*_2_ = *e*_*n*_(*i*) · *u*_5_.

Each primitive *r* ∈ {0, …, 9} is standardized against single-partner moments (*µ*_0,*r*_(*L*), *σ*_0,*r*_(*L*)) derived analytically (or by fixed one-dimensional quadrature) for an idealized, unstructured 3D Gaussian random-walk polypeptide of length *L*, providing a database-free reference of random backbone geometry (Supplementary Note 1.1): fixed tetrahedral chain-bend prior *µ*_0,0_ = 1*/*3 with uniform half-interval spread 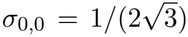 (half the isotropic cosine standard deviation 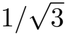) for partner bend; *µ*_0_ = 0, 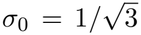 for isotropic directional cosines (*u*_1_ · *u*_4_, *u*_2_ · *u*_3_, *u*_1_ · *u*_3_) and *χ*_2_; *µ*_0,8_ = 0, 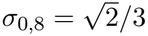 for *χ*_1_; truncated 3-d.o.f. chi (Maxwell–Boltzmann) radial moments over *r* ∈ [3.8, 20.0] Å under *r*^2^ exp(−*r*^2^*/*32) evaluated numerically on a fixed 2,049-point uniform-weight grid (*µ*_0,4_ = 7.150 Å, *σ*_0,4_ = 2.302 Å; Supplementary Note 1.1); and exact finite-*L* moments under the Jacobson–Stockmayer loop-closure prior 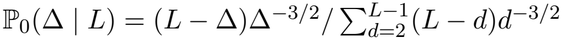 (Δ = |*s*| ∈ {2, …, *L* − 1}) [18] for the three sequence-separation primitives (with *µ*_0,5_ = *µ*_0,6_ = 0 by sign symmetry of *s* = *j* − *i*). Thus 7 of the 10 standardized primitives and 21 of their 45 pairwise cross-products carry no explicit chain-length *L* dependence before final unit normalization. Averaging the 10 standardized linear terms and 45 off-diagonal pairwise products (dropping 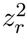) across the *K* = 4 neighbors yields

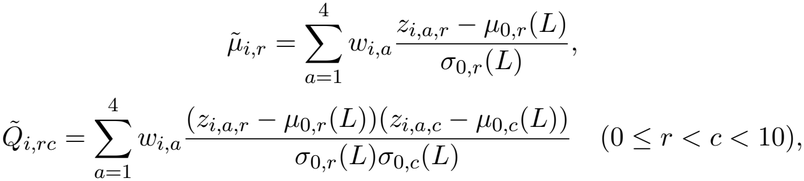

combined with block scaling 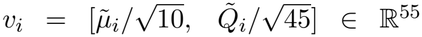 and *L*_2_-normalized to 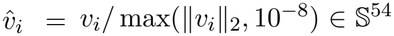. In the compact-store storage comparison (Fig. 4a and Supplementary Table S8e), symmetric 8-bit stores quantize 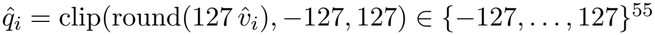 (55 B/res; 65.3 B/res total with 16-bit *C*_*α*_, domain vectors, AA codes, and metadata), while compact 4-bit (27.5 B/res; 37.8 B/res total) and 2-bit (13.75 B/res; 24.1 B/res total) stores pack two or four unit-sphere quantile codes per byte. By contrast, the timed standalone `sw_fast_0p_mmap` on-disk CLI store (78.3–79.0 B/res total) scales each residue vector by its row maximum 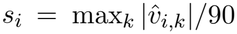 (stored as a 4-byte float32 scale per residue alongside 32-bit *C*_*α*_ coordinates) and stores offset unsigned 8-bit codes clip(round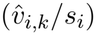, −90, 90) +90 ∈ {0, …, 180}^55^ for overflow-free int16 AVX2 accumulation.

### 4.3 Zero-fit 512D domain pooling and Stage-1 indexing

Given residue descriptors *X*_0_ ∈ ℝ^*L×*55^ (*L* ≥ 5; shorter or non-finite chains map to the zero vector), Stage-1 pooling embeds each chain into a single cache-friendly 512-dimensional unit vector using fixed, untrained random projections (seed 77) with zero data fitting. To keep lagged covariance matrices compact before whole-chain pooling, each residue vector is first reduced to *d* = 48 dimensions via a fixed QR-orthonormal matrix *P*_48_, and the resulting multi-scale chain summaries are projected into 512 dimensions (512 floats = 2 KB, aligning cleanly with SIMD vector lanes and CPU cache lines). In the benchmarked zerop implementation, rows are zero-padded to a fixed 88-column layout (*X* = l2n([*X*_0_, **0**_*L×*33_]) ∈ ℝ^*L×*88^, where l2n(*x*) = *x/* max(∥*x*∥_2_, 10^*−*8^)) so that *P*_48_ ∈ ℝ^88*×*48^ has QR-orthonormal columns while *P*_*q*512_ ∈ ℝ^3916*×*512^, *P*_lag512_ ∈ ℝ^12936*×*512^ (48 + 1,128 + 4 × 48^2^ + 6 × 48 + 2 × 1,128 = 12,936), and *P*_*f*1_ ∈ ℝ^1024*×*512^ have i.i.d. *N* (0, 1*/*512) entries (exact RNG draw order archived in zerop.pool; a control without zero-padding using a native 55 × 48 QR matrix performs slightly better on all-vs-all SCOPe40 Recall@1000, lifting Fold from 59.32% to 60.32% and Superfamily from 76.42% to 77.05%). Let 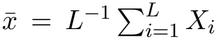 denote the chain mean, (*M*)_triu,*k*=1_ denote the vectorized strict upper triangle of square matrix *M* (excluding the diagonal), 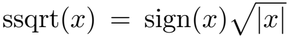 denote the elementwise signed square root, and V_*l*_ denote the set of residue indices *i* ∈ {1, …, *L* − *l*} whose offset *i* + *l* lies in the same contiguous chain segment. The block weights (0.65, 0.55, 0.55 × 0.7, 0.70), lag set *l* ∈ {1, 2, 4, 8}, and three Fourier modes below are fixed heuristic settings rather than trained parameters. First, 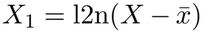 forms the lag-0 off-diagonal signed-square-root covariance vector 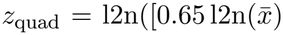, 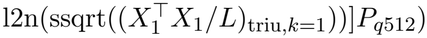. Second, *X*_*r*_ = l2n(*XP*_48_) ∈ ℝ^*L×*48^, 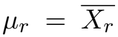, and *X*_*c*_ = *X*_*r*_ − *µ*_*r*_ are pooled over 0.65 l2n(*µ*_*r*_), lag-0 off-diagonal ssqrt covariance 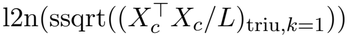, segment-safe autocovariances 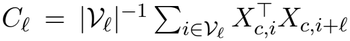 at lags *l* ∈ {1, 2, 4, 8} weighted by 0.55 l2n(ssqrt(vec(*C*_*l*_))) (zero when V_*l*_ = ∅), six global positional Fourier modes *F* ∈ ℝ^6*×L*^ with entries cos(*mπt*_*i*_), sin(*mπt*_*i*_) (*m* ∈ {1, 2, 3}, *t*_*i*_ = (*i*−0.5)*/L* for *i* ∈ {1, …, *L*}) weighted by 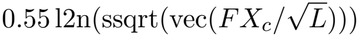, and antisymmetric lag parts 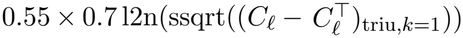 for *l* ∈ {1, 4}, concatenated and projected via *P*_lag512_ to *z*_lp_ ∈ S^511^. Finally, *z*_dom_ = l2n([*z*_lp_, 0.70 *z*_quad_]*P*_*f*1_) ∈ S^511^. Monomer Stage-1 searches rank candidates by plain inner product *z*_*q*_· *z*_*t*_ with no hubness correction (quaternary complex candidate filtering in Fig. 6c standardizes each query chain’s raw cosines (*s*_*qt*_ − *µ*_*q*_)*/σ*_*q*_ across gallery chains), indexed in FAISS (`v1.16.0`) [19] via `IndexFlatIP, IndexScalarQuantizer(QT_8bit)` (whose per-dimension min/max quantizer ranges are calibrated once to the gallery vectors at index build), `IndexSQFastScan(QT_4bit)`, and optional inverted-file (IVF) partitions (`IVF256/1024/4096,SQ8`) whose centroids are trained with `faiss.contrib.e_means` [20], `SuperKMeans`, or spherical `faiss.Clustering`.

### 4.4 Alignment score scale, Gotoh SIMD kernel, and multi-domain / multimer scoring

We adopt Foldseek’s internal `structurealign` gap and amino-acid scaling convention: Foldseek loads `mat3di.out` at `bitFactor = 2.1` and BLOSUM62 at `aaFactor = 1.4` with integer DP gap penalties (10, 1), which `0p` expresses on the 2.1-scaled bit scale as affine penalties (*g*_*o*_, *g*_*e*_) = (21.0, 2.1). For query matrix 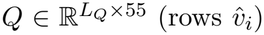 and target matrix 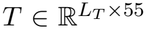 (rows û _*j*_), the *L*_*Q*_ × *L*_*T*_ match score matrix is

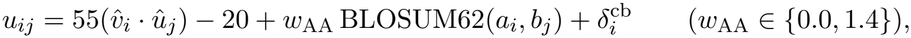

where *a*_*i*_, *b*_*j*_ are query and target amino acids and 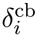 is MMseqs2’s [12] query-side window-40 amino-acid composition bias 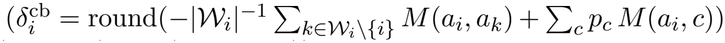 over the centered window *W*_*i*_ = [max(0, *i* − 20), min(*L*_*Q*_, *i* + 20)), where *M* is the *w*_AA_-scaled integer amino-acid substitution matrix and *p*_*c*_ are background amino-acid frequencies; 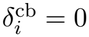 at *w*_AA_ = 0). The structural substitution score *s*(*c*) = 55*c* − 20 = 55(*c* − *c*_0_) has slope equal to the descriptor dimension *D* = 55 and gives a positive structural contribution when 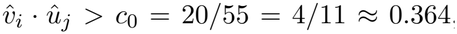, so matching cores extend while unrelated regions terminate cleanly at domain boundaries. Its offset is derived without protein data from the ungapped Karlin–Altschul scale, which maps raw residue-pair similarity scores *s*_*ab*_ into universal log-odds bit units using the unique positive root *λ* satisfying ∑_*a*,*b*_ *p*_*a*_*p*_*b*_ exp(*λs*_*ab*_) = 1. On synthetic 3D random-walk polymer chains featurized with the midpoint-reflection virtual center (zero PDBs; Foldseek’s bit scale *λ*_0_ = ln 2/2.1), this analytical polymer-null scale near *H*_syn_ = 3.0 bits gives 55*c* − 19.36 at fixed slope 55 (*H*_syn_ = 3.11 bits; free slope 53.61*c* − 18.53 at exactly 3.0 bits), versus 55*c* − 20.22 for Foldseek’s virtual center. Rounding −19.36 down to the integer −20 gives the clean rational zero-score threshold *c*_0_ = 20/55 = 4/11 ≈ 0.364 and adds a −0.64-unit margin against random overhang (smaller than the gap-extension penalty *g*_*e*_ = 2.1). The integer offset does not make cell scores integer-valued: the striped int16 SIMD kernel multiplies each continuous cell score 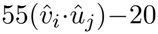 (plus the BLOSUM62 term and composition bias) by a fixed scale factor (16/*g*_*e*_) and rounds it to int16. These constants are therefore fixed by the polymer null rather than fitted to protein databases. Supplementary Note 7.3 and Supplementary Tables S8c,d report the alternative integer offset (55, −22) and the polymer-null operating points at *H*_syn_ = 2.0, 2.5, and 3.0 bits (41.20*c* − 11.73, 47.33*c* − 14.94, and 53.61*c* − 18.53, in 21.0/2.1 units): across these four alternatives, 250-query SCOPe40 Fold and CATH S40 Topology ROC5 stay within 0.54 pp of the primary scaling, whereas fitting the background on real PDB pairs subtracts shared secondary structure and lowers Superfamily ROC5. Standard three-state local Gotoh dynamic programming yields forward score *S*_fwd_ and alignment path *A*; reverse-subtracted SW subtracts the reversed-query alignment score (*S*_out_ = *S*_fwd_ − *S*_rev_), and 3D-rescored SW multiplies *S*_out_ by 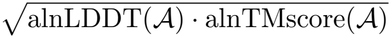 using Foldseek’s linked `libtmalign.a` [5, 11] and a scalar 15 Å LDDT [22] reimplementation. In our matched-hardware C++ aligner, `int8` target descriptors (zero-padded to 64 bytes) feed 16-lane AVX2 dot products and 16-lane Farrar [31] striped `int16` Gotoh SW. An on-disk CLI variant (`sw_fast_0p_mmap`; 78.3–79.0 B/res with `fp16` domain vectors, 8-bit 55D descriptors, and `fp32` *C*_*α*_) exposes `createdb` and `search` over memory-mapped files with full TM-score (`standard_TMscore + detailed_search_standard`; optional 1-pass `--tm-fast1` timings are listed separately in Extended Data Table 1 and Supplementary Table S8b). All timings use 16 CPU threads on an Intel Xeon Silver 4210 (AVX2+FMA) and report the mean of timed warm runs (Supplementary Note 7).

In **two-pass domain alignment** (fixed 15-residue rule), when Pass 1 leaves ≥ 15 unaligned residues on at least one flank of both chains, aligned rows [*q*_s1_, *q*_e1_] and columns [*t*_s1_, *t*_e1_] are masked to −10^6^ for a second Gotoh pass; a disjoint second hit *A*_2_ of length ≥ 15 with *S*_2_ > 0 (independently 3D-rescored in its own rigid frame) returns *S*_1_ + *S*_2_ and *A*_1_ ∪ *A*_2_. Two-pass alignment adds no parameters and applies to any local Gotoh Smith–Waterman score, including Foldseek’s 3Di+AA, so all head-to-head comparisons pair single-pass 0p with single-pass Foldseek and report two-pass results separately. For unmodified LoL-align, residue vectors are passed as 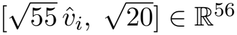 with Lorentz signature (55, 1) so the Lorentzian inner product equals 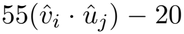, as used in all LoL-align pairings. For quaternary assemblies, monomer alignments are passed to Foldseek-Multimer’s C++ `scoremultimer` [29] and cross-checked with an independent rigid-body complex assembler (quatS, seeding Kabsch transforms from chain pairs and alternating Hungarian subunit assignment with rigid-body refinement before complex TM evaluation; Supplementary Table S6c).

### 4.5 Conformal risk control, Venn–Abers calibration, and benchmarks

Conformal risk control and Simplified Venn–Abers calibration are optional label-calibrated layers built on top of 0p’s zero-parameter scores. Queries are partitioned by whole SCOPe Fold or CATH Topology clusters into disjoint calibration folds *g* ∈ {1, …, *G*} and held-out test folds. With unclipped candidate-set bounds *K*_min_ = 0 and *K*_max_ = ∞, each threshold *λ* forms the non-self candidate set *C*_*λ*_(*q*) = {*t* ≠ *q* : *s*(*q, t*) ≥ *λ*} and fold-cluster false-negative rate FNR_*g*_(*λ*) = |*g*|^-1^ ∑_*q*∈*g*_ |*P*_*q*_ \ *C*_*λ*_(*q*)|/|*P*_*q*_| averaged over eligible queries (|*P*_*q*_| > 0, where *P*_*q*_ is the set of non-self positives for query *q*) across the *G* non-empty calibration clusters; setting 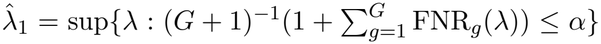 guarantees 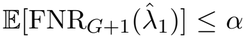 over exchangeable eligible fold clusters (`cFNR`, plotted in Fig. 5a; the query-averaged `qFNR` is reported in Supplementary Table S4c). Whenever a prefilter’s shortlist dropout exceeds *α* on the calibration split so no finite threshold can meet the recall guarantee, that split is uncertified (0% database elimination, requiring full search). The cosine cutoff 0.640 used on the CRISPR–Cas benchmarks is an empirical transfer threshold (the rounded mean of the SCOPe40 Fold Stage-1 calibration cutoffs at *α* = 0.10), applied without retuning; the exchangeability guarantee applies only to the fold-disjoint calibration procedure, not to this transfer. This unclipped Stage-1 procedure (*C*_1_) is primary; because it uses only Stage-1 cosines, it is exactly invariant to the Stage-2 score offset. An optional two-stage variant clips Stage 1 at *K*_max_ = 4,096 and then calibrates a Stage-2 cutoff (*C*_1_ → *C*_2_; Supplementary Note 3). Stage-2 Simplified Venn–Abers calibration evaluates held-out reliability by fitting isotonic Pool-Adjacent-Violators regressions across 20 random 50/50 fold-disjoint splits, provisionally assigning each candidate both labels to produce multiprobability intervals [*p*_lo_(*s*), *p*_hi_(*s*)] and point probabilities *p*_VA_(*s*) = *p*_hi_(*s*)/(1 − *p*_lo_(*s*) + *p*_hi_(*s*)). Separately, the final 276-knot production lookup tables shipped in `zerop` (Fig. 5c and Supplementary Table S4b) are fitted on all scored pairs of the full 999-query SCOPe40 or 1,000-query CATH S40 pure polymer-null matched-*k*_*q*_ shortlist, enforcing *P*(Family) ≤ *P*(Superfamily) ≤ *P*(Fold) (or *P*(S35) ≤ *P*(H) ≤ *P*(T) on CATH) and evaluated at arbitrary query scores by linear interpolation (`np.interp`).

Benchmarks follow established protocols across monomer, alignment-quality, multi-domain, multimer, and CRISPR–Cas panels (Supplementary Notes 2–8). Monomer retrieval uses SCOPe40 v2.01 (11,211 domains; 11,202 backbone-complete SCOPe40 domains after excluding 7 *C*_*α*_-only domains including `d2mysb_` and 2 short/incomplete chains, retained for paired comparison with Foldseek, though `0p` uses *C*_*α*_ alone; unlike Foldseek’s 80%/20% fold-split VQ-VAE training with all-versus-all SCOPe40 evaluation [11], we partition the 11,202 domains into a 250-query speed/ablation panel nested inside 999 backbone-complete development queries spanning 89 SCOPe folds out of 1,000 requested, an all-vs-all prefilter panel, 10,203 held-out queries excluding the 999 development queries, a 6,089-query strictly fold-disjoint subset spanning 1,105 unseen folds with zero overlap against the 89 development folds, and cross-database sensitivity subsets excluding 268 held-out and 159 fold-disjoint SCOPe40 domains sharing PDB chains with the 1,000 CATH v4.2 development queries, leaving 9,935 queries across 1,193 folds and 5,930 fold-disjoint queries across 1,104 folds; Supplementary Table S1d) [11] and CATH v4.2.0 S40 (30,744 domains; 1,000-query panel). Downstream evaluation tasks withheld during monomer descriptor and pooling design comprise HOMSTRAD (*n* = 800) [23], MALIDUP (*n* = 241) [24] and MALISAM (*n* = 130) [25],

CATH v4.2 S40 intact 2–4 domain crystal chains (*n* = 260, with Task A1’s 100 single-domain queries overlapping the CATH v4.2 monomer gallery), and clash-free `GGSGGS`-linked two-domain chimeras (*n* = 200). Quaternary benchmarks comprise our 200-complex CATH quaternary homology benchmark (512 chains, separate from Kim et al.’s [29] benchmarks, with 100 non-calibration queries inspected during multimer analysis; cross-checked with Official CATH v4.4.0 domain containment on 152 complexes / 413 chains, 68 non-calibration queries) and Kim et al.’s 3DComplex alignment panel (*n* = 931 pairs, 928 backbone-complete, all 931 evaluated against full `US-align` `-mm 1 -ter 0 -mol prot`, Supplementary Note 5) [29, 30]. Finally, targeted biological evaluations test five ancestral Cas13an orthologs plus AbiD/F and HEPT against eight canonical Cas13 structures [21] spiked into 11,202 SCOPe40 decoys (merged 11,217-entry database; benchmarked against live `DaliLite.v5` [3, 4] across the 11,130 DALI-importable decoys), alongside the nine-pair Class 2 / IscB / TnpB active-site benchmark (five chains of four proteins, 30 RuvC/HNH sites) [32–36] and 40 biologically labeled RuvC vs. HEPN pairs constructed here. Retrieval 95% confidence intervals use 10,000-replicate paired cluster bootstrap resampling whole fold or topology clusters.

## Data availability

All structural coordinates and reference alignments come from public repositories: SCOPe40 v2.01, CATH v4.2.0 S40, and Official CATH v4.4.0, HOMSTRAD, MALIDUP, MALISAM, 3DComplex, the Protein Data Bank, and the AlphaFold Protein Structure Database [2]. Precomputed `0p` feature stores, per-query retrieval matrices, speed and indexing benchmarks, conformal calibration tables, and SHA-256 provenance manifests will be deposited on Zenodo upon publication (with a reviewer-accessible Zenodo snapshot and pinned `zerop` release commit accompanying submission).

## Code availability

The standalone MIT-licensed `0p` package (including C++ AVX2 alignment kernels, Python featurization and FAISS / `e-means` indexing pipelines, conformal and Venn–Abers calibration modules, interactive geometry explorer, and benchmark reproduction scripts) is available at https://github.com/ronboger/zerop.

## Acknowledgements

We thank members of the Doudna lab and the Innovative Genomics Institute for helpful discussions, and Dr. Jamie Cate, Kenneth Loi, Michael Hla, Dr. Daniel Goodwin, and Stephen Lu for thoughtful comments on the manuscript. R.S.B. thanks the Henry Wheeler Center for Emerging and Neglected Diseases (CEND) at UC Berkeley for the Thomas C. Alber Science & Engineering for Global Health fellowship. J.A.D. is an investigator of the Howard Hughes Medical Institute (HHMI). This work was supported in part by HHMI and the National Science Foundation (NSF 2334028).

## Extended Data

**Extended Data Fig. 1.**
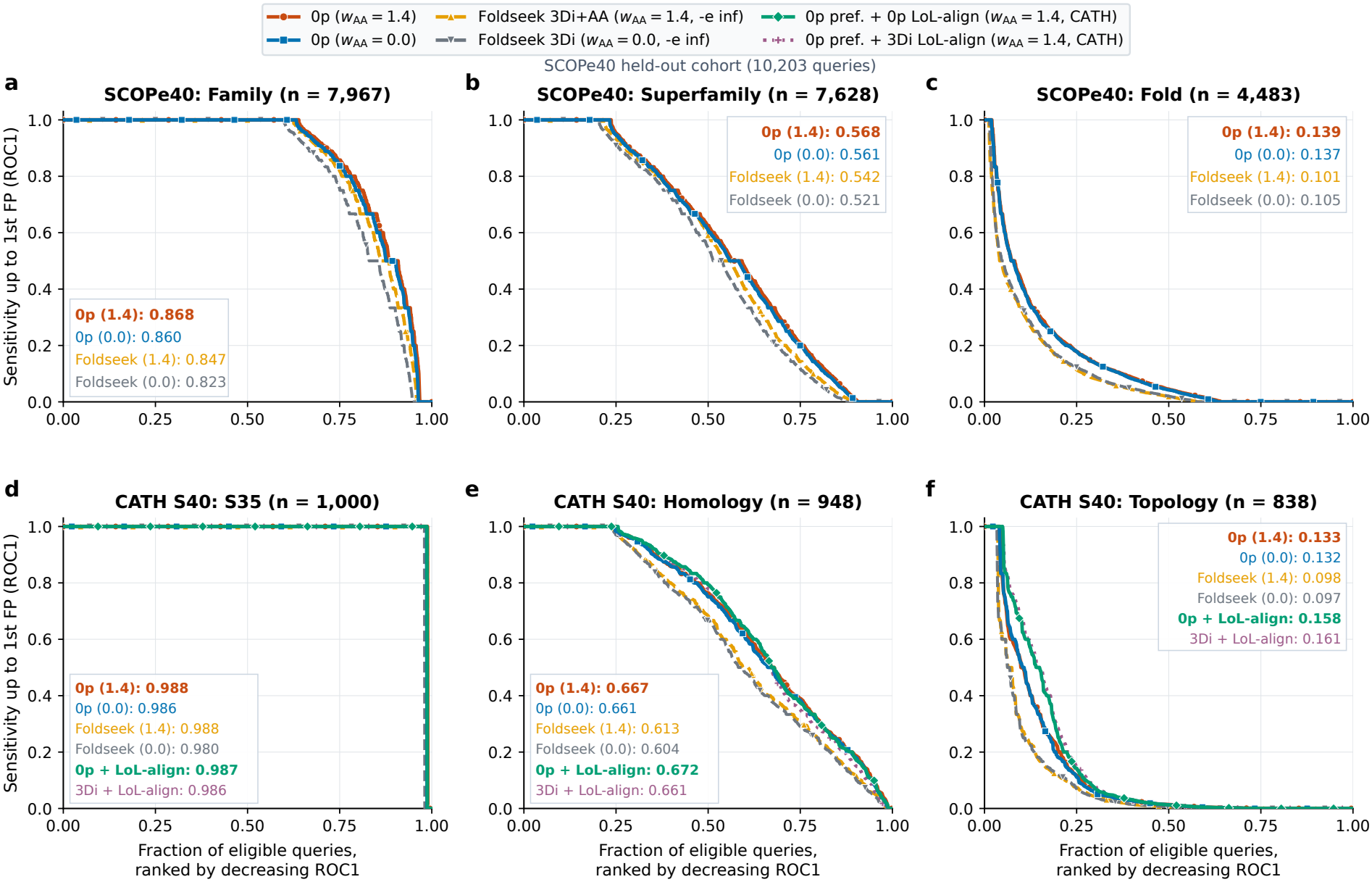
Cumulative ROC1 sensitivity distributions across SCOPe40 and CATH S40. **a–c**, Sensitivity before the first false positive (ROC1, eligible queries ranked independently by decreasing ROC1) on the 10,203 held-out SCOPe40 queries across Family (*n* = 7,967 eligible, **a**), Superfamily (*n* = 7,628, **b**), and Fold (*n* = 4,483, **c**), comparing strictly zero-parameter two-stage 3D-rescored `0p` (*w*_AA_ = 1.4 and 0.0) against stock Foldseek 3Di+AA / 3Di (`-e inf`) at matched per-query candidate budgets *k*_*q*_ (Supplementary Table S1d). **d–f**, Cumulative ROC1 distributions on the 1,000-query CATH S40 benchmark across S35 (*n* = 1,000, **d**), Homology (*n* = 948, **e**), and Topology (*n* = 838, **f**) for all six arms: two-stage 3D-rescored `0p` (*w*_AA_ = 1.4 and 0.0), stock Foldseek 3Di+AA and 3Di (`-e inf`), `0p` + multi-domain LoL-align (*w*_AA_ = 1.4), and stock 3Di + multi-domain LoL-align (*w*_AA_ = 1.4) evaluated on the shared pure polymer-null `0p` shortlist (omitted from 10,203-query SCOPe40 because stock LoL-align exceeds 1 s/query).

**Extended Data Fig. 2.**
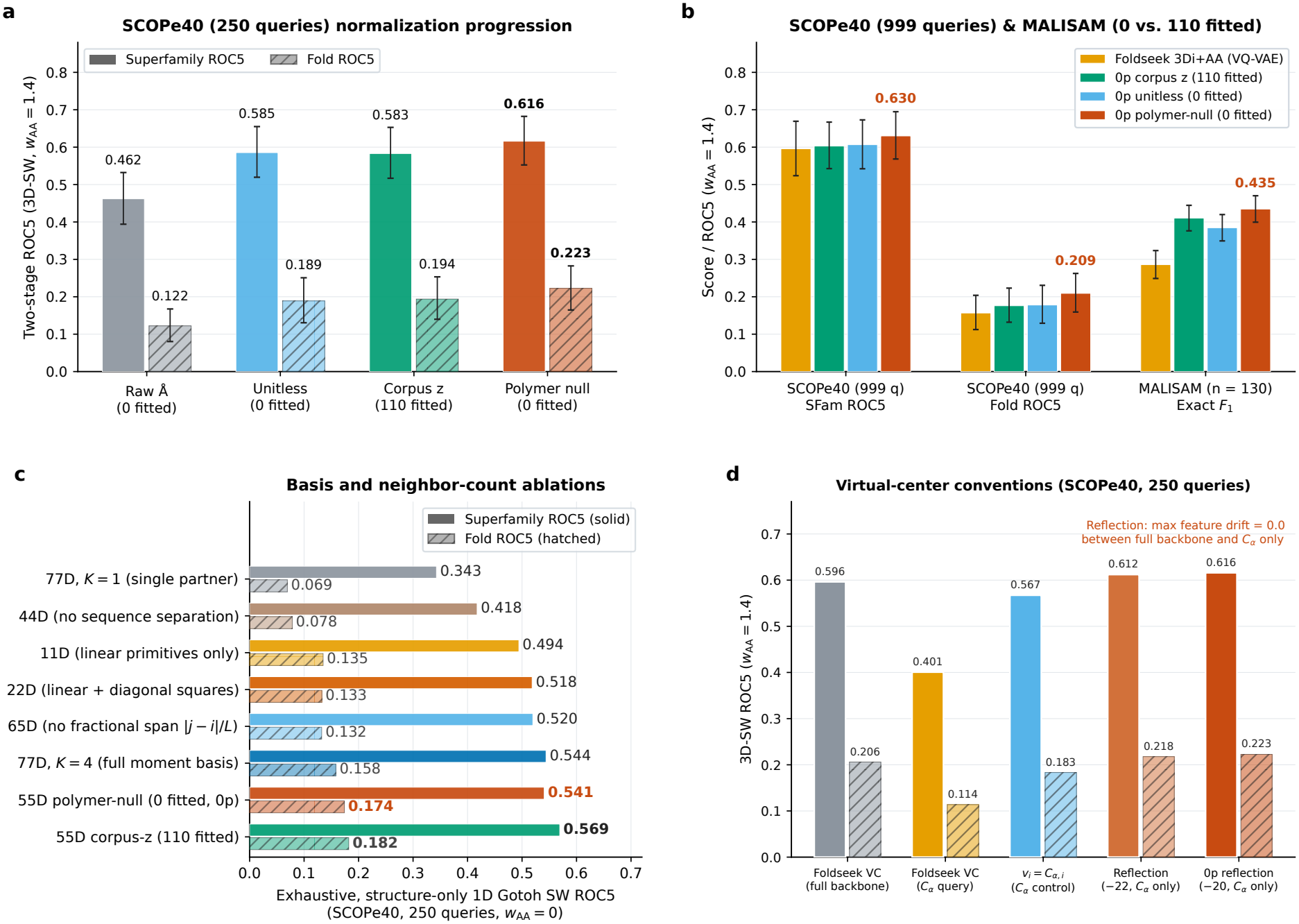
Zero-scalar normalization progression, geometric basis ablations, and virtual-center conventions. **a**, Two-stage SCOPe40 250-query ROC5 (pure polymer-null matched-*k*_*q*_ Stage 1, 3D-SW, *w*_AA_ = 1.4, ±95% fold-cluster CI) across raw-Ångström (0 fitted), bounds-only unitless (0 fitted), empirical corpus *z*-scoring (110 fitted), and closed-form 3D Gaussian-polymer null centering (`0p`, 0 fitted). **b**, SCOPe40 999-query development panel (pure polymer-null matched-*k*_*q*_ Stage 1) Superfamily/Fold ROC5 and MALISAM (*n* = 130) exact *F*_1_ (±95% 10,000-draw cluster bootstrap CIs) comparing Foldseek 3Di+AA, 110-scalar corpus *z*-scoring, zero-fitted uncentered unitless, and zero-fitted polymer-null `0p`. **c**, Paired exhaustive, structure-only 1D Gotoh SW ablations (*w*_AA_ = 0, SCOPe40 250-query) over the pre-pruning 11-primitive progression (Foldseek’s 10 primitives including self-bend *u*_1_ · *u*_2_ plus fractional contact span |*j* − *i*|*/L*, with diagonal squares 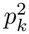 included in 22D–77D) isolating *K* = 4 versus *K* = 1, sequence separation (44D), linear-only (11D), linear plus diagonal squares (22D), fractional contact span |*j* − *i* |*/L* (65D), full 77D, and both 55D pruned bases (zero-fitted polymer-null `0p` and 110-scalar corpus-*z*; Supplementary Tables S1a,b,d). **d**, Two-stage SCOPe40 250-query Superfamily (solid) and Fold (hatched) ROC5 (*w*_AA_ = 1.4) comparing Foldseek’s virtual center on full-backbone inputs and *C*_*α*_-only queries (without *N, C* reconstruction), a raw *C*_*α*_ control (*v*_*i*_ = *x*_*i*_), and the *C*_*α*_ midpoint reflection at (55, −22) and (55, −20) (bit-identical between full-backbone and *C*_*α*_-only inputs, maximum feature drift 0.0; Supplementary Table S1b(v)).

**Extended Data Fig. 3.**
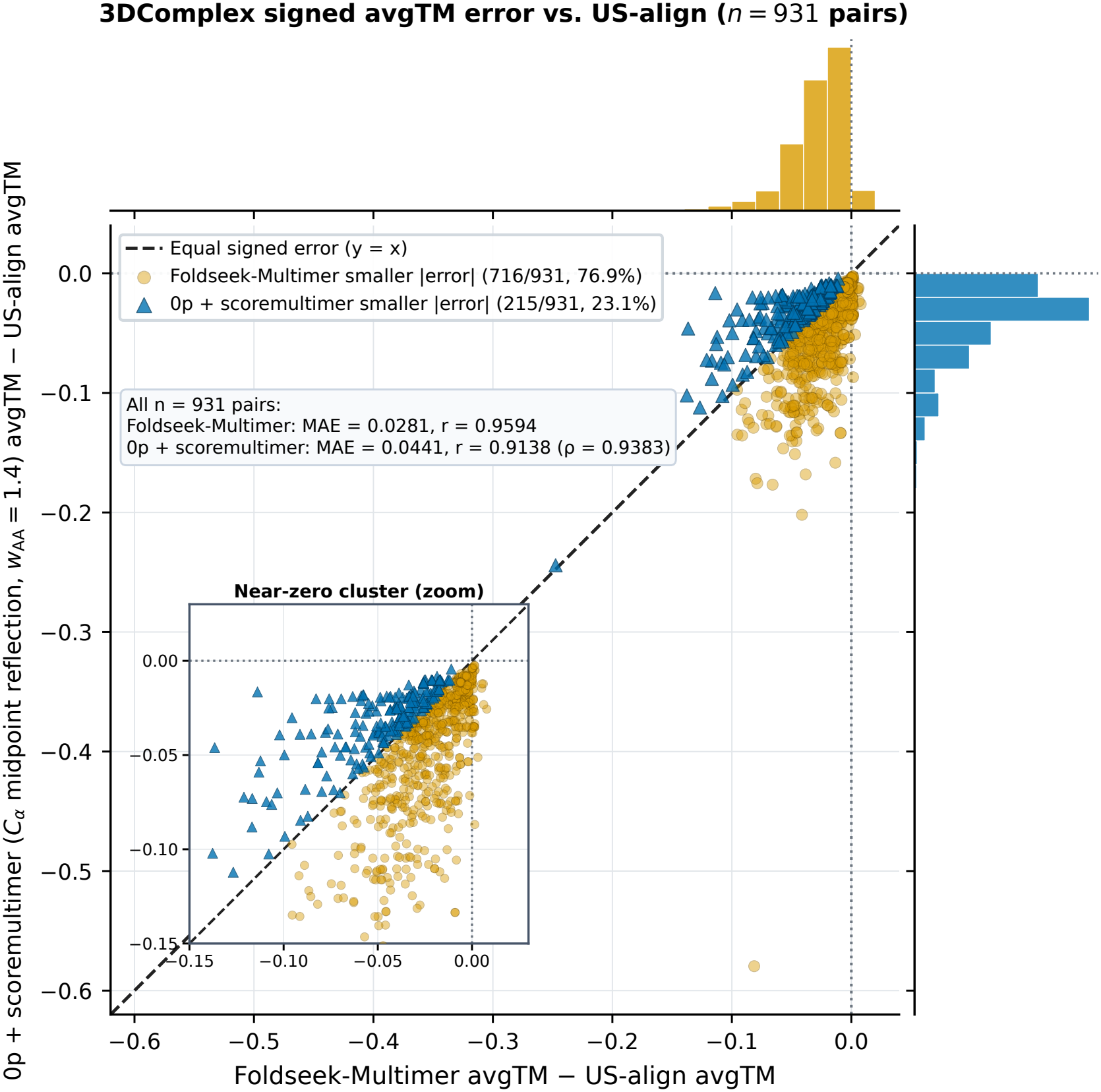
Paired signed-error comparison on Kim et al.’s 3DComplex alignment benchmark. Signed difference in complex `avgTM` relative to heuristic `US-align` -mm 1 silver-standard alignments across all *n* = 931 oligomeric pairs of 3DComplex (2–24 chains, zero exclusions, largely rigid high-similarity complexes with mean `US-align` `avgTM` = 0.896; `US-align` itself carries heuristic chain-mapping and superposition approximations; Supplementary Table S6c), with marginal difference distributions for Foldseek-Multimer (*x*-axis, MAE = 0.028, *r* = 0.959) and `0p` + `scoremultimer` (strictly *C*_*α*_-only, (55, *−*20), *w*_AA_ = 1.4, *y*-axis, MAE = 0.044, *r* = 0.914, Spearman *ρ* = 0.938), plus a zoomed inset around the dense near-zero cluster ([*−*0.15, +0.03]^2^). Blue triangles (|*y*| *<* |*x*|) mark pairs where `0p` lies strictly closer to `US-align` than Foldseek-Multimer (215/931, 23.1%).

**Extended Data Table 1.**
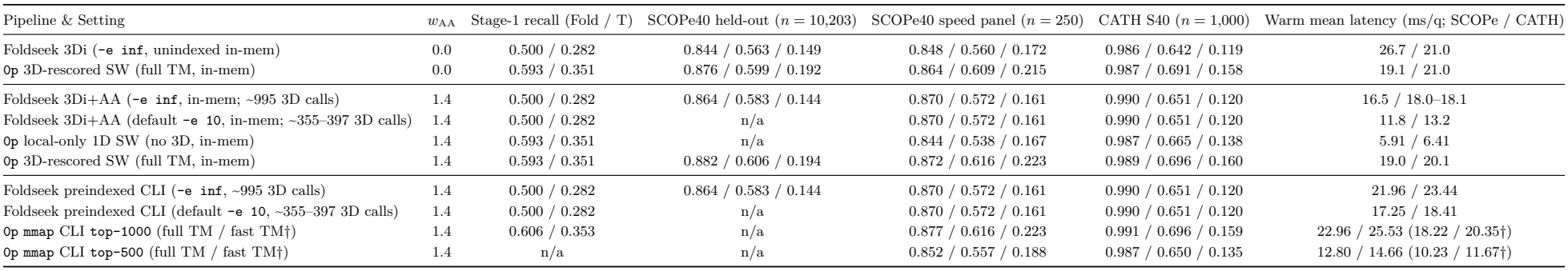
Two-stage monomer structure search sensitivity and audited mean-of-runs latency (16 CPU threads). Stage-1 recall gives zero-parameter polymer-null Fold (SCOPe40 all-vs-all) and Topology (CATH S40) shortlist recall at exact Foldseek-matched candidate counts *k*_*q*_ for matched-budget rows, and fixed Recall@1000 (`0.606 / 0.353`) for the `top-1000` CLI row. Retrieval sensitivity reports mean ROC5 across Family / Superfamily / Fold on SCOPe40 (10,203 held-out queries and 250-query speed panel) and S35 / Homology (H) / Topology (T) on CATH S40 (1,000 queries) for strictly zero-parameter Stage-1 + Stage-2 `0p` (with in-memory latencies measured on a fixed reference matched-*k*_*q*_ candidate list at identical 512D Stage-1 and matched-*k*_*q*_ Stage-2 counts; Supplementary Table S8b). Latency reports mean of timed warm runs (ms/query) from Supplementary Table S8b, separated cleanly into in-memory compute (top/middle) and on-disk CLI (`createindex` vs. `mmap`, bottom), contrasting Foldseek `-e inf` (~995 3D calls/query) with default `-e 10` (~355–397 3D calls/query) and `0p` full versus optional fast (`--tm-fast1†`) TM-score. Foldseek uses its native scalar TM/LDDT routines, while the timed `0p` CLI (`sw_fast_0p_mmap`) links Foldseek’s unmodified `libtmalign.a` and reimplements its scalar 15 Å LDDT; our optional in-memory AVX2+FMA vectorized TM/LDDT kernel is not enabled in the CLI and is excluded here because it would accelerate both methods equally (reported separately in Supplementary Table S8b). All primary `0p` rows (both in-memory and on-disk `mmap` CLI `top-1000`/`top-500`) use the *C*_*α*_ midpoint-reflection virtual center and (55, −20) (the local-only 1D row is reported and timed at *w*_AA_ = 1.4); 8-bit and `--tm-fast1` ROC5 match full precision within 0.0004.

## References

[1] John Jumper, Richard Evans, Alexander Pritzel, Tim Green, Michael Figurnov, Olaf Ronneberger, Kathryn Tunyasuvunakool, Russ Bates, Augustin Žídek, Anna Potapenko, et al. Highly accurate protein structure prediction with AlphaFold. Nature, 596(7873):583–589, 2021. doi: 10.1038/s41586-021-03819-2.

[2] Mihaly Varadi, Damian Bertoni, Paulyna Magana, Urmila Paramval, Ivanna Pidruchna, Malarvizhi Radhakrishnan, Maxim Tsenkov, Sreenath Nair, Milot Mirdita, Jingi Yeo, et al. AlphaFold Protein Structure Database in 2024: providing structure coverage for over 214 million protein sequences. Nucleic Acids Research, 52(D1):D368–D375, 2024. doi: 10.1093/nar/gkad1011.

[3] Liisa Holm. Dali server: structural unification of protein families. Nucleic Acids Research, 50 (W1):W210–W215, 2022. doi: 10.1093/nar/gkac387.

[4] Liisa Holm. Benchmarking fold detection by DaliLite v.5. Bioinformatics, 35(24):5326–5327, 2019. doi: 10.1093/bioinformatics/btz536.

[5] Yang Zhang and Jeffrey Skolnick. TM-align: a protein structure alignment algorithm based on the TM-score. Nucleic Acids Research, 33(7):2302–2309, 2005. doi: 10.1093/nar/gki524.

[6] Hitomi Hasegawa and Liisa Holm. Advances and pitfalls of protein structural alignment. Current Opinion in Structural Biology, 19(3):341–348, 2009. doi: 10.1016/j.sbi.2009.04.003.

[7] Yuzhen Ye and Adam Godzik. Flexible structure alignment by chaining aligned fragment pairs allowing twists. Bioinformatics, 19(Suppl 2):ii246–ii255, 2003. doi: 10.1093/bioinformatics/btg1086.

[8] Tymor Hamamsy, James T. Morton, Robert Blackwell, Daniel Berenberg, Nicholas Carriero, Vladimir Gligorijevic, Charlie E. M. Strauss, Julia Koehler Leman, Kyunghyun Cho, and Richard Bonneau. Protein remote homology detection and structural alignment using deep learning. Nature Biotechnology, 42(6):975–985, 2024. doi: 10.1038/s41587-023-01917-2.

[9] Ron S. Boger, Amy X. Lu, Seyone Chithrananda, Kevin Yang, Petr Skopintsev, Benjamin Adler, Eric Wallace, Peter H. Yoon, Pieter Abbeel, and Jennifer A. Doudna. TOPH (true retrieval of proteins homologs): adapting a contrastive question-answering framework for protein search. In ICML Workshop on Computational Biology, 2023.

[10] Lucas Gu, Ron S. Boger, and Jennifer A. Doudna. DALI-Vec: DALI-supervised sequence embeddings for high-recall protein structural retrieval. In NeurIPS Workshop on Agentic Life Sciences (AgenticLS), 2026.

[11] Michel van Kempen, Stephanie S. Kim, Charlotte Tumescheit, Milot Mirdita, Jeongjae Lee, Cameron L. M. Gilchrist, Johannes Söding, and Martin Steinegger. Fast and accurate protein structure search with Foldseek. Nature Biotechnology, 42(2):243–246, 2024. doi: 10.1038/s41587-023-01773-0.

[12] Martin Steinegger and Johannes Söding. MMseqs2 enables sensitive protein sequence searching for the analysis of massive data sets. Nature Biotechnology, 35(11):1026–1028, 2017. doi: 10.1038/nbt.3988.

[13] Temple F. Smith and Michael S. Waterman. Identification of common molecular subsequences. Journal of Molecular Biology, 147(1):195–197, 1981. doi: 10.1016/0022-2836(81)90087-5.

[14] Osamu Gotoh. An improved algorithm for matching biological sequences. Journal of Molecular Biology, 162(3):705–708, 1982. doi: 10.1016/0022-2836(82)90398-9.

[15] Jin Su, Chenchen Han, Yuyang Zhou, Junjie Shan, Xibin Zhou, and Fajie Yuan. SaProt: protein language modeling with structure-aware vocabulary. In Proceedings of the Twelfth International Conference on Learning Representations (ICLR), 2024.

[16] Michael Heinzinger, Konstantin Weissenow, Joaquin Gomez Sanchez, Adrian Henkel, Milot Mirdita, Martin Steinegger, and Burkhard Rost. Bilingual language model for protein sequence and structure. NAR Genomics and Bioinformatics, 6(4):lqae150, 2024. doi: 10.1093/nargab/lqae150.

[17] Lasse Reifenrath, Michel van Kempen, Gyuri Kim, Soo Hyun Kim, Mohammadreza Radnezhad, Cameron L. M. Gilchrist, Milot Mirdita, Martin Steinegger, and Johannes Söding. LoL-align: sensitive and fast probabilistic protein structure alignment. Nature Methods, 23 (11):2147–2150, 2026. doi: 10.1038/s41592-026-03249-w.

[18] Homer Jacobson and Walter H. Stockmayer. Intramolecular reaction in polycondensations. I. The theory of linear systems. The Journal of Chemical Physics, 18(12):1600–1606, 1950. doi: 10.1063/1.1747547.

[19] Jeff Johnson, Matthijs Douze, and Hervé Jégou. Billion-scale similarity search with GPUs. IEEE Transactions on Big Data, 7(3):535–547, 2021. doi: 10.1109/TBDATA.2019.2921572.

[20] Swann Bessa, Pierre-Emmanuel Mazaré, Gergely Szilvasy, Hugo Touvron, David Picard, Matthijs Douze, and Hervé Jégou. e-means: outperforming k-means (in one-tenth the epochs), 2026. URL https://arxiv.org/abs/2611.09501. arXiv:2611.09501.

[21] Peter H. Yoon, Zeyuan Zhang, Kenneth J. Loi, Benjamin A. Adler, Arushi Lahiri, Kamakshi Vohra, Honglue Shi, Daniel Bellieny Rabelo, Marena Trinidad, Ron S. Boger, Muntathar J. Al-Shimary, and Jennifer A. Doudna. Structure-guided discovery of ancestral CRISPR-Cas13 ribonucleases. Science, 385(6708):538–543, 2024. doi: 10.1126/science.adq0553.

[22] Valerio Mariani, Marco Biasini, Alessandro Barbato, and Torsten Schwede. lDDT: a local superposition-free score for comparing protein structures and models using distance difference tests. Bioinformatics, 29(21):2722–2728, 2013. doi: 10.1093/bioinformatics/btt473.

[23] Kenji Mizuguchi, Charlotte M. Deane, Tom L. Blundell, and John P. Overington. HOM-STRAD: a database of protein structure alignments for homologous families. Protein Science, 7(11):2469–2471, 1998. doi: 10.1002/pro.5560071126.

[24] Hua Cheng, Bong-Hyun Kim, and Nick V. Grishin. MALIDUP: a database of manually constructed structure alignments for duplicated domain pairs. Proteins, 70(4):1162–1166, 2008. doi: 10.1002/prot.21783.

[25] Hua Cheng, Bong-Hyun Kim, and Nick V. Grishin. MALISAM: a database of structurally analogous motifs in proteins. Nucleic Acids Research, 36(Database issue):D211–D217, 2008. doi: 10.1093/nar/gkm698.

[26] Ron S. Boger, Seyone Chithrananda, Anastasios N. Angelopoulos, Peter H. Yoon, Michael I. Jordan, and Jennifer A. Doudna. Functional protein mining with conformal guarantees. Nature Communications, 16:85, 2025. doi: 10.1038/s41467-024-55676-y.

[27] Anastasios N. Angelopoulos, Stephen Bates, Adam Fisch, Lihua Lei, and Tal Schuster. Conformal risk control. In Proceedings of the Twelfth International Conference on Learning Representations (ICLR), 2024.

[28] Vladimir Vovk and Ivan Petej. Venn–Abers predictors. In Proceedings of the Thirtieth Conference on Uncertainty in Artificial Intelligence (UAI), pages 829–838, 2014.

[29] Woosub Kim, Milot Mirdita, Eli Levy Karin, Cameron L. M. Gilchrist, Hugo Schweke, Johannes Söding, Emmanuel D. Levy, and Martin Steinegger. Rapid and sensitive protein complex alignment with Foldseek-Multimer. Nature Methods, 22(3):469–472, 2025. doi: 10.1038/s41592-025-02593-7.

[30] Chengxin Zhang, Morgan Shine, Anna Marie Pyle, and Yang Zhang. US-align: universal structure alignments of proteins, nucleic acids, and macromolecular complexes. Nature Methods, 19 (9):1109–1115, 2022. doi: 10.1038/s41592-022-01585-1.

[31] Michael Farrar. Striped Smith–Waterman speeds database searches six times over other SIMD implementations. Bioinformatics, 23(2):156–161, 2007. doi: 10.1093/bioinformatics/btl582.

[32] Hiroshi Nishimasu, F. Ann Ran, Patrick D. Hsu, Silvana Konermann, Soraya I. Shehata, Naoshi Dohmae, Ryuichiro Ishitani, Feng Zhang, and Osamu Nureki. Crystal structure of Cas9 in complex with guide RNA and target DNA. Cell, 156(5):935–949, 2014. doi: 10.1016/j.cell.2014.02.001.

[33] Takashi Yamano, Bernd Zetsche, Ryuichiro Ishitani, Feng Zhang, Hiroshi Nishimasu, and Osamu Nureki. Structural basis for the canonical and non-canonical PAM recognition by CRISPR-Cpf1. Molecular Cell, 67(4):633–645, 2017. doi: 10.1016/j.molcel.2017.06.035.

[34] Han Altae-Tran et al. The widespread IS200/IS605 transposon family encodes diverse programmable RNA-guided endonucleases. Science, 374(6563):57–65, 2021. doi: 10.1126/science.abj6856.

[35] Tautvydas Karvelis et al. Transposon-associated TnpB is a programmable RNA-guided DNA endonuclease. Nature, 599(7886):692–696, 2021. doi: 10.1038/s41586-021-04058-1.

[36] Gabriel Schuler, Chunyi Hu, and Ailong Ke. Structural basis for RNA-guided DNA cleavage by IscB-ωRNA and mechanistic comparison with Cas9. Science, 376(6600):1476–1481, 2022. doi: 10.1126/science.abq7220.

