## Supplementary Information for "A zero-parameter biophysical model outperforms learned protein structural alignments"

### Supplementary Information: Zero-parameter protein structure representation and search from first principles


December 3, 2026

*Companion to: A zero-parameter biophysical model outperforms learned protein structural alignments.*

All primary `0p` arms in this Supplementary Information use plain inner products with zero neural network weights and zero database-fitted descriptor statistics across Stage 1 and Stage 2 (evaluated alongside learned 3Di, competing aligners, and explicitly labeled reference-shortlist or corpus-standardized ablations). Throughout, `0p` uses the constant-free $C_\alpha$ midpoint-reflection virtual center scored at $55c - 20$. Supplementary Table S1b(v) compares virtual-center conventions. **Reference-shortlist** rows reuse one fixed matched-$k_q$ Stage-1 candidate list across arms so that only the Stage-2 component varies. Source code, evaluation scripts, and per-run data files backing Supplementary Tables S1–S9 are archived in the accompanying code repository.

#### 1 Contents



- **Supplementary Note 1:** Polymer-Null Moments, Normalization Progression, and Mechanistic Audits (*Supplementary Tables S1, S1a–S1e, S2*)
- **Supplementary Note 2:** Per-Residue Alignment Quality Across Normalization Schemes and Aligner Modes (*Supplementary Tables S3a–S3d*)
- **Supplementary Note 3:** Conformal Risk Control, Simplified Venn–Abers Calibration, and Lookup Tables (*Supplementary Tables S4a–S4c*)
- **Supplementary Note 4:** Subunit-Level Bipartite Hungarian Chain Matching Without Global $SE(3)$ Rigidity (*Supplementary Table S5*)
- **Supplementary Note 5:** Quaternary Complex Retrieval, Matched-Chain Rescoring, Official CATH Validation, and 3DComplex Audits (*Supplementary Tables S6a–S6c*)
- **Supplementary Note 6:** Multi-Domain Search Across CATH Levels, Boundary Localization, Hinge Flexibility, and Permutations (*Supplementary Tables S7a–S7c*)
- **Supplementary Note 7:** Stage-1 FAISS / `e-means` Indexing, On-Disk `mmap` Latency, Storage, and SW Scale Sensitivity (*Supplementary Tables S8a–S8e*)
- **Supplementary Note 8:** Live `DaliLite.v5`, Ancestral Cas13an, Bacterial Defense HEPN, and Class 2 CRISPR–Cas Benchmarks (*Supplementary Tables S9a–S9d*)

### 2 Supplementary Note 1: Polymer-Null Moments, Normalization Progression, and Mechanistic Audits

#### 2.1 Analytical Moments of the 10 Surviving Partner Primitives

Let residue $i \in \{1, \ldots, L\}$ have unit backbone steps $u_1(i) = \widehat{x_i - x_{i-1}}$ and $u_2(i) = \widehat{x_{i+1} - x_i}$, local binormal $e_n(i) = \widehat{u_1(i) \times u_2(i)}$, and $K = 4$ nearest non-adjacent virtual-center spatial neighbors $\{j_1, j_2, j_3, j_4\}$ ($|j_a - i| \geq 2$ within the same contiguous polypeptide segment; `0p` uses the constant-free $C_\alpha$ midpoint reflection $v_i = 2\,x_i - \frac{1}{2}(x_{i-1} + x_{i+1})$) weighted by $w_{i,a} \propto \exp(-d_{\text{vc}}(i, j_a)^2/(2\sigma_{\text{vc}}^2))$ with fixed physical contact-shell scale $\sigma_{\text{vc}} = 4.0$ Å (matching the $\approx 3.8$ Å peptide $C_\alpha$–$C_\alpha$ step and 4.5–5.0 Å inter-strand spacing) and $\sum_{a=1}^{4} w_{i,a} = 1$. Virtual-center distance $d_{\text{vc}}$ is used solely to select and weight the four spatial neighbors. For each neighbor $j_a$, all 10 primitives are computed from $C_\alpha$ backbone geometry: $u_3 = u_1(j_a)$, $u_4 = u_2(j_a)$, $u_5 = \widehat{x_{j_a} - x_i}$, $C_\alpha$–$C_\alpha$ contact distance $r_{ij_a} = \|x_{j_a} - x_i\|_2$, and signed sequence separation $s_{ij_a} = j_a - i$.

After pruning local chain bend $p_0 = u_1 \cdot u_2$, redundant $C_\alpha$-cone cosines $p_{2,3} = (u_1 \cdot u_5,\ u_3 \cdot u_5)$, and all diagonal squares $p_k^2$, the 10 surviving partner primitives use closed-form single-partner null means $\mu_{0,r}(L)$ and standard deviations $\sigma_{0,r}(L)$ under an unstructured 3D Gaussian polymer of length $L$:

1. **Partner bonded bend ($z_0 = p_1 = u_3 \cdot u_4$).** Centered at the tetrahedral exterior bond cosine $\mu_{0,0} = 1/3$ with uniform half-interval spread $\sigma_{0,0} = 1/(2\sqrt{3}) \approx 0.2887$ (half the isotropic cosine standard deviation $1/\sqrt{3}$; under the unconstrained isotropic-step null `vc_clean55_null`, $\mu_{0,0} = 0$ and $\sigma_{0,0} = 1/\sqrt{3}$).

2. **Non-bonded 3D directional cosines ($z_1, z_2, z_3 = p_4, p_5, p_6$ and local-frame hemisphere $z_9 = \chi_2 = e_n(i) \cdot u_5$).** By Archimedes' hat-box theorem, projecting an isotropic unit vector on $\mathbb{S}^2$ onto an independent unit axis yields a uniform distribution on $[-1, 1]$ with $\mu_0 = 0$ and $\sigma_0 = \sqrt{\int_{-1}^{1} \frac{1}{2} c^2\,dc} = 1/\sqrt{3} \approx 0.5774$.

3. **Steric $C_\alpha$–$C_\alpha$ contact distance ($z_4 = p_7 = r_{ij}$).** Under the 3D isotropic volume element $4\pi r^2\,dr$ weighted by $\exp(-r^2/(2\sigma_{\text{vc}}^2))$ ($\sigma_{\text{vc}} = 4.0$ Å) and truncated at the peptide steric exclusion radius $r \in [3.8, 20.0]$ Å, the radial density $w(r) \propto r^2 \exp(-r^2/32)$ yields truncated 3-d.o.f. chi (Maxwell–Boltzmann) moments $\mu_{0,4} = 7.152$ Å and $\sigma_{0,4} = 2.301$ Å analytically, and $\mu_{0,4} = 7.150$ Å, $\sigma_{0,4} = 2.302$ Å on the 2,049-point numerical grid used in the implementation (compared with untruncated 3-d.o.f. chi moments $\mu = 4\sqrt{8/\pi} \approx 6.383$ Å and $\sigma = 4\sqrt{3 - 8/\pi} \approx 2.703$ Å in `vc_clean55_null`).

4. **Loop-closure sequence separations ($z_5 = \operatorname{sign}(s)\min(|s|, 4)$, $z_6 = \operatorname{sign}(s)\ln(1 + |s|)$, and $z_7 = |s|/L$).** For a 3D Gaussian chain of length $L \geq 4$, the prior probability that two non-adjacent monomers separated by $\Delta = |j - i| \in \{2, \ldots, L - 1\}$ collide in 3D space combines the $(L - \Delta)$ pair multiplicity with the Jacobson–Stockmayer 3D loop-closure return scaling $\Delta^{-3/2}$:

   $$\mathbb{P}_0(\Delta \mid L) = \frac{(L - \Delta)\Delta^{-3/2}}{\sum_{d=2}^{L-1}(L - d)d^{-3/2}}.$$

   By sign symmetry of $s = j - i$, $\mu_{0,5} = \mu_{0,6} = 0$, with exact finite-$L$ variances $\sigma_{0,5}^2(L) = \sum_{\Delta=2}^{L-1} \mathbb{P}_0(\Delta \mid L)\min(\Delta, 4)^2$ and $\sigma_{0,6}^2(L) = \sum_{\Delta=2}^{L-1} \mathbb{P}_0(\Delta \mid L)\ln(1 + \Delta)^2$, whereas fractional contact span $f = \Delta/L$ has exact moments $\mu_{0,7}(L) = \sum_{\Delta=2}^{L-1} \mathbb{P}_0(\Delta \mid L)(\Delta/L)$ and $\sigma_{0,7}^2(L) =$

$\sum_{\Delta=2}^{L-1} \mathbb{P}_0(\Delta \mid L)(\Delta/L - \mu_{0,7}(L))^2$. (Omitting $\Delta^{-3/2}$ in `vc_clean55_null` gives uniform-pair weights $\mathbb{P}_{\text{unif}}(\Delta \mid L) \propto (L - \Delta)$ with asymptotic $\mu_f \to 1/3$ and $\sigma_f \to 1/\sqrt{18}$.)

5. **Signed 3D inter-segment packing torque (**$z_8 = \chi_1 = (u_1 \times u_3) \cdot u_5$**).** For independent isotropic unit vectors $u_1, u_3, u_5 \in \mathbb{S}^2$, $\mathbb{E}[\|u_1 \times u_3\|^2] = 1 - \mathbb{E}[(u_1 \cdot u_3)^2] = 2/3$; projecting onto $u_5$ multiplies variance by $1/3$, giving $\mu_{0,8} = 0$ and $\sigma_{0,8} = \sqrt{2}/3 \approx 0.4714$.

#### 2.2 Block Scaling and Proximity-Weight Norm Cancellation

For standardized single-partner coordinates $\hat{z}_{a,r} = (z_{a,r} - \mu_{0,r})/\sigma_{0,r}$, concatenating the 10-element linear block $\tilde{\mu}_{i,r} = \sum_{a=1}^{4} w_{i,a}\hat{z}_{a,r}$ and 45-element off-diagonal product block $\tilde{Q}_{i,rc} = \sum_{a=1}^{4} w_{i,a}\hat{z}_{a,r}\hat{z}_{a,c}$ $(r < c)$ with inverse-root block scaling $v_i = [\tilde{\mu}_i/\sqrt{10},\ \tilde{Q}_i/\sqrt{45}] \in \mathbb{R}^{55}$ gives equal nominal block energy across the 10 linear and 45 pairwise channels. Away from the $10^{-8}$ norm floor, $L_2$-normalizing $u_i = v_i/\|v_i\|_2$ cancels any common positive per-residue scalar factor $\sqrt{\sum_{a=1}^{4} w_{i,a}^2}$ algebraically without empirical corpus statistics.

#### 2.3 Progression Across Zero-Scalar Normalizations and Corpus Z-Scoring

Tables S1 and S1b summarize the normalization and basis controls in Extended Data Fig. 2. Scaling raw distances to unitless bounds restores balance with directional cosines. Polymer-null centering raises Fold ROC5 from 0.1889 to 0.2226 on SCOPe40 q250 and exact $F_1$ from 0.3845 to 0.4345 on MALISAM. The 110 corpus z-score scalars were fitted on fold-disjoint SCOPe training residues.

**Supplementary Table S1 |** Normalization Progression in SCOPe40 Retrieval and MALISAM Alignment

| 55D Normalization | Fitted Corpus Scalars | SCOPe40 q250 ROC5 | SCOPe40 q999 ROC5 | MALISAM Exact $F_1$ ($n = 130$) |
| --- | --- | --- | --- | --- |
| Raw Ångström | 0 | 0.8215 [0.7734, 0.8707] / 0.4619 [0.3940, 0.5322] / 0.1222 [0.0803, 0.1674] | n/a | n/a |
| Uncentered unitless | 0 | 0.8671 [0.8217, 0.9124] / 0.5854 [0.5195, 0.6550] / 0.1889 [0.1305, 0.2508] | 0.8734 [0.8394, 0.9058] / 0.6065 [0.5422, 0.6729] / 0.1779 [0.1292, 0.2306] | 0.384532 [0.3494, 0.4198] |
| Corpus z-score | 110 | 0.8633 [0.8166, 0.9088] / 0.5830 [0.5169, 0.6529] / 0.1939 [0.1399, 0.2533] | 0.8711 [0.8337, 0.9054] / 0.6029 [0.5426, 0.6670] / 0.1760 [0.1320, 0.2231] | 0.410367 [0.3762, 0.4445] |
| Polymer null | 0 | 0.8721 [0.8314, 0.9132] / 0.6158 [0.5524, 0.6823] / 0.2226 [0.1647, 0.2825] | 0.8779 [0.8440, 0.9101] / 0.6300 [0.5683, 0.6948] / 0.2091 [0.1592, 0.2624] | 0.434508 [0.3994, 0.4701] |

SCOPe40 cells give Family / Superfamily / Fold ROC5 using 3D-rescored SW at matched $k_q$. MALISAM uses pairwise 1D SW. Both use $w_{\text{AA}} = 1.4$. Brackets give 95% bootstrap CIs.

#### 2.4 Neighborhood and Basis Ablations, Stage-1 Recall, and Foldseek Comparisons

Tables S1a–S1e report the effects of neighborhood size, basis pruning, normalization, chirality, and coordinate noise, alongside shortlist recall and retrieval comparisons.

**Supplementary Table S1a |** Neighborhood Ablation in Exhaustive Structure-Only 1D Gotoh SW

| Corpus-Standardized Basis | Spatial Partners | SCOPe40 q250 ROC5 (Family / Superfamily / Fold) |
| --- | --- | --- |
| 77D full moment | $K = 1$ | 0.7205 [0.6630, 0.7809] / 0.3429 [0.2800, 0.4107] / 0.0693 [0.0475, 0.0921] |
| 77D full moment | $K = 4$ | 0.8616 [0.8115, 0.9099] / 0.5440 [0.4677, 0.6213] / 0.1582 [0.1027, 0.2167] |
| Difference (pp) | $K = 4$ minus $K = 1$ | +14.11 / +20.11 / +8.90 |

Brackets give 95% fold-cluster bootstrap CIs. Both runs score all non-self pairs for the 250 queries.

The one-neighbor 77D arm reaches Fold ROC5 0.0693 (0.069 at three decimals).

##### 2.4.1 Supplementary Table S1b | Basis Pruning, Cross-Product Subgroups, Neighbor Schedules, Chirality, Overhang, and Virtual-Center Controls

**(i) Structural basis and neighbor-count ablation (exhaustive SCOPe40 q250 1D Gotoh SW, $w_{\mathbf{AA}} = 0.0$)**

| Descriptor | Family / Superfamily / Fold ROC5 [95% CI] |
| --- | --- |
| 77D K=1 | 0.7205 [0.6630, 0.7809] / 0.3429 [0.2800, 0.4107] / 0.0693 [0.0475, 0.0921] |
| 44D no seq sep | 0.7989 [0.7439, 0.8540] / 0.4175 [0.3449, 0.4924] / 0.0783 [0.0409, 0.1204] |
| 11D linear | 0.8327 [0.7790, 0.8841] / 0.4942 [0.4069, 0.5835] / 0.1350 [0.0777, 0.1989] |
| 22D linear+diag | 0.8476 [0.7942, 0.8994] / 0.5185 [0.4383, 0.6009] / 0.1326 [0.0816, 0.1872] |
| 65D no frac span | 0.8470 [0.7955, 0.8968] / 0.5198 [0.4448, 0.5960] / 0.1323 [0.0828, 0.1873] |
| 77D K=4 | 0.8616 [0.8115, 0.9099] / 0.5440 [0.4677, 0.6213] / 0.1582 [0.1027, 0.2167] |
| 55D polymer-null | 0.8549 [0.8051, 0.9038] / 0.5407 [0.4612, 0.6247] / 0.1739 [0.1161, 0.2375] |
| 55D corpus-z | 0.8688 [0.8203, 0.9152] / 0.5692 [0.4963, 0.6444] / 0.1820 [0.1229, 0.2450] |

The first six arms use corpus-standardized blocks without row-wise $L_2$ normalization. The two 55D arms use the final $L_2$-normalized representation. The polymer-null 55D arm uses zero fitted scalars.

**(ii) Biophysical breakdown of all 45 off-diagonal cross-products**

| Cross-Product Family | Count | Geometric Role |
| --- | --- | --- |
| **Separation $\times$ 3D geometry** | 21 | Ties local 3D packing to how much of the chain a contact bridges (hairpin vs. domain core) |
| **Distance $\times$ angle** | 4 | Separates close parallel from close antiparallel contacts via sign flip under step reversal |
| **Chirality $\times$ angle** | 8 | Distinguishes opposite crossing handedness at fixed orientation angle |
| **Distance $\times$ chirality** | 2 | Distinguishes which face of a local backbone plane a close partner occupies ($\hat{z}_r \hat{z}_{\chi_2}$) |
| **Angle $\times$ angle** | 6 | Couples partner bend to incoming-step alignment |
| **Separation $\times$ separation (`5x6, 5x7, 6x7`)** | 3 | `5x6` is strictly positive ($\mathbb{E}_0[z_5 z_6] = 0.948$–$0.975$); `5x7` and `6x7` are odd in $s$ around mean span |
| **Chirality $\times$ chirality ($\chi_1 \times \chi_2$)** | 1 | Mirror-even coupling of crossing twist and local-plane face |

**(iii) Chirality control for the standalone polymer-null 512D Stage-1 representation**

| SCOPe40 Queries | Signed Chiralities | Family / Superfamily / Fold ROC5 [95% CI] | Lift (pp) |
| --- | --- | --- | --- |
| q250 | Omitted | 0.5729 [0.5169, 0.6365] / 0.2123 [0.1607, 0.2672] / 0.0541 [0.0289, 0.0810] | Reference |
| q250 | Retained | 0.5979 [0.5419, 0.6599] / 0.2270 [0.1745, 0.2828] / 0.0570 [0.0302, 0.0872] | +2.50 / +1.47 / +0.29 |
| q1000 | Omitted | 0.5701 [0.5262, 0.6203] / 0.2421 [0.1906, 0.2988] / 0.0512 [0.0302, 0.0741] | Reference |
| q1000 | Retained | 0.5932 [0.5471, 0.6454] / 0.2626 [0.2104, 0.3214] / 0.0582 [0.0349, 0.0854] | +2.30 / +2.05 / +0.70 |

The two chiralities lift Superfamily ROC5 by +1.47 pp on q250 and +2.05 pp on q1000. Brackets give marginal 95% fold-cluster bootstrap CIs.

**(iv) Adjacent-domain spillover in Part A1 crystal chains (3D-rescored SW, $w_{\mathbf{AA}} = 1.4$)**

| Stage-2 Normalization | Homologous Pairs | Domain Bleed [95% CI] | Domain Localization Precision |
| --- | --- | --- | --- |
| Uncentered unitless | 377 | 0.1819 [0.1262, 0.2217] | 0.8181 |
| Polymer null | 377 | 0.1014 [0.0686, 0.1300] | 0.8986 |

Polymer-null centering reduces bleed by 8.06 pp (44.29% relative) across 377 homologous query–chain pairs. Table S7a reports the broader Part A retrieval and localization benchmark.

##### (v) Virtual-center convention sweep and $C_\alpha$-only exactness (SCOPe40 q250; OOD SCOPe40/CATH q1000)

The retained design-ablation measurements include the Foldseek virtual center at $55c - 22$. The fixed-slope synthetic-polymer score offsets are $-20.22$ for the Foldseek virtual center and $-19.36$ for midpoint reflection.

| Virtual Center (Constants; Atoms Required) | Stage-1 ROC5 / Recall Fold | q250 1D SW / 3D-SW `ROC5` ($w_{\mathrm{AA}} = 0.0$) | q250 3D-SW `ROC5` ($w_{\mathrm{AA}} = 1.4$) | OOD SCOPe q1000 3D-SW (0.0 / 1.4) | OOD CATH q1000 3D-SW (0.0 / 1.4) |
| --- | --- | --- | --- | --- | --- |
| Foldseek virtual center (FS-VC; $\alpha = 270^\circ$, $\beta = 0^\circ$, $d = 2$, 3.07 Å; $N, C_\alpha, C$) | 0.5679 / 0.2210 / 0.0511; 0.5795 | 0.8190 / 0.4934 / 0.1407; 0.8686 / 0.5882 / 0.2044 | 0.8772 / 0.5962 / 0.2060 | n/a | n/a |
| **`0p` midpoint reflection ($v_i = 2\mathbf{CA}_i - \frac{1}{2}(\mathbf{CA}_{i-1} + \mathbf{CA}_{i+1})$; 0 constants; $C_\alpha$ only)** | **0.5979 / 0.2270 / 0.0570; 0.6077** | **0.8326 / 0.5150 / 0.1639; 0.8635 / 0.6086 / 0.2148** | **0.8721 / 0.6158 / 0.2226** | **0.8705 / 0.6206 / 0.2089; 0.8779 / 0.6300 / 0.2091** | **0.9874 / 0.6906 / 0.1581; 0.9894 / 0.6959 / 0.1598** |
| `ca_bis_3p8` (3.8 Å offset constant; $C_\alpha$ only) | 0.5836 / 0.2284 / 0.0658; 0.5919 | 0.8306 / 0.5198 / 0.1661; 0.8571 / 0.5882 / 0.2092 | 0.8665 / 0.5938 / 0.2123 | 0.8647 / 0.6052 / 0.2066; 0.8731 / 0.6123 / 0.2073 | 0.9856 / 0.6804 / 0.1559; 0.9870 / 0.6847 / 0.1558 |
| `ca_curv_2p5` (2.5 exponent constant; $C_\alpha$ only) | 0.6133 / 0.2347 / 0.0682; 0.6092 | 0.8391 / 0.5317 / 0.1788; 0.8636 / 0.6081 / 0.2210 | 0.8679 / 0.6177 / 0.2220 | 0.8724 / 0.6147 / 0.2140; 0.8784 / 0.6242 / 0.2121 | 0.9864 / 0.6902 / 0.1581; 0.9880 / 0.6941 / 0.1580 |
| `vc_3ca` (3-$C_\alpha$ centroid; $C_\alpha$ only) | 0.5781 / 0.2275 / 0.0691; 0.5849 | 0.8247 / 0.5043 / 0.1721; 0.8504 / 0.5788 / 0.2155 | 0.8631 / 0.5925 / 0.2129 | n/a | 0.9854 / 0.6747 / 0.1542; 0.9876 / 0.6792 / 0.1565 |
| `ca_only` (`d=0`; $C_\alpha$ only) | 0.5331 / 0.2039 / 0.0525; 0.5773 | 0.7297 / 0.3678 / 0.0939; 0.8413 / 0.5557 / 0.1867 | 0.8536 / 0.5672 / 0.1833 | n/a | n/a |

*The 16-mode q250 sweep spans FS-VC, four $C_\beta$ distances, five Foldseek angular rotations, `ca_only`, and three bisector offsets. The midpoint reflection and all pure $C_\alpha$ conventions are bit-identical between $C_\alpha$-only and full-backbone inputs (maximum drift 0.0) with zero Pulchra reconstruction; by contrast, FS-VC on a $C_\alpha$-only query against a full-backbone gallery collapses to 0.7144 / 0.4006 / 0.1137 (1.4) versus 0.8682 / 0.6120 / 0.2177 for the exact midpoint reflection (1D SW collapse: 0.3157 / 0.1105 / 0.0404). At 0.20 Å noise, rigid / per-atom / $C_\alpha$-only flip rates are 0.088% / 0.438% / 0.325% for FS-VC versus 0.180% / 0.165% / 0.180% for the midpoint reflection; mirror-image 1D SW score ratios are 0.2219 and 0.2420, respectively. In the virtual-center sensitivity runs on deeply split CRISPR–Cas domains, the midpoint reflection's lower background cosine shortens local extensions. At $w_{AA} = 1.4$, 1D Gotoh SW recovers 36/40 canonical-to-ancestral Cas13an pairs with fewer than five SCOPe40 false positives for FS-VC (mean 357 aligned pairs) versus 21/40 for `0p` (mean 319, Supplementary Table S9a). Two-pass 3D-SW aligns 17/30 RuvC/HNH catalytic sites exactly for FS-VC versus 15/30 for `0p` (Supplementary Table S9c). On the shared 40-pair Class 2 RuvC vs. HEPN Effector Benchmark, pooled AUROC is 0.9667 for one-pass `0p` at $w_{AA} = 0.0$ and 0.9900 for two-pass `0p` at $w_{AA} = 1.4$, versus 0.9950 for live `DaliLite.v5` (Supplementary Table S9d). The 250/250 baseline shortlists are exactly unchanged (maximum symmetric difference 0), and five-seed Stage-1 means are stable (midpoint reflection 0.6032 / 0.2344 / 0.0548).*

The paired curated comparison below uses midpoint reflection at $(55, -20)$ and Foldseek VC at $(55, -22)$ at $w_{\mathrm{AA}} = 1.4$.

| Alignment Panel | Exact $F_1$ Difference (pp) [95% CI] | Kabsch TM Difference (pp) [95% CI] |
| --- | --- | --- |
| HOMSTRAD | +0.95 [+0.58, +1.31] | +1.13 [+0.85, +1.42] |
| MALIDUP | +2.06 [+0.60, +3.54] | +2.11 [+1.22, +3.04] |
| MALISAM | +5.86 [+3.06, +8.67] | +3.27 [+1.95, +4.69] |

##### (vi) Cross-product subgroup ablations within the polymer-null 55D basis (SCOPe40 250-query matched-$k_q$ shortlist; all 10 linear primitives retained)

| Cross-Product Subgroup Variant | Dim (Quad) | Dropped Cross-Products (of 45) | 1D SW ($w_{\mathrm{AA}} = 0.0$) | 3D-SW ($w_{\mathrm{AA}} = 0.0$) | 3D-SW ($w_{\mathrm{AA}} = 1.4$) |
| --- | --- | --- | --- | --- | --- |
| Full 55D 0p baseline | 55 (45) | 0 | 0.8326 / 0.5150 / 0.1639 | 0.8635 / 0.6086 / 0.2148 | 0.8721 / **0.6158** / **0.2226** |
| Drop sep × sep (5x6, 5x7, 6x7) | 52 (42) | 3 | **0.8430** / **0.5340** / **0.1760** | **0.8683** / 0.6068 / **0.2179** | **0.8733** / 0.6138 / 0.2154 |
| Drop span × all | 46 (36) | 9 | 0.8294 / 0.5024 / 0.1544 | 0.8657 / **0.6087** / 0.2142 | 0.8717 / 0.6149 / 0.2139 |
| Drop all 24 sep cross-products | 31 (21) | 24 | 0.8158 / 0.4709 / 0.1384 | 0.8596 / 0.5910 / 0.2002 | 0.8671 / 0.5999 / 0.2054 |
| Drop angle × angle | 49 (39) | 6 | 0.8323 / 0.5149 / 0.1631 | 0.8617 / 0.6073 / 0.2151 | 0.8681 / 0.6139 / 0.2187 |
| Drop chirality × all | 38 (28) | 17 | 0.8223 / 0.4898 / 0.1516 | 0.8634 / 0.5993 / 0.2095 | 0.8686 / 0.6075 / 0.2115 |
| 3D AND gates only | 25 (15) | 30 | 0.8131 / 0.4599 / 0.1345 | 0.8554 / 0.5905 / 0.2008 | 0.8659 / 0.5979 / 0.2023 |
| Linear primitives only | 10 (0) | 45 | 0.7792 / 0.4032 / 0.1045 | 0.8505 / 0.5710 / 0.1930 | 0.8609 / 0.5877 / 0.1963 |

Panels (vi) and (vii) use the $C_\alpha$ midpoint reflection at $(55, -20)$ with CSLS set to zero. Cells give Family / Superfamily / Fold ROC5, with the highest unrounded score for each metric and scoring mode in bold.

**(vii) Neighbor-count ($K$), smooth all-neighbor Gaussian decay, and hard-radius sensitivity within the polymer-null 55D basis (SCOPe40 250-query matched-$k_q$ shortlist)**

| Neighbor Schedule | Weighting Rule (Same-Segment $\lvert j - i \rvert \geq 2$) | 1D SW ($w_{\mathrm{AA}} = 0.0$) | 3D-SW ($w_{\mathrm{AA}} = 0.0$) | 3D-SW ($w_{\mathrm{AA}} = 1.4$) |
| --- | --- | --- | --- | --- |
| Top-K ($K = 1$) | Unit weight on nearest eligible neighbor | 0.7647 / 0.4067 / 0.1090 | 0.8229 / 0.4983 / 0.1529 | 0.8252 / 0.5146 / 0.1531 |
| Top-K ($K = 2$) | Gaussian ($\sigma = 4.0$ Å) over the 2 nearest eligible neighbors | 0.8245 / 0.4933 / 0.1545 | 0.8505 / 0.5758 / 0.2020 | 0.8580 / 0.5854 / 0.1973 |
| Top-K ($K = 4$, 0p) | Gaussian ($\sigma = 4.0$ Å) over the 4 nearest eligible neighbors | **0.8326** / **0.5150** / 0.1639 | 0.8635 / **0.6086** / 0.2148 | 0.8721 / 0.6158 / 0.2226 |
| Top-K ($K = 6$) | Gaussian ($\sigma = 4.0$ Å) over the 6 nearest eligible neighbors | 0.8304 / 0.5141 / **0.1639** | 0.8637 / 0.6063 / 0.2211 | 0.8721 / 0.6202 / **0.2231** |
| Top-K ($K = 8$) | Gaussian ($\sigma = 4.0$ Å) over the 8 nearest eligible neighbors | 0.8275 / 0.5113 / 0.1617 | **0.8680** / 0.6056 / **0.2216** | **0.8758** / **0.6205** / 0.2212 |
| Top-K ($K = 12$) | Gaussian ($\sigma = 4.0$ Å) over the 12 nearest eligible neighbors | 0.8237 / 0.5006 / 0.1587 | 0.8637 / 0.6011 / 0.2194 | 0.8737 / 0.6166 / 0.2213 |
| All neighbors ($\sigma = 3$ Å) | Gaussian ($\sigma = 3.0$ Å) over all eligible neighbors | 0.8280 / 0.5103 / 0.1618 | 0.8660 / 0.6053 / 0.2215 | 0.8741 / 0.6167 / 0.2217 |
| All neighbors ($\sigma = 4$ Å) | Gaussian ($\sigma = 4.0$ Å) over all eligible neighbors | 0.8124 / 0.4708 / 0.1377 | 0.8596 / 0.5926 / 0.2132 | 0.8698 / 0.6104 / 0.2171 |
| All neighbors ($\sigma = 5$ Å) | Gaussian ($\sigma = 5.0$ Å) over all eligible neighbors | 0.7595 / 0.3781 / 0.1147 | 0.8544 / 0.5643 / 0.1932 | 0.8622 / 0.5864 / 0.1907 |
| Hard radius ($\leq 8$ Å) | Uniform over $d_{\mathrm{vc}} \leq 8$ Å ($K = 1$ fallback) | 0.8164 / 0.4878 / 0.1557 | 0.8583 / 0.5914 / 0.2162 | 0.8679 / 0.6035 / 0.2181 |

*Key takeaways (Supplementary Table S1b(vi,vii)).* Across 11,202 SCOPe40 domains and 1,905,301 valid residues, median neighbor distances under midpoint reflection are 4.41, 6.66, 7.04, 7.44, 8.30, and 9.68 Å at $k = 1, 4, 5, 6, 8$, and 12, respectively. For 62.42% of residues, $d_5 - d_4 \leq 0.5$ Å. The nearest $K = 4, 6, 8$, and 12 neighbors capture 55.73%, 68.15%, 76.49%, and 86.42% of the all-neighbor $\sigma = 4.0$ Å Gaussian weight on average. Before fallback, hard radii of 6 and 8 Å leave 18.78% and 1.33% of residues without eligible neighbors, respectively. At $w_{\mathrm{AA}} = 1.4$, removing any tested cross-product subgroup lowers 3D-rescored Fold ROC5. The 24 separation cross-products account for 1.72 of the 2.63 pp gain over the 10D linear-only basis (65.4% using the rounded gains).

**(viii) Covalent-neighbor exclusion ablation (SCOPe40 q250, $K = 4$)**

| Neighbor Exclusion | Polymer-Null Support | Stage-1 Standalone ROC5 | Stage-1 Recall at Matched $k_q$ | 1D SW ($w_{\mathrm{AA}} = 0.0$) | 3D-SW ($w_{\mathrm{AA}} = 0.0$) | 3D-SW ($w_{\mathrm{AA}} = 1.4$) |
| --- | --- | --- | --- | --- | --- | --- |
| **`excl = 1` (default `0p`)** | $\Delta \geq 2$ (original) | 0.5979 / 0.2270 / 0.0570 | 0.9167 / 0.7812 / 0.6077 | 0.8326 / 0.5150 / 0.1639 | 0.8635 / 0.6086 / 0.2148 | 0.8721 / 0.6158 / 0.2226 |
| `excl = 0` | $\Delta \geq 2$ (original) | 0.5946 / 0.2200 / 0.0546 | 0.9213 / 0.7706 / 0.5899 | 0.8332 / 0.5139 / 0.1620 | 0.8594 / 0.5995 / 0.2140 | 0.8676 / 0.6080 / 0.2162 |
| `excl = 0` | $\Delta \geq 1$ (updated) | 0.5855 / 0.2149 / 0.0522 | 0.9102 / 0.7613 / 0.5780 | 0.8223 / 0.4869 / 0.1480 | 0.8620 / 0.5951 / 0.2118 | 0.8669 / 0.6089 / 0.2110 |

Values are Family / Superfamily / Fold. Stage-1 recall uses the same Foldseek-matched $k_q$ budget for each query, with candidates selected by each arm. Stage 2 reranks the same frozen default shortlist for all arms to isolate the descriptor change. The 1D arm uses forward Gotoh SW. With `excl = 0`, covalent $i \pm 1$ neighbors occupy 17.4% (1,326,573 / 7,621,204) of nominal $K = 4$ slots across 11,202 SCOPe40 domains.

**Supplementary Table S1c |** Stage-1 Recall and Standalone Sensitivity at Foldseek-Matched $k_q$

| Benchmark (Mean Matched $k_q$) | Stage-1 Prefilter | Learned or Fitted Weights | Standalone Stage-1 ROC5 | Shortlist Recall at Matched $k_q$ |
| --- | --- | --- | --- | --- |
| **SCOPe40 250-Query** ($k_q = 991$) | Foldseek 3Di $k$-mer prefilter | VQ-VAE + $20 \times 20$ matrix | **0.6037 / 0.2356** / 0.0299 | 0.9083 / 0.7589 / 0.5312 |
| **SCOPe40 250-Query** ($k_q = 991$) | **0p domain-vector prefilter (512D, polymer-null)** | **0 parameters** | 0.5979 / 0.2270 / 0.0570 | **0.9167 / 0.7812 / 0.6077** |
| **SCOPe40 1,000-Query** ($k_q = 981$) | Foldseek 3Di $k$-mer prefilter | VQ-VAE + $20 \times 20$ matrix | **0.6082 / 0.2628** / 0.0315 | 0.9143 / 0.7774 / 0.5076 |
| **SCOPe40 1,000-Query** ($k_q = 981$) | **0p domain-vector prefilter (512D, polymer-null)** | **0 parameters** | 0.5932 / 0.2626 / 0.0582 | **0.9211 / 0.7941 / 0.5959** |
| **SCOPe40 All-vs-All 11,202** ($k_q = 964$) | Foldseek 3Di $k$-mer prefilter | VQ-VAE + $20 \times 20$ matrix | **0.6208 / 0.2687** / 0.0305 | 0.9108 / **0.7687** / 0.4996 |
| **SCOPe40 All-vs-All 11,202** ($k_q = 964$) | **0p domain-vector prefilter (512D, polymer-null)** | **0 parameters** | 0.6048 / 0.2603 / 0.0664 | **0.9202 / 0.7640 / 0.5927** |
| **CATH S40 1,000-Query** ($k_q = 995$) | Foldseek 3Di $k$-mer prefilter | VQ-VAE + $20 \times 20$ matrix | **0.9463** / 0.3898 / 0.0332 | **0.9910** / 0.7396 / 0.2821 |
| **CATH S40 1,000-Query** ($k_q = 995$) | **0p domain-vector prefilter (512D, polymer-null)** | **0 parameters** | 0.9537 / 0.4223 / 0.0492 | **0.9920 / 0.7614 / 0.3506** |

*Pure polymer-null 55D Stage-1 (zero corpus scalars; 256 B/domain in 4-bit). Matched-budget remote recall gains over Foldseek are +9.31 pp on all-vs-all SCOPe40 Fold (+7.65 pp on q250) and +6.85 pp on CATH S40 Topology.*

##### 2.4.2 Supplementary Table S1d | Exhaustive, Two-Stage, and $2 \times 2$ Prefilter $\times$ Aligner Retrieval vs. Foldseek

###### (i) Exhaustive all-pairs local-only and 3D-rescored alignment

| Benchmark and Scoring Mode | Queries | Non-Self Pairs | $w_{\mathrm{AA}}$ | `0p` ROC5 | Foldseek ROC5 | Paired ROC5 Gain (pp) [95% CI] | `0p` ROC1 | Foldseek ROC1 | Paired ROC1 Gain (pp) [95% CI] |
|---|---|---|---|---|---|---|---|---|---|
| SCOPe40 (3D-rescored) | 999 | 11,189,799 | 0.0 | 0.9005 / 0.6739 / 0.2349 | 0.8583 / 0.6024 / 0.1754 | +4.22 [+2.80, +5.85] / +7.14 [+4.56, +9.81] / +5.95 [+3.53, +8.43] | 0.8767 / 0.6098 / 0.1679 | 0.8307 / 0.5372 / 0.1225 | +4.60 [+2.93, +6.51] / +7.25 [+4.76, +9.75] / +4.53 [+2.18, +7.18] |
| SCOPe40 (3D-rescored) | 999 | 11,189,799 | 1.4 | 0.9116 / 0.6876 / 0.2351 | 0.8959 / 0.6311 / 0.1705 | +1.58 [+0.42, +2.64] / +5.66 [+3.02, +8.30] / +6.47 [+4.14, +8.86] | 0.8876 / 0.6205 / 0.1665 | 0.8731 / 0.5697 / 0.1183 | +1.45 [+0.25, +2.57] / +5.09 [+2.48, +7.67] / +4.82 [+2.75, +7.12] |
| CATH S40 (3D-rescored) | 1,000 | 30,743,000 | 0.0 | 0.9930 / 0.7516 / 0.1910 | 0.9884 / 0.6945 / 0.1489 | +0.46 [-0.02, +1.22] / +5.71 [+4.19, +6.97] / +4.21 [+1.62, +8.24] | 0.9900 / 0.7067 / 0.1552 | 0.9820 / 0.6455 / 0.1178 | +0.80 [+0.20, +1.76] / +6.12 [+4.49, +7.95] / +3.74 [+1.36, +7.60] |
| CATH S40 (3D-rescored) | 1,000 | 30,743,000 | 1.4 | 0.9950 / 0.7600 / 0.1902 | 0.9980 / 0.7117 / 0.1447 | -0.30 [-0.59, -0.04] / +4.82 [+3.49, +6.24] / +4.55 [+1.55, +8.98] | 0.9920 / 0.7145 / 0.1542 | 0.9950 / 0.6589 / 0.1154 | -0.30 [-0.73, +0.12] / +5.56 [+4.06, +7.51] / +3.88 [+1.19, +8.03] |
| SCOPe40 (local-only) | 999 | 11,189,799 | 0.0 | 0.8697 / 0.6018 / 0.1835 | 0.8031 / 0.4913 / 0.1152 | +6.66 [+4.56, +8.91] / +11.06 [+7.43, +14.66] / +6.83 [+3.92, +9.82] | 0.8424 / 0.5390 / 0.1274 | 0.7641 / 0.4225 / 0.0781 | +7.83 [+5.36, +10.39] / +11.64 [+8.41, +14.89] / +4.93 [+2.69, +7.35] |
| SCOPe40 (local-only) | 999 | 11,189,799 | 1.4 | 0.8839 / 0.6254 / 0.1872 | 0.8691 / 0.5667 / 0.1275 | +1.49 [+0.02, +2.95] / +5.87 [+2.46, +9.01] / +5.97 [+3.41, +8.49] | 0.8596 / 0.5605 / 0.1317 | 0.8421 / 0.5055 / 0.0864 | +1.74 [+0.17, +3.40] / +5.51 [+2.33, +8.55] / +4.53 [+2.31, +6.98] |
| CATH S40 (local-only) | 1,000 | 30,743,000 | 0.0 | 0.9910 / 0.7144 / 0.1620 | 0.9796 / 0.6162 / 0.1022 | +1.14 [+0.42, +2.32] / +9.83 [+7.44, +12.86] / +5.98 [+2.65, +11.64] | 0.9900 / 0.6720 / 0.1261 | 0.9750 / 0.5672 / 0.0816 | +1.50 [+0.70, +2.78] / +10.48 [+7.90, +13.69] / +4.45 [+1.82, +8.71] |
| CATH S40 (local-only) | 1,000 | 30,743,000 | 1.4 | 0.9938 / 0.7261 / 0.1644 | 0.9976 / 0.6684 / 0.1150 | -0.38 [-0.82, -0.03] / +5.77 [+3.84, +8.10] / +4.93 [+1.87, +9.93] | 0.9920 / 0.6836 / 0.1275 | 0.9940 / 0.6186 / 0.0898 | -0.20 [-0.66, +0.30] / +6.50 [+4.53, +9.06] / +3.77 [+1.40, +7.39] |

The SCOPe40 roster excludes one unalignable query. CIs use 10,000 paired fold- or topology-cluster bootstrap draws. Local-only rows use 1D Gotoh SW with reverse subtraction and query composition correction for `0p`. The Foldseek local-only baselines use 3Di at $w_{\mathrm{AA}} = 0.0$ and 3Di+AA at $w_{\mathrm{AA}} = 1.4$. With sequence scoring, local-only `0p` gains +5.9 pp on SCOPe40 Superfamily ROC5 (95% CI +2.46 to +9.01 pp) and +5.8 pp on CATH Homology ROC5 (95% CI +3.84 to +8.10 pp).

##### (ii) Two-stage 3D-rescored retrieval across SCOPe40 and CATH S40

| Stage-1 Prefilter (Matched $k_q$) | Stage-2 3D-Rescored Aligner | $w_{\mathrm{AA}}$ | SCOPe40 250-Query (Fam / SFam / Fold) | SCOPe40 1,000-Query / Held-Out 10,203 / Fold-Disjoint 6,089 (Fam / SFam / Fold) | CATH S40 1,000-Query (S35 / H / T) |
|---|---|---|---|---|---|
| Foldseek 3Di $k$-mer | Stock Foldseek 3Di | 0.0 | 0.8478 / 0.5601 / 0.1723 | 0.8426 / 0.5769 / 0.1601 | 0.9862 / 0.6416 / 0.1185 |
| **0p domain vector (512D, polymer-null)** | **0p polymer-null (55D, 0 scalars)** | 0.0 | **0.8635 / 0.6086 / 0.2148** | **0.8705 / 0.6206 / 0.2089** | 0.9874 / 0.6906 / 0.1581 |
| Foldseek 3Di $k$-mer | Stock Foldseek 3Di+AA | 1.4 | 0.8700 / 0.5724 / 0.1612 | 0.8659 / 0.5956 / 0.1566 | **0.9904** / 0.6512 / 0.1196 |
| **0p domain vector (512D, polymer-null)** | Raw Ångström 55D (0 scalars) (Extended Data Fig. 2 control) | 1.4 | 0.8215 / 0.4619 / 0.1222 | n/a | n/a |
| **0p domain vector (512D, polymer-null)** | Corpus-standardized 55D (110 scalars) (Extended Data Fig. 2 control) | 1.4 | 0.8633 / 0.5830 / 0.1939 | 0.8711 / 0.6029 / 0.1760 | n/a |
| **0p domain vector (512D, polymer-null)** | Uncentered unitless 55D (0 scalars) (Extended Data Fig. 2 control) | 1.4 | 0.8671 / 0.5854 / 0.1889 | 0.8734 / 0.6065 / 0.1779 | n/a |
| **0p domain vector (512D, polymer-null)** | **0p polymer-null (55D, 0 scalars)** | 1.4 | **0.8721 / 0.6158 / 0.2226** | **0.8779 / 0.6300 / 0.2091** | 0.9894 / 0.6959 / 0.1598 |
| **0p domain vector (512D, polymer-null, All-vs-All 11,202)** | **0p polymer-null (55D, 0 scalars)** | 0.0 | n/a | **0.8758 / 0.6018 / 0.1954** | n/a |
| **0p domain vector (512D, polymer-null, All-vs-All 11,202)** | **0p polymer-null (55D, 0 scalars)** | 1.4 | n/a | **0.8816 / 0.6084 / 0.1966** | n/a |
| Foldseek 3Di $k$-mer (Held-Out 10,203) | Stock Foldseek 3Di | 0.0 | n/a | 0.8442 / 0.5628 / 0.1490 | n/a |
| **0p domain vector (512D, polymer-null, Held-Out 10,203)** | **0p polymer-null (55D, 0 scalars)** | 0.0 | n/a | **0.8764 / 0.5993 / 0.1924** ($\Delta$ vs. FS: $+3.22/+3.65/+4.34$ $[+2.34, +6.12]$) | $\Delta$ vs. FS: $+0.12/+4.89$ $[+2.23, +8.95]/+3.96$ $[+0.47, +9.61]$ |
| Foldseek 3Di $k$-mer (Held-Out 10,203) | Stock Foldseek 3Di+AA | 1.4 | n/a | 0.8636 / 0.5829 / 0.1438 | n/a |
| **0p domain vector (512D, polymer-null, Held-Out 10,203)** | **0p polymer-null (55D, 0 scalars)** | 1.4 | n/a | **0.8820 / 0.6056 / 0.1938** ($\Delta$ vs. FS: $+1.85/+2.27$ $[+0.38, +4.03]/+5.00$ $[+3.15, +6.67]$) | $\Delta$ vs. FS: $-0.10/+4.47$ $[+1.63, +8.91]/+4.02$ $[+0.25, +9.79]$ |
| Foldseek 3Di $k$-mer (Fold-Disjoint 6,089; 1,105 unseen folds) | Stock Foldseek 3Di | 0.0 | n/a | 0.8418 / 0.5556 / 0.0920 | n/a |
| **0p domain vector (512D, polymer-null, Fold-Disjoint 6,089)** | **0p polymer-null (55D, 0 scalars)** | 0.0 | n/a | **0.8789 / 0.5882 / 0.1454** ($\Delta$ Fold $+5.33$ $[+1.56, +9.16]$) | n/a |
| Foldseek 3Di $k$-mer (Fold-Disjoint 6,089; 1,105 unseen folds) | Stock Foldseek 3Di+AA | 1.4 | n/a | 0.8597 / 0.5773 / 0.0876 | n/a |
| **0p domain vector (512D, polymer-null, Fold-Disjoint 6,089)** | **0p polymer-null (55D, 0 scalars)** | 1.4 | n/a | **0.8840 / 0.5944 / 0.1517** ($\Delta$ Fold $+6.41$ $[+2.86, +10.42]$) | n/a |

*Query cohorts and paired cluster-bootstrap 95% CIs (10,000 draws).* The 999 SCOPe40 development queries span 89 folds; the 10,203 held-out queries span 1,194 folds (eligible counts: 7,967 Family, 7,628 Superfamily, 4,483 Fold; CATH S40 1,000-query: 1,000 S35, 948 Homology, 838 Topology). Paired `0p`-minus-Foldseek Fold ROC5 deltas on the same cohort are $+5.00$ ($[+3.15, +6.67]$) pp at 1.4 (Superfamily $+2.27$, $[+0.38, +4.03]$ pp) and $+4.34$ ($[+2.34, +6.12]$) pp at 0.0.

##### (iii) $2 \times 2$ Stage-1 prefilter $\times$ Stage-2 aligner swap at matched $k_q$

| Stage-1 Prefilter | Stage-2 Aligner | $w_{\mathrm{AA}}$ | SCOPe40 q999 ROC5 | SCOPe40 q999 ROC1 | CATH S40 q1000 ROC5 | CATH S40 q1000 ROC1 |
|---|---|---|---|---|---|---|
| Foldseek 3Di $k$-mer | Stock Foldseek | 0.0 | 0.8426 / 0.5769 / 0.1601 | 0.8208 / 0.5230 / 0.1141 | 0.9862 / 0.6416 / 0.1185 | 0.9800 / 0.6044 / 0.0965 |
| Foldseek 3Di $k$-mer | `0p` 3D-rescored SW | 0.0 | 0.8684 / 0.6214 / 0.2050 | 0.8504 / 0.5723 / 0.1475 | 0.9884 / 0.6683 / 0.1322 | 0.9860 / 0.6378 / 0.1109 |
| `0p` 512D | Stock Foldseek | 0.0 | 0.8444 / 0.5698 / 0.1666 | 0.8197 / 0.5126 / 0.1129 | 0.9858 / 0.6573 / 0.1405 | 0.9820 / 0.6217 / 0.1154 |
| `0p` 512D | `0p` 3D-rescored SW | 0.0 | 0.8705 / 0.6206 / 0.2092 | 0.8514 / 0.5695 / 0.1499 | 0.9874 / 0.6906 / 0.1581 | 0.9860 / 0.6612 / 0.1320 |
| Foldseek 3Di $k$-mer | Stock Foldseek | 1.4 | 0.8659 / 0.5956 / 0.1566 | 0.8491 / 0.5470 / 0.1096 | 0.9904 / 0.6512 / 0.1196 | 0.9880 / 0.6127 / 0.0983 |
| Foldseek 3Di $k$-mer | `0p` 3D-rescored SW | 1.4 | 0.8739 / 0.6307 / 0.2049 | 0.8568 / 0.5800 / 0.1474 | 0.9896 / 0.6719 / 0.1327 | 0.9880 / 0.6415 / 0.1108 |
| `0p` 512D | Stock Foldseek | 1.4 | 0.8652 / 0.5917 / 0.1679 | 0.8478 / 0.5405 / 0.1196 | 0.9918 / 0.6701 / 0.1410 | 0.9910 / 0.6359 / 0.1133 |
| `0p` 512D | `0p` 3D-rescored SW | 1.4 | 0.8779 / 0.6300 / 0.2091 | 0.8594 / 0.5803 / 0.1502 | 0.9894 / 0.6959 / 0.1598 | 0.9880 / 0.6669 / 0.1331 |

SCOPe40 uses identical per-query shortlist sizes across the four arms (mean 981.43 candidates). The `0p` aligner uses int8 for both shortlists in this control.

| SCOPe40 q999 Paired Contrast | $w_{\mathrm{AA}}$ | ROC5 Difference (pp) [95% CI] | ROC1 Difference (pp) [95% CI] |
|---|---|---|---|
| `0p` Stage 1 minus Foldseek Stage 1 (fixed `0p` Stage 2) | 0.0 | +0.21 [-1.43, +1.81] / -0.08 [-2.31, +2.00] / +0.42 [-1.81, +2.09] | +0.10 [-1.43, +1.55] / -0.27 [-2.31, +1.63] / +0.24 [-1.61, +1.64] |
| `0p` Stage 2 minus Foldseek Stage 2 (fixed `0p` Stage 1) | 0.0 | +2.61 [+1.68, +3.70] / +5.08 [+3.23, +7.11] / +4.26 [+2.80, +5.85] | +3.17 [+1.91, +4.58] / +5.69 [+3.74, +7.83] / +3.70 [+1.98, +5.67] |
| `0p` Stage 2 minus Foldseek Stage 2 (fixed Foldseek Stage 1) | 0.0 | +2.58 [+1.78, +3.46] / +4.45 [+2.75, +6.06] / +4.49 [+2.44, +6.85] | +2.97 [+1.90, +4.06] / +4.93 [+3.06, +6.74] / +3.34 [+1.16, +5.96] |
| `0p` Stage 1 minus Foldseek Stage 1 (fixed Foldseek Stage 2) | 0.0 | +0.18 [-1.29, +1.51] / -0.71 [-2.46, +0.78] / +0.65 [-0.82, +1.90] | -0.11 [-1.49, +1.00] / -1.04 [-2.64, +0.30] / -0.11 [-1.31, +0.88] |
| `0p` Stage 1 minus Foldseek Stage 1 (fixed `0p` Stage 2) | 1.4 | +0.40 [-1.27, +2.05] / -0.07 [-2.43, +2.10] / +0.42 [-1.61, +2.00] | +0.26 [-1.26, +1.71] / +0.03 [-2.08, +1.95] / +0.29 [-1.38, +1.57] |
| `0p` Stage 2 minus Foldseek Stage 2 (fixed `0p` Stage 1) | 1.4 | +1.27 [+0.59, +1.98] / +3.83 [+1.99, +5.72] / +4.12 [+2.83, +5.39] | +1.16 [+0.32, +1.94] / +3.99 [+1.88, +6.09] / +3.06 [+1.81, +4.41] |
| `0p` Stage 2 minus Foldseek Stage 2 (fixed Foldseek Stage 1) | 1.4 | +0.81 [-0.05, +1.59] / +3.51 [+1.75, +5.17] / +4.83 [+2.94, +6.81] | +0.77 [-0.16, +1.67] / +3.30 [+1.24, +5.37] / +3.78 [+2.04, +5.71] |
| `0p` Stage 1 minus Foldseek Stage 1 (fixed Foldseek Stage 2) | 1.4 | -0.07 [-1.65, +1.41] / -0.39 [-2.30, +1.27] / +1.13 [-0.19, +2.25] | -0.13 [-1.62, +1.31] / -0.65 [-2.32, +0.79] / +1.01 [+0.01, +1.89] |

| CATH S40 q1000 Paired Contrast | $w_{\mathrm{AA}}$ | ROC5 Difference (pp) [95% CI] | ROC1 Difference (pp) [95% CI] |
|---|---|---|---|
| `0p` Stage 2 minus Foldseek Stage 2 (fixed Foldseek Stage 1) | 0.0 | +0.22 [-0.14, +0.79] / +2.66 [+1.91, +3.28] / +1.37 [+0.23, +2.71] | +0.60 [+0.08, +1.45] / +3.34 [+2.47, +4.24] / +1.44 [+0.32, +2.92] |
| `0p` Stage 2 minus Foldseek Stage 2 (fixed Foldseek Stage 1) | 1.4 | -0.08 [-0.36, +0.06] / +2.07 [+1.48, +2.77] / +1.31 [-0.28, +2.93] | +0.00 [-0.30, +0.30] / +2.87 [+2.06, +3.93] / +1.25 [-0.33, +2.98] |

On CATH, the Topology gain on the Foldseek shortlist is +1.37 pp without sequence scoring and +1.31 pp with it (+1.4 and +1.3 pp at one decimal).

Each gain compares the `0p` shortlist with Foldseek's shortlist at fixed Stage 2.

| CATH q1000 Stage-2 Aligner | $w_{\mathrm{AA}}$ | Stage-1 Gain in S35 ROC5 (pp) | Homology Gain (pp) | Topology Gain (pp) |
| --- | --- | --- | --- | --- |
| Stock Foldseek | 0.0 | -0.0 | +1.6 | +2.2 |
| `0p` 3D-rescored SW | 0.0 | -0.1 | +2.2 | +2.6 |
| Stock Foldseek | 1.4 | +0.1 | +1.9 | +2.1 |
| `0p` 3D-rescored SW | 1.4 | -0.0 | +2.4 | +2.7 |

| Cohort | Initial Queries | Retained Queries | Retained Folds | $w_{\mathrm{AA}}$ | `0p` ROC5 | Foldseek ROC5 | Paired ROC5 Gain (pp) [95% CI] | `0p` ROC1 | Foldseek ROC1 | Paired ROC1 Gain (pp) [95% CI] |
| --- | --- | --- | --- | --- | --- | --- | --- | --- | --- | --- |
| Held out | 10,203 | 9,935 | 1,193 | 0.0 | 0.8753 / 0.5987 / 0.1918 | 0.8426 / 0.5620 / 0.1485 | +3.27 [+2.14, +4.52] / +3.67 [+1.69, +5.57] / +4.34 [+2.31, +6.13] | 0.8593 / 0.5606 / 0.1363 | 0.8214 / 0.5200 / 0.1043 | +3.79 [+2.67, +5.02] / +4.07 [+2.23, +5.89] / +3.20 [+1.76, +4.60] |
| Held out | 10,203 | 9,935 | 1,193 | 1.4 | 0.8811 / 0.6050 / 0.1932 | 0.8622 / 0.5824 / 0.1438 | +1.88 [+0.81, +3.07] / +2.26 [+0.31, +4.08] / +4.94 [+3.09, +6.60] | 0.8666 / 0.5676 / 0.1387 | 0.8459 / 0.5413 / 0.1010 | +2.08 [+1.02, +3.26] / +2.63 [+0.85, +4.35] / +3.78 [+2.44, +5.15] |
| Fold disjoint | 6,089 | 5,930 | 1,104 | 0.0 | 0.8783 / 0.5887 / 0.1454 | 0.8403 / 0.5558 / 0.0922 | +3.80 [+2.35, +5.53] / +3.28 [+0.69, +5.83] / +5.32 [+1.59, +9.13] | 0.8631 / 0.5573 / 0.0972 | 0.8202 / 0.5218 / 0.0631 | +4.29 [+2.87, +5.95] / +3.55 [+1.07, +6.01] / +3.41 [+0.35, +6.79] |
| Fold disjoint | 6,089 | 5,930 | 1,104 | 1.4 | 0.8836 / 0.5948 / 0.1516 | 0.8584 / 0.5777 / 0.0876 | +2.52 [+1.13, +4.15] / +1.71 [-0.77, +4.12] / +6.40 [+2.78, +10.44] | 0.8706 / 0.5634 / 0.1051 | 0.8443 / 0.5437 / 0.0638 | +2.64 [+1.25, +4.26] / +1.97 [-0.37, +4.27] / +4.13 [+1.58, +7.13] |

**(iv) Excluding SCOPe40 query chains also present in CATH S40**

The exclusion uses the PDB accession and chain ID on the query side. Both methods use the full alignable SCOPe40 gallery.

**(v) FP32 local-only Gotoh SW on matched shortlists**

| Benchmark | $w_{\mathrm{AA}}$ | ROC5 | ROC1 |
| --- | --- | --- | --- |
| SCOPe40 q250 | 0.0 | 0.8326 / 0.5150 / 0.1639 | 0.8091 / 0.4681 / 0.1166 |
| SCOPe40 q250 | 1.4 | 0.8443 / 0.5380 / 0.1672 | 0.8281 / 0.4844 / 0.1201 |
| CATH S40 q1000 | 0.0 | 0.9860 / 0.6546 / 0.1338 | 0.9850 / 0.6235 / 0.1053 |
| CATH S40 q1000 | 1.4 | 0.9874000 / 0.6650880 / 0.1381477 | 0.9870 / 0.6351 / 0.1073 |

##### 2.4.3 Supplementary Table S1e | Contact Variance Retention and Coordinate-Noise Stability

**(i) Linear $R^2$ readout of geometry from 3Di and the 55D descriptor**

| Geometric Feature | 3Di All Contacts ($N = 99{,}028$) | 3Di Long-Range ($N = 71{,}617$) | `0p` Long-Range Top-1 | `0p` Long-Range $K = 4$ | $K = 4$ / 3Di |
| --- | --- | --- | --- | --- | --- |
| Clipped sequence separation | 56.26% | 64.67% | 98.19% | 95.35% | 1.474× |
| Log sequence separation | 61.04% | 65.87% | 98.55% | 95.03% | 1.443× |
| Self bend | 62.66% | 63.07% | 32.39% | 54.07% | 0.857× |
| $C_\alpha$–$C_\alpha$ distance | 11.34% | 8.72% | 97.77% | 92.79% | 10.641× |
| $u_1 \cdot u_4$ | 25.21% | 32.30% | 98.22% | 93.63% | 2.899× |
| $u_2 \cdot u_3$ | 24.55% | 31.44% | 98.43% | 93.62% | 2.977× |
| Partner bend | 29.85% | 31.20% | 98.07% | 94.49% | 3.028× |
| Strand orientation | 45.42% | 45.12% | 98.41% | 93.02% | 2.061× |
| Fractional contact span | 13.65% | 8.00% | 90.69% | 83.74% | 10.462× |
| Packing torque $\chi_1$ | 19.39% | 16.54% | 98.32% | 93.22% | 5.636× |
| Sheet-face hemisphere $\chi_2$ | 9.67% | 10.40% | 98.38% | 91.92% | 8.835× |
| $C_\alpha$-cone $i \to j$ | 38.21% | 36.09% | 51.49% | 59.55% | 1.650× |
| $C_\alpha$-cone $j \to i$ | 26.23% | 26.96% | 46.03% | 45.45% | 1.686× |

The readout uses 599 SCOPe40 domains and defines long-range as $|j - i| \geq 6$. Each regression uses the contact geometry of its respective representation. Four-neighbor aggregation retains 5.636–10.641× as much long-range sheet-face, packing-torque, contact-span, and distance variance as 3Di.

**(ii) Coordinate breathing (0.20 Å isotropic RMS on 999 SCOPe40 domains)**

Four-neighbor averaging reduces catastrophic flips from 11.200% to 0.165% under per-atom perturbation (68.08×) and from 11.270% to 0.180% under rigid-residue perturbation (62.56×); because `0p` reads $C_\alpha$ coordinates alone, these two rows represent independent 0.20 Å i.i.d. $C_\alpha$ noise draws (the $N, C$-dependent Foldseek virtual-center contrast is in Supplementary Table S1b(v)). In the illustrative Fig. 1a domain (`PDB 1EQ9`, chain A, residue Ile112), the four closest non-adjacent

| Perturbation | $K$ | Residues | Nearest-Partner Swaps | Median Cosine | 5th-Percentile Cosine | Flips ($\cos < 0.5$) | Fold Reduction |
|---|---|---|---|---|---|---|---|
| Per-atom | 1 | 159,857 | 14.453% | 0.9953 | -0.0539 | 11.200% | Reference |
| Per-atom | 4 | 159,857 | 14.453% | 0.9921 | 0.8630 | 0.165% | 68.08× |
| Rigid-residue | 1 | 159,857 | 14.568% | 0.9953 | -0.0562 | 11.270% | Reference |
| Rigid-residue | 4 | 159,857 | 14.568% | 0.9921 | 0.8642 | 0.180% | 62.56× |
| $C_\alpha$ only | 1 | 159,857 | 14.568% | 0.9953 | -0.0562 | 11.270% | Reference |
| $C_\alpha$ only | 4 | 159,857 | 14.568% | 0.9921 | 0.8642 | 0.180% | 62.56× |

reflected virtual-center partners are Asn49 (4.94 Å, 28.8% weight), Tyr83 (5.00 Å, 28.3%), Ile46 (5.65 Å, 22.8%), and Val118 (6.00 Å, 20.1%), illustrating a 0.06 Å closest-partner near-tie.

For these four long-range features, 3Di loses 83.5–92.0% of variance. The $K = 4$ retention ratios round to 5.6–10.6×.

**Supplementary Table S2 |** Matched-Shortlist Retrieval and Native 8-Bit Kernel Parity

| Benchmark | $w_{\mathrm{AA}}$ | 3D-Rescored SW | ROC5 | ROC1 | Maximum $\lvert\Delta\mathrm{ROC5}\rvert$ vs. FP32 |
|---|---|---|---|---|---|
| SCOPe40 q250 | 0.0 | FP32, full 2-iteration TM | 0.8635 / 0.6086 / 0.2148 | 0.8450 / 0.5505 / 0.1545 | Reference |
| SCOPe40 q250 | 0.0 | Int8, full 2-iteration TM | 0.8637 / 0.6088 / 0.2149 | 0.8441 / 0.5500 / 0.1546 | 0.000217 |
| SCOPe40 q250 | 0.0 | Int8, 1-iteration TM† | 0.8637 / 0.6088 / 0.2149 | 0.8441 / 0.5500 / 0.1546 | 0.000217 |
| SCOPe40 q250 | 1.4 | FP32, full 2-iteration TM | 0.8721 / 0.6158 / 0.2226 | 0.8584 / 0.5628 / 0.1630 | Reference |
| SCOPe40 q250 | 1.4 | Int8, full 2-iteration TM | 0.8722 / 0.6157 / 0.2229 | 0.8588 / 0.5619 / 0.1634 | 0.000346 |
| SCOPe40 q250 | 1.4 | Int8, 1-iteration TM† | 0.8722 / 0.6157 / 0.2229 | 0.8588 / 0.5619 / 0.1634 | 0.000346 |
| CATH S40 q1000 | 0.0 | FP32, full 2-iteration TM | 0.9874 / 0.6906 / 0.1581 | 0.9860 / 0.6612 / 0.1320 | Reference |
| CATH S40 q1000 | 0.0 | Int8, full 2-iteration TM | 0.9874 / 0.6907 / 0.1585 | 0.9860 / 0.6611 / 0.1332 | 0.000378 |
| CATH S40 q1000 | 0.0 | Int8, 1-iteration TM† | 0.9874 / 0.6907 / 0.1585 | 0.9860 / 0.6611 / 0.1332 | 0.000378 |
| CATH S40 q1000 | 1.4 | FP32, full 2-iteration TM | 0.9894 / 0.6959 / 0.1598 | 0.9880 / 0.6669 / 0.1331 | Reference |
| CATH S40 q1000 | 1.4 | Int8, full 2-iteration TM | 0.9896 / 0.6960 / 0.1598 | 0.9890 / 0.6671 / 0.1330 | 0.000200 |
| CATH S40 q1000 | 1.4 | Int8, 1-iteration TM† | 0.9896 / 0.6960 / 0.1598 | 0.9890 / 0.6671 / 0.1330 | 0.000200 |

ROC values are ordered Family / Superfamily / Fold for SCOPe40 and S35 / Homology / Topology for CATH S40. †The 1-iteration TM mode uses `--tm-fast1`. Compact packing and dequantized scoring are reported in Table S8e.

### 3 Supplementary Note 2: Per-Residue Alignment Quality Across Normalization Schemes and Aligner Modes

**Supplementary Tables S3a–S3c** report exhaustive pairwise Foldseek (100% aligned), polymer-null Gotoh SW, and LoL-align on HOMSTRAD ($n = 800$), MALIDUP ($n = 241$), and MALISAM ($n = 130$). In the prefiltered Foldseek runs, the 3Di 6-mer prefilter drops 25/800, 25/241, and 34/130 pairs, respectively. Paired LoL-align differences in exact $F_1$ use 10,000 cluster-bootstrap draws.

Aligned LDDT evaluates contacts among aligned $C_\alpha$ positions within 15 Å. Foldseek SW was run with direct `structurealign` on every reference pair for the paired comparisons and with `--exhaustive-search 1` for the reported aligned LDDT. $\mathrm{LDDT}_{\mathrm{fair}}$ uses the normalization from the paired alignment benchmark.

All arms use sequence weight 1.4 where applicable. The two LoL-align arms use the same `0p` shortlist. Stock Foldseek uses its native shortlist. ROC values are ordered Family / Superfamily / Fold on SCOPe40 and S35 / Homology / Topology on CATH S40.

#### **Supplementary Table S3a |** Per-Residue Alignment Benchmark on HOMSTRAD ($n = 800$)

##### (i) Gotoh SW alignments

| Alignment Method | $w_{\mathrm{AA}}$ | Exact $F_1$ | Precision / Recall | $\mathrm{Prec}_{\pm 4}$ / $\mathrm{Rec}_{\pm 4}$ | $\mathrm{LDDT}_{\mathrm{fair}}$ | Kabsch TM-score | Aligned LDDT |
|---|---|---|---|---|---|---|---|
| Foldseek 3Di SW (no prefilter, 800/800) | 0.0 | 0.8240 | 0.8317 / 0.8170 | 0.9437 / 0.9258 | 0.7044 | 0.7290 | 0.7537 |
| Polymer-null `0p` Gotoh SW | 0.0 | 0.8704 (+4.65 [+3.92, +5.40] pp vs. exhaustive Foldseek) | 0.8892 / 0.8530 | 0.9597 / 0.9191 | 0.7141 | 0.7527 | 0.7833 |
| Foldseek 3Di+AA SW (no prefilter, 800/800) | 1.4 | 0.8676 | 0.8794 / 0.8570 | 0.9530 / 0.9269 | 0.7134 | 0.7440 | 0.7703 |
| Polymer-null `0p` Gotoh SW | 1.4 | 0.8810 (+1.34 [+0.82, +1.87] pp vs. exhaustive Foldseek) | 0.9003 / 0.8633 | 0.9622 / 0.9213 | 0.7165 | 0.7557 | 0.7862 |

##### (ii) LoL-align alignments

| Alignment Method | $w_{\mathrm{AA}}$ | Exact $F_1$ | $\mathrm{Prec}_{\pm 4}$ | Fixed-Query $\mathrm{Prec}_{\pm 4}$ | $\mathrm{LDDT}_{\mathrm{fair}}$ | Aligned LDDT | Kabsch TM-score | Paired $\Delta F_1$ vs. Stock 3Di + LoL-align (pp) [95% CI] |
|---|---|---|---|---|---|---|---|---|
| Stock 3Di + LoL-align | n/a | 0.9116 | 0.9941 | 0.9722 | 0.7473 | 0.8044 | 0.8023 | Reference |
| `0p` + LoL-align | 0.0 | 0.9107 | 0.9919 | 0.9712 | 0.7461 | 0.8040 | 0.8005 | -0.09 [-0.43, +0.18] |
| `0p` + LoL-align | 1.4 | 0.9114 | 0.9925 | 0.9724 | 0.7460 | 0.8041 | 0.8014 | -0.02 [-0.41, +0.34] |

#### **Supplementary Table S3b |** Per-Residue Alignment Benchmark on MALIDUP ($n = 241$)

##### (i) Gotoh SW alignments

| Alignment Method | $w_{\mathrm{AA}}$ | Exact $F_1$ | Precision / Recall | $\mathrm{Prec}_{\pm 4}$ / $\mathrm{Rec}_{\pm 4}$ | $\mathrm{LDDT}_{\mathrm{fair}}$ | Kabsch TM-score | Aligned LDDT |
|---|---|---|---|---|---|---|---|
| Foldseek 3Di SW (no prefilter, 241/241) | 0.0 | 0.5919 | 0.6114 / 0.5768 | 0.8435 / 0.7931 | 0.5221 | 0.4335 | 0.6020 |
| Polymer-null `0p` Gotoh SW | 0.0 | 0.6675 (+7.56 [+5.64, +9.51] pp vs. exhaustive Foldseek) | 0.7020 / 0.6390 | 0.8851 / 0.8032 | 0.5303 | 0.4800 | 0.6428 |
| Foldseek 3Di+AA SW (no prefilter, 241/241) | 1.4 | 0.6190 | 0.6644 / 0.5897 | 0.8659 / 0.7625 | 0.5071 | 0.4437 | 0.6300 |
| Polymer-null `0p` Gotoh SW | 1.4 | 0.6729 (+5.39 [+3.61, +7.17] pp vs. exhaustive Foldseek) | 0.7108 / 0.6416 | 0.8909 / 0.7995 | 0.5281 | 0.4817 | 0.6461 |

##### (ii) LoL-align alignments

| Alignment Method | $w_{\mathrm{AA}}$ | Exact $F_1$ | $\mathrm{Prec}_{\pm 4}$ | Fixed-Query $\mathrm{Prec}_{\pm 4}$ | $\mathrm{LDDT}_{\mathrm{fair}}$ | Aligned LDDT | Kabsch TM-score | Paired $\Delta F_1$ vs. Stock 3Di + LoL-align (pp) [95% CI] |
|---|---|---|---|---|---|---|---|---|
| Stock 3Di + LoL-align | n/a | 0.7714 | 0.9728 | 0.9334 | 0.5906 | 0.7267 | 0.5868 | Reference |
| `0p` + LoL-align | 0.0 | 0.7932 | 0.9873 | 0.9547 | 0.5973 | 0.7230 | 0.5951 | +2.18 [+0.05, +4.41] |
| `0p` + LoL-align | 1.4 | 0.7956 | 0.9871 | 0.9541 | 0.5977 | 0.7228 | 0.5927 | +2.42 [+0.48, +4.52] |

#### **Supplementary Table S3c |** Per-Residue Alignment Benchmark on MALISAM ($n = 130$)

##### (i) Gotoh SW alignments

| Alignment Method | $w_{\mathrm{AA}}$ | Exact $F_1$ | Precision / Recall | $\mathrm{Prec}_{\pm 4}$ / $\mathrm{Rec}_{\pm 4}$ | $\mathrm{LDDT}_{\mathrm{fair}}$ | Kabsch TM-score | Aligned LDDT |
|---|---|---|---|---|---|---|---|
| Foldseek 3Di SW (no prefilter, 130/130) | 0.0 | 0.3136 | 0.3249 / 0.3054 | 0.6844 / 0.6475 | 0.4014 | 0.2418 | 0.4747 |
| Polymer-null `0p` Gotoh SW | 0.0 | 0.4286 (+11.50 [+7.62, +15.34] pp vs. exhaustive Foldseek) | 0.4555 / 0.4071 | 0.7929 / 0.7069 | 0.3979 | 0.2946 | 0.5036 |
| Foldseek 3Di+AA SW (no prefilter, 130/130) | 1.4 | 0.2871 | 0.3253 / 0.2645 | 0.6826 / 0.5502 | 0.3523 | 0.2226 | 0.5053 |
| Polymer-null `0p` Gotoh SW | 1.4 | 0.434508 (+14.74 [+11.00, +18.43] pp vs. exhaustive Foldseek) | 0.4665 / 0.4090 | 0.7952 / 0.6943 | 0.3944 | 0.2950 | 0.5102 |

##### (ii) LoL-align alignments

| Alignment Method | $w_{\mathrm{AA}}$ | Exact $F_1$ | $\mathrm{Prec}_{\pm 4}$ | Fixed-Query $\mathrm{Prec}_{\pm 4}$ | $\mathrm{LDDT}_{\mathrm{fair}}$ | Aligned LDDT | Kabsch TM-score | Paired $\Delta F_1$ vs. Stock 3Di + LoL-align (pp) [95% CI] |
|---|---|---|---|---|---|---|---|---|
| Stock 3Di + LoL-align | n/a | 0.5269 | 0.9198 | 0.8370 | 0.5116 | 0.6589 | 0.4517 | Reference |
| `0p` + LoL-align | 0.0 | 0.5687 | 0.9655 | 0.8952 | 0.5265 | 0.6658 | 0.4802 | +4.18 [-1.93, +10.18] |
| `0p` + LoL-align | 1.4 | 0.5563 | 0.9631 | 0.8995 | 0.5253 | 0.6615 | 0.4762 | +2.94 [-2.57, +8.74] |

#### **Supplementary Table S3d |** Matched-Shortlist LoL-align Retrieval on SCOPe40 and CATH S40

| Benchmark | Aligner | `md` | ROC5 | ROC1 | Paired `0p` ROC5 Gain (pp) [95% CI] | Paired `0p` ROC1 Gain (pp) [95% CI] |
|---|---|---|---|---|---|---|
| SCOPe40 q250 | `0p` + LoL-align | 0 | 0.8759 / 0.6332 / 0.2419 | 0.8595 / 0.5835 / 0.1910 | n/a | n/a |
| SCOPe40 q250 | Stock 3Di + LoL-align | 0 | 0.8741 / 0.6301 / 0.2417 | 0.8548 / 0.5864 / 0.1915 | +0.18 [-0.47, +0.92] / +0.31 [-1.17, +2.11] / +0.02 [-1.55, +1.66] | +0.47 [-0.59, +1.84] / -0.29 [-2.06, +1.74] / -0.05 [-1.85, +1.84] |
| SCOPe40 q250 | Stock Foldseek 3Di+AA | n/a | 0.8700 / 0.5724 / 0.1612 | 0.8507 / 0.5173 / 0.1151 | +0.59 [-2.53, +3.71] / +6.08 [+2.45, +9.74] / +8.08 [+4.63, +11.48] | +0.88 [-2.13, +3.78] / +6.62 [+2.88, +10.37] / +7.59 [+3.73, +11.81] |
| CATH S40 q1000 | `0p` + LoL-align | 1 | 0.9896 / 0.6981 / 0.1811 | 0.9870 / 0.6719 / 0.1576 | n/a | n/a |
| CATH S40 q1000 | Stock 3Di + LoL-align | 1 | 0.9892 / 0.6892 / 0.1816 | 0.9860 / 0.6609 / 0.1612 | +0.04 [-0.09, +0.21] / +0.89 [+0.51, +1.39] / -0.05 [-0.63, +0.51] | +0.10 [-0.18, +0.55] / +1.10 [+0.62, +1.71] / -0.36 [-1.14, +0.26] |
| CATH S40 q1000 | Stock Foldseek 3Di+AA | n/a | 0.9904 / 0.6512 / 0.1196 | 0.9880 / 0.6127 / 0.0983 | -0.08 [-0.70, +0.74] / +4.69 [+1.61, +9.58] / +6.15 [+1.72, +13.82] | -0.10 [-0.83, +0.84] / +5.92 [+2.70, +10.91] / +5.92 [+1.54, +13.40] |

### 4 Supplementary Note 3: Conformal Risk Control, Simplified Venn–Abers Calibration, and Lookup Tables

#### 4.1 Shortlist Positive Prevalence $\pi$ and Brier Skill Score (`BSS`)

By the Murphy decomposition, $\text{Brier} = \frac{1}{N}\sum_{n=1}^{N}(p_n - y_n)^2 = \text{reliability} - \text{resolution} + \text{uncertainty}$, where uncertainty is the constant-forecast variance $\text{Brier}_{\text{ref}} \approx \pi(1-\pi)$ and $\pi = \mathbb{P}(y = 1 \mid \text{shortlist})$.

**Brier Skill Score (`BSS`)**,

$$\text{BSS} = 1 - \frac{\text{Brier}}{\text{Brier}_{\text{ref}}}, \qquad \text{Brier}_{\text{ref}} = \mathbb{E}_{\text{splits}}\left[\frac{1}{|\mathcal{T}|}\sum_{n\in\mathcal{T}}(\hat{\pi}_{\text{cal}} - y_n)^2\right],$$

normalizes out prevalence variance to evaluate combined calibration and resolution (Supplementary Table S4a). A positive Brier skill score means that the calibrated probabilities improve on the constant prevalence forecast.

#### 4.2 Two-Stage Conformal Risk Control and Quantization Parity

Supplementary Table S4c reports fold-cluster conformal certification and held-out risk for the shortlist and sequential two-stage gates. Table S4b reports precomputed 276-knot Venn–Abers score cutoffs for 3D-rescored SW (evaluated in $< 0.005$ ms/query via binary-search table lookup). Table S3d gives retrieval metrics for LoL-align.

**Supplementary Table S4a |** Simplified Venn–Abers Calibration Across 20 Fold-Disjoint 50/50 Splits

| Benchmark | Hierarchy Level | $w_{\text{AA}}$ | Shortlist $\pi$ (Reference Brier) | ECE ± SD | Brier | BSS | Mean $\lvert p_{\text{hi}} - p_{\text{lo}}\rvert$ |
| --- | --- | --- | --- | --- | --- | --- | --- |
| SCOPe40 q999 | Family | 0.0 | 0.01143 (0.01105) | 0.00513 ± 0.00238 | 0.00807 | 0.2698 | 0.00100 |
| SCOPe40 q999 | Superfamily | 0.0 | 0.03977 (0.03881) | 0.01457 ± 0.00730 | 0.02428 | 0.3743 | 0.00154 |
| SCOPe40 q999 | Fold | 0.0 | 0.11101 (0.09842) | 0.02054 ± 0.00907 | 0.04284 | 0.5647 | 0.00189 |
| SCOPe40 q999 | Family | 1.4 | 0.01143 (0.01105) | 0.00474 ± 0.00221 | 0.00771 | 0.3023 | 0.00104 |
| SCOPe40 q999 | Superfamily | 1.4 | 0.03977 (0.03881) | 0.01346 ± 0.00705 | 0.02328 | 0.4001 | 0.00160 |
| SCOPe40 q999 | Fold | 1.4 | 0.11101 (0.09842) | 0.02006 ± 0.00951 | 0.04248 | 0.5684 | 0.00185 |
| CATH S40 q1000 | S35 | 0.0 | 0.00105 (0.00105) | 0.00083 ± 0.00089 | 0.00101 | 0.0303 | 0.00059 |
| CATH S40 q1000 | Homology | 0.0 | 0.07536 (0.06695) | 0.02108 ± 0.00941 | 0.03298 | 0.5074 | 0.00162 |
| CATH S40 q1000 | Topology | 0.0 | 0.25586 (0.19040) | 0.09689 ± 0.02636 | 0.09069 | 0.5237 | 0.00208 |
| CATH S40 q1000 | S35 | 1.4 | 0.00105 (0.00105) | 0.00077 ± 0.00084 | 0.00100 | 0.0476 | 0.00055 |
| CATH S40 q1000 | Homology | 1.4 | 0.07536 (0.06695) | 0.01903 ± 0.00828 | 0.03140 | 0.5310 | 0.00173 |
| CATH S40 q1000 | Topology | 1.4 | 0.25586 (0.19040) | 0.09703 ± 0.02565 | 0.08956 | 0.5296 | 0.00207 |
| SCOPe40 (Stock Foldseek `bits`) | Family | 1.4 | 0.01142 (0.01129) | 0.0040 ± 0.0018 | 0.00742 | 0.3276 | 0.00085 |
| SCOPe40 (Stock Foldseek `bits`) | Superfamily | 1.4 | 0.03879 (0.03729) | 0.0122 ± 0.0064 | 0.02157 | 0.4318 | 0.00111 |
| SCOPe40 (Stock Foldseek `bits`) | Fold | 1.4 | 0.09566 (0.08651) | 0.0180 ± 0.0068 | 0.04072 | 0.5255 | 0.00115 |
| SCOPe40 (Stock Foldseek $-\log_{10}(E)$) | Family | 1.4 | 0.01142 (0.01129) | 0.0057 ± 0.0026 | 0.00862 | 0.2192 | 0.00100 |
| SCOPe40 (Stock Foldseek $-\log_{10}(E)$) | Superfamily | 1.4 | 0.03879 (0.03729) | 0.0166 ± 0.0072 | 0.02561 | 0.3254 | 0.00153 |
| SCOPe40 (Stock Foldseek $-\log_{10}(E)$) | Fold | 1.4 | 0.09566 (0.08651) | 0.0221 ± 0.0077 | 0.04916 | 0.4273 | 0.00177 |
| CATH S40 (Stock Foldseek `bits`) | S35 | 1.4 | 0.00105 (0.00105) | 0.0008 ± 0.0008 | 0.00095 | 0.0873 | 0.00056 |
| CATH S40 (Stock Foldseek `bits`) | Homology | 1.4 | 0.07434 (0.06881) | 0.0137 ± 0.0058 | 0.02719 | 0.5804 | 0.00131 |
| CATH S40 (Stock Foldseek `bits`) | Topology | 1.4 | 0.22652 (0.17521) | 0.1004 ± 0.0232 | 0.09220 | 0.4667 | 0.00121 |
| CATH S40 (Stock Foldseek $-\log_{10}(E)$) | S35 | 1.4 | 0.00105 (0.00105) | 0.0009 ± 0.0011 | 0.00100 | 0.0403 | 0.00063 |
| CATH S40 (Stock Foldseek $-\log_{10}(E)$) | Homology | 1.4 | 0.07434 (0.06881) | 0.0170 ± 0.0081 | 0.03154 | 0.5131 | 0.00169 |
| CATH S40 (Stock Foldseek $-\log_{10}(E)$) | Topology | 1.4 | 0.22652 (0.17521) | 0.1009 ± 0.0261 | 0.09890 | 0.4280 | 0.00187 |

The +sequence ECE rounds to 0.0047 / 0.0135 / 0.0201 on SCOPe40 and 0.0008 / 0.0190 / 0.0970 on CATH S40. Fig. 5b shows the pooled observed positive fraction with error bars of $\pm 1.96$ standard errors.

**Held-out high-probability bins for SCOPe40 Superfamily ($w_{\text{AA}} = 1.4$, Fig. 5b)**

Across these bins, mean predicted probabilities were 0.771–0.903 versus observed positive fractions of 0.577–0.766. The bin means and counts pool held-out pair observations across all 20 splits.

| Predicted Probability Bin | Held-Out Pair Observations | Mean Predicted Probability | Observed Positive Fraction |
|---|---|---|---|
| [0.733, 0.800) | 27,005 | 0.771 | 0.577 |
| [0.800, 0.867) | 32,092 | 0.834 | 0.646 |
| [0.867, 0.933) | 55,249 | 0.903 | 0.766 |

**Supplementary Table S4b |** Precomputed 276-Knot Venn–Abers Score-to-Probability Cutoffs Across SCOPe40 and CATH S40

| Benchmark | $w_{\mathrm{AA}}$ | Probability Threshold | Family / S35 Cutoff | Superfamily / H Cutoff | Fold / T Cutoff |
|---|---|---|---|---|---|
| SCOPe40 | 0.0 | 0.10 | ≥ 549.545 [0.098, 0.100] | ≥ 266.001 [0.097, 0.100] | ≥ 157.285 [0.098, 0.100] |
| SCOPe40 | 0.0 | 0.25 | ≥ 785.821 [0.247, 0.251] | ≥ 458.259 [0.247, 0.251] | ≥ 200.353 [0.246, 0.251] |
| SCOPe40 | 0.0 | 0.50 | ≥ 1242.788 [0.489, 0.511] | ≥ 635.581 [0.496, 0.504] | ≥ 265.830 [0.498, 0.502] |
| SCOPe40 | 0.0 | 0.75 | ≥ 3882.837 [0.745, 0.776] | ≥ 951.751 [0.747, 0.759] | ≥ 359.510 [0.749, 0.752] |
| SCOPe40 | 0.0 | 0.90 | ≥ 5990.638 [0.896, 0.952] | ≥ 1410.809 [0.898, 0.914] | ≥ 466.067 [0.900, 0.902] |
| SCOPe40 | 0.0 | 0.95 | n/a | ≥ 2102.702 [0.949, 0.969] | ≥ 649.332 [0.950, 0.952] |
| SCOPe40 | 1.4 | 0.10 | ≥ 556.176 [0.098, 0.100] | ≥ 265.682 [0.097, 0.100] | ≥ 141.710 [0.095, 0.101] |
| SCOPe40 | 1.4 | 0.25 | ≥ 748.312 [0.246, 0.251] | ≥ 449.623 [0.248, 0.251] | ≥ 192.456 [0.248, 0.251] |
| SCOPe40 | 1.4 | 0.50 | ≥ 1025.514 [0.485, 0.515] | ≥ 631.269 [0.497, 0.503] | ≥ 257.878 [0.499, 0.501] |
| SCOPe40 | 1.4 | 0.75 | ≥ 4392.793 [0.736, 0.796] | ≥ 946.024 [0.741, 0.776] | ≥ 351.994 [0.749, 0.752] |
| SCOPe40 | 1.4 | 0.90 | n/a | ≥ 1443.029 [0.897, 0.923] | ≥ 492.178 [0.896, 0.931] |
| SCOPe40 | 1.4 | 0.95 | n/a | ≥ 1642.084 [0.948, 0.988] | ≥ 634.578 [0.950, 0.958] |
| CATH S40 | 0.0 | 0.10 | ≥ 3247.359 [0.088, 0.101] | ≥ 269.890 [0.098, 0.100] | ≥ 90.944 [0.098, 0.100] |
| CATH S40 | 0.0 | 0.25 | ≥ 4487.931 [0.200, 0.269] | ≥ 384.331 [0.248, 0.251] | ≥ 154.679 [0.249, 0.250] |
| CATH S40 | 0.0 | 0.50 | ≥ 6888.410 [0.418, 0.594] | ≥ 586.396 [0.498, 0.502] | ≥ 210.517 [0.499, 0.501] |
| CATH S40 | 0.0 | 0.75 | n/a | ≥ 806.116 [0.748, 0.755] | ≥ 289.782 [0.748, 0.756] |
| CATH S40 | 0.0 | 0.90 | n/a | ≥ 1013.947 [0.899, 0.909] | ≥ 381.573 [0.900, 0.901] |
| CATH S40 | 0.0 | 0.95 | n/a | ≥ 1203.011 [0.950, 0.956] | ≥ 561.365 [0.950, 0.952] |
| CATH S40 | 1.4 | 0.10 | ≥ 3445.830 [0.078, 0.102] | ≥ 265.926 [0.099, 0.100] | ≥ 80.676 [0.099, 0.100] |
| CATH S40 | 1.4 | 0.25 | ≥ 4412.401 [0.161, 0.280] | ≥ 368.753 [0.247, 0.251] | ≥ 131.550 [0.249, 0.250] |
| CATH S40 | 1.4 | 0.50 | ≥ 6491.307 [0.340, 0.661] | ≥ 573.374 [0.496, 0.504] | ≥ 196.491 [0.498, 0.502] |
| CATH S40 | 1.4 | 0.75 | n/a | ≥ 812.869 [0.748, 0.756] | ≥ 278.753 [0.749, 0.753] |
| CATH S40 | 1.4 | 0.90 | n/a | ≥ 970.766 [0.900, 0.904] | ≥ 385.801 [0.900, 0.903] |
| CATH S40 | 1.4 | 0.95 | n/a | ≥ 1044.994 [0.950, 0.959] | ≥ 575.217 [0.950, 0.952] |

**Supplementary Table S4c |** Unclipped Stage-1 and Sequential Two-Stage Conformal Risk Control

| Benchmark & Regime (`K_MIN = 0, K_MAX = ∞`) | Pipeline / Precision | Target Risk | Certified (`C1 / C2`) | Held-Out Fold-Cluster Risk | Held-Out Query Risk | Mean Set Size $K_q$ |
|---|---|---|---|---|---|---|
| **SCOPe40 (`C1` Stage-1 FNR)** | Foldseek 3Di $k$-mer | Fold ($\alpha = 0.10/0.20$) | **0%** / n/a | Uncertified (1.0× DB) | Uncertified | 11,201 (1.0×) |
| **SCOPe40 (`C1` Stage-1 FNR)** | Foldseek 3Di $k$-mer | SFam ($\alpha = 0.10$) | **0%** / n/a | Uncertified (1.0× DB) | Uncertified | 11,201 (1.0×) |
| **SCOPe40 (`C1` Stage-1 FNR)** | Foldseek 3Di $k$-mer | SFam ($\alpha = 0.20$) | **70% (7/10)** / n/a | 0.140* | 0.165* | 3,816* (65.9% elim., 2.9×) |
| **SCOPe40 (`C1` Stage-1 FNR unclipped)** | **`Op` pure PN 512D** | Fold ($\alpha = 0.10$) | **100% (20/20)** / n/a | 0.097 | 0.116 | 3,381 (69.8% elim., 3.32×) |
| **SCOPe40 (`C1` Stage-1 FNR clipped[32,4096])** | **`Op` pure PN 512D** | Fold ($\alpha = 0.10$) | **100% (20/20)** / n/a | 0.097 | 0.124 | 2,894 (74.2% elim., 3.87×) |
| **SCOPe40 (`C1` Stage-1 FNR unclipped)** | **`Op` pure PN 512D** | Fold ($\alpha = 0.20$) | **100% (20/20)** / n/a | 0.193 | 0.256 | 1,404 (87.5% elim., 7.98×) |
| **SCOPe40 (`C1` Stage-1 FNR clipped[32,4096])** | **`Op` pure PN 512D** | Fold ($\alpha = 0.20$) | **100% (20/20)** / n/a | 0.195 | 0.273 | 1,183 (89.4% elim., 9.48×) |
| **SCOPe40 (`C1` Stage-1 FNR unclipped)** | **`Op` pure PN 512D** | Superfamily ($\alpha = 0.10$) | **100% (20/20)** / n/a | 0.096 | 0.103 | 2,800 (75.0% elim., 4.00×) |
| **SCOPe40 (`C1` Stage-1 FNR clipped[32,4096])** | **`Op` pure PN 512D** | Superfamily ($\alpha = 0.10$) | **100% (20/20)** / n/a | 0.096 | 0.109 | 2,420 (78.4% elim., 4.63×) |
| **SCOPe40 (`C1` Stage-1 FNR unclipped)** | **`Op` pure PN 512D** | Superfamily ($\alpha = 0.20$) | **100% (20/20)** / n/a | 0.194 | 0.234 | 1,012 (91.0% elim., 11.08×) |
| **SCOPe40 (`C1` Stage-1 FNR clipped[32,4096])** | **`Op` pure PN 512D** | Superfamily ($\alpha = 0.20$) | **100% (20/20)** / n/a | 0.194 | 0.247 | 803 (92.8% elim., 13.96×) |
| **CATH S40 (`C1` Stage-1 FNR)** | Foldseek 3Di $k$-mer | Topology ($\alpha = 0.10/0.20$) | **0%** / n/a | Uncertified (1.0× DB) | Uncertified | 30,743 (1.0×) |
| **CATH S40 (`C1` Stage-1 FNR)** | Foldseek 3Di $k$-mer | Homology ($\alpha = 0.10$) | **0%** / n/a | Uncertified (1.0× DB) | Uncertified | 30,743 (1.0×) |
| **CATH S40 (`C1` Stage-1 FNR)** | Foldseek 3Di $k$-mer | Homology ($\alpha = 0.20$) | **100% (10/10)** / n/a | 0.186 | 0.322 | 376 (98.8% elim., 81.7×) |
| **CATH S40 (`C1` Stage-1 FNR unclipped)** | **`Op` pure PN 512D** | Topology ($\alpha = 0.10$) | **100% (20/20)** / n/a | 0.104 | 0.116 | 9,780 (68.2% elim., 3.14×) |
| **CATH S40 (`C1` Stage-1 FNR clipped[32,4096])** | **`Op` pure PN 512D** | Topology ($\alpha = 0.10$) | **0% (0/20)** / n/a | 0.138 | 0.243 | 4,096 (86.7% elim., 7.51×) |
| **CATH S40 (`C1` Stage-1 FNR unclipped)** | **`Op` pure PN 512D** | Topology ($\alpha = 0.20$) | **100% (20/20)** / n/a | 0.211 | 0.289 | 4,107 (86.6% elim., 7.49×) |
| **CATH S40 (`C1` Stage-1 FNR clipped[32,4096])** | **`Op` pure PN 512D** | Topology ($\alpha = 0.20$) | **100% (20/20)** / n/a | 0.208 | 0.310 | 3,138 (89.8% elim., 9.80×) |
| **CATH S40 (`C1` Stage-1 FNR unclipped)** | **`Op` pure PN 512D** | Homology ($\alpha = 0.10$) | **100% (20/20)** / n/a | 0.101 | 0.129 | 4,017 (86.9% elim., 7.65×) |
| **CATH S40 (`C1` Stage-1 FNR clipped[32,4096])** | **`Op` pure PN 512D** | Homology ($\alpha = 0.10$) | **100% (20/20)** / n/a | 0.099 | 0.139 | 3,016 (90.2% elim., 10.19×) |
| **CATH S40 (`C1` Stage-1 FNR unclipped)** | **`Op` pure PN 512D** | Homology ($\alpha = 0.20$) | **100% (20/20)** / n/a | 0.205 | 0.281 | 1,001 (96.7% elim., 30.71×) |
| **CATH S40 (`C1` Stage-1 FNR clipped[32,4096])** | **`Op` pure PN 512D** | Homology ($\alpha = 0.20$) | **100% (20/20)** / n/a | 0.204 | 0.299 | 749 (97.6% elim., 41.05×) |

*Averaged over all splits (counting uncertified Foldseek splits as full DB, $K_q = 11{,}201$, FNR = 0). Across the unclipped `fp32` Stage-1 settings at $\alpha \in \{0.10, 0.20\}$ (Fig. 5a, 20 splits), `0p` eliminates **68.2%–96.7%** of the gallery ($3.14\times$–$30.71\times$).

**Sequential two-stage gate with** $\text{clip}(K_q, 32, 4096)$ **at Stage 1**

| Benchmark | $w_{\text{AA}}$ | Stage-1 Target | Stage-2 Target | C1 Certified | C2 Certified | Held-Out Cluster Risk | Held-Out Query Risk | Mean Final Set Size |
|---|---|---|---|---|---|---|---|---|
| SCOPe40 q999 | 0.0 | C1Fold@0.10:clip32_4096 | Fold@0.10 FNR | 30% | 65% | 0.0537 | 0.0628 | 5727.55 |
| SCOPe40 q999 | 0.0 | C1Fold@0.10:clip32_4096 | Fold@0.20 FNR | 30% | 100% | 0.1826 | 0.1922 | 630.54 |
| SCOPe40 q999 | 0.0 | C1Fold@0.10:clip32_4096 | Superfamily@0.10 FNR | 30% | 95% | 0.0629 | 0.0701 | 1620.18 |
| SCOPe40 q999 | 0.0 | C1Fold@0.10:clip32_4096 | Superfamily@0.20 FNR | 30% | 100% | 0.1534 | 0.1845 | 179.09 |
| SCOPe40 q999 | 0.0 | C1Fold@0.10:clip32_4096 | Fold@0.05 FDR | 30% | n/a | 0.0150 | 0.0035 | 8.49 |
| SCOPe40 q999 | 0.0 | C1Fold@0.10:clip32_4096 | Fold@0.10 FDR | 30% | n/a | 0.0594 | 0.0252 | 29.08 |
| SCOPe40 q999 | 0.0 | C1Fold@0.10:clip32_4096 | Fold@0.20 FDR | 30% | n/a | 0.1449 | 0.0827 | 66.73 |
| SCOPe40 q999 | 1.4 | C1Fold@0.10:clip32_4096 | Fold@0.10 FNR | 30% | 65% | 0.0537 | 0.0628 | 5699.03 |
| SCOPe40 q999 | 1.4 | C1Fold@0.10:clip32_4096 | Fold@0.20 FNR | 30% | 100% | 0.1807 | 0.1919 | 598.81 |
| SCOPe40 q999 | 1.4 | C1Fold@0.10:clip32_4096 | Superfamily@0.10 FNR | 30% | 95% | 0.0628 | 0.0696 | 1512.08 |
| SCOPe40 q999 | 1.4 | C1Fold@0.10:clip32_4096 | Superfamily@0.20 FNR | 30% | 100% | 0.1507 | 0.1837 | 168.41 |
| SCOPe40 q999 | 1.4 | C1Fold@0.10:clip32_4096 | Fold@0.05 FDR | 30% | n/a | 0.0160 | 0.0038 | 9.18 |
| SCOPe40 q999 | 1.4 | C1Fold@0.10:clip32_4096 | Fold@0.10 FDR | 30% | n/a | 0.0585 | 0.0258 | 30.62 |
| SCOPe40 q999 | 1.4 | C1Fold@0.10:clip32_4096 | Fold@0.20 FDR | 30% | n/a | 0.1428 | 0.0821 | 66.35 |
| SCOPe40 q999 | 0.0 | C1Fold@0.20:clip32_4096 | Fold@0.10 FNR | 100% | 0% | 0.0000 | 0.0000 | 11210.00 |
| SCOPe40 q999 | 0.0 | C1Fold@0.20:clip32_4096 | Fold@0.20 FNR | 100% | 70% | 0.1433 | 0.1497 | 3917.00 |
| SCOPe40 q999 | 0.0 | C1Fold@0.20:clip32_4096 | Superfamily@0.10 FNR | 100% | 35% | 0.0334 | 0.0379 | 7570.21 |
| SCOPe40 q999 | 0.0 | C1Fold@0.20:clip32_4096 | Superfamily@0.20 FNR | 100% | 90% | 0.1464 | 0.1764 | 1344.49 |
| SCOPe40 q999 | 0.0 | C1Fold@0.20:clip32_4096 | Fold@0.05 FDR | 100% | n/a | 0.0154 | 0.0036 | 8.60 |
| SCOPe40 q999 | 0.0 | C1Fold@0.20:clip32_4096 | Fold@0.10 FDR | 100% | n/a | 0.0595 | 0.0256 | 29.44 |
| SCOPe40 q999 | 0.0 | C1Fold@0.20:clip32_4096 | Fold@0.20 FDR | 100% | n/a | 0.1475 | 0.0859 | 67.95 |
| SCOPe40 q999 | 1.4 | C1Fold@0.20:clip32_4096 | Fold@0.10 FNR | 100% | 0% | 0.0000 | 0.0000 | 11210.00 |
| SCOPe40 q999 | 1.4 | C1Fold@0.20:clip32_4096 | Fold@0.20 FNR | 100% | 70% | 0.1427 | 0.1494 | 3908.12 |
| SCOPe40 q999 | 1.4 | C1Fold@0.20:clip32_4096 | Superfamily@0.10 FNR | 100% | 35% | 0.0333 | 0.0381 | 7540.46 |
| SCOPe40 q999 | 1.4 | C1Fold@0.20:clip32_4096 | Superfamily@0.20 FNR | 100% | 90% | 0.1466 | 0.1786 | 1320.64 |
| SCOPe40 q999 | 1.4 | C1Fold@0.20:clip32_4096 | Fold@0.05 FDR | 100% | n/a | 0.0160 | 0.0037 | 9.29 |
| SCOPe40 q999 | 1.4 | C1Fold@0.20:clip32_4096 | Fold@0.10 FDR | 100% | n/a | 0.0598 | 0.0269 | 31.10 |
| SCOPe40 q999 | 1.4 | C1Fold@0.20:clip32_4096 | Fold@0.20 FDR | 100% | n/a | 0.1451 | 0.0846 | 67.07 |
| CATH S40 q1000 | 0.0 | C1Topology@0.10:clip32_4096 | Topology@0.10 FNR | 5% | 0% | 0.0000 | 0.0000 | 30743.00 |
| CATH S40 q1000 | 0.0 | C1Topology@0.10:clip32_4096 | Topology@0.20 FNR | 5% | 100% | 0.1972 | 0.3340 | 1215.99 |
| CATH S40 q1000 | 0.0 | C1Topology@0.10:clip32_4096 | Homology@0.10 FNR | 5% | 100% | 0.0890 | 0.1386 | 691.57 |
| CATH S40 q1000 | 0.0 | C1Topology@0.10:clip32_4096 | Homology@0.20 FNR | 5% | 100% | 0.1881 | 0.2845 | 101.36 |
| CATH S40 q1000 | 0.0 | C1Topology@0.10:clip32_4096 | Topology@0.05 FDR | 5% | n/a | 0.0278 | 0.0188 | 42.67 |
| CATH S40 q1000 | 0.0 | C1Topology@0.10:clip32_4096 | Topology@0.10 FDR | 5% | n/a | 0.0901 | 0.0517 | 87.58 |
| CATH S40 q1000 | 0.0 | C1Topology@0.10:clip32_4096 | Topology@0.20 FDR | 5% | n/a | 0.1761 | 0.1068 | 148.33 |
| CATH S40 q1000 | 1.4 | C1Topology@0.10:clip32_4096 | Topology@0.10 FNR | 5% | 0% | 0.0000 | 0.0000 | 30743.00 |
| CATH S40 q1000 | 1.4 | C1Topology@0.10:clip32_4096 | Topology@0.20 FNR | 5% | 100% | 0.1971 | 0.3371 | 1139.91 |
| CATH S40 q1000 | 1.4 | C1Topology@0.10:clip32_4096 | Homology@0.10 FNR | 5% | 100% | 0.0899 | 0.1435 | 565.57 |
| CATH S40 q1000 | 1.4 | C1Topology@0.10:clip32_4096 | Homology@0.20 FNR | 5% | 100% | 0.1905 | 0.2938 | 87.76 |
| CATH S40 q1000 | 1.4 | C1Topology@0.10:clip32_4096 | Topology@0.05 FDR | 5% | n/a | 0.0278 | 0.0186 | 40.65 |
| CATH S40 q1000 | 1.4 | C1Topology@0.10:clip32_4096 | Topology@0.10 FDR | 5% | n/a | 0.0866 | 0.0502 | 85.52 |
| CATH S40 q1000 | 1.4 | C1Topology@0.10:clip32_4096 | Topology@0.20 FDR | 5% | n/a | 0.1772 | 0.1064 | 148.98 |
| CATH S40 q1000 | 0.0 | C1Topology@0.20:clip32_4096 | Topology@0.10 FNR | 100% | 0% | 0.0000 | 0.0000 | 30743.00 |
| CATH S40 q1000 | 0.0 | C1Topology@0.20:clip32_4096 | Topology@0.20 FNR | 100% | 65% | 0.1312 | 0.2066 | 11960.51 |
| CATH S40 q1000 | 0.0 | C1Topology@0.20:clip32_4096 | Homology@0.10 FNR | 100% | 45% | 0.0410 | 0.0561 | 17373.48 |
| CATH S40 q1000 | 0.0 | C1Topology@0.20:clip32_4096 | Homology@0.20 FNR | 100% | 100% | 0.1906 | 0.2820 | 117.94 |
| CATH S40 q1000 | 0.0 | C1Topology@0.20:clip32_4096 | Topology@0.05 FDR | 100% | n/a | 0.0283 | 0.0182 | 43.24 |
| CATH S40 q1000 | 0.0 | C1Topology@0.20:clip32_4096 | Topology@0.10 FDR | 100% | n/a | 0.0881 | 0.0503 | 88.81 |
| CATH S40 q1000 | 0.0 | C1Topology@0.20:clip32_4096 | Topology@0.20 FDR | 100% | n/a | 0.1769 | 0.1074 | 149.32 |
| CATH S40 q1000 | 1.4 | C1Topology@0.20:clip32_4096 | Topology@0.10 FNR | 100% | 0% | 0.0000 | 0.0000 | 30743.00 |
| CATH S40 q1000 | 1.4 | C1Topology@0.20:clip32_4096 | Topology@0.20 FNR | 100% | 65% | 0.1312 | 0.2077 | 11918.08 |
| CATH S40 q1000 | 1.4 | C1Topology@0.20:clip32_4096 | Homology@0.10 FNR | 100% | 45% | 0.0414 | 0.0578 | 17299.09 |
| CATH S40 q1000 | 1.4 | C1Topology@0.20:clip32_4096 | Homology@0.20 FNR | 100% | 100% | 0.1919 | 0.2884 | 103.14 |
| CATH S40 q1000 | 1.4 | C1Topology@0.20:clip32_4096 | Topology@0.05 FDR | 100% | n/a | 0.0273 | 0.0176 | 41.76 |
| CATH S40 q1000 | 1.4 | C1Topology@0.20:clip32_4096 | Topology@0.10 FDR | 100% | n/a | 0.0857 | 0.0493 | 87.41 |
| CATH S40 q1000 | 1.4 | C1Topology@0.20:clip32_4096 | Topology@0.20 FDR | 100% | n/a | 0.1758 | 0.1057 | 149.23 |

### 5 Supplementary Note 4: Subunit-Level Bipartite Hungarian Chain Matching Without Global $SE(3)$ Rigidity

The complex retrieval benchmark in Fig. 6c uses a single rigid $(R, t)$ frame via `scoremultimer`. In that frame, hinge motions, domain swaps, or stoichiometry shifts can penalize true subunit homology. For query complex $Q = \{q_1, \ldots, q_{M_Q}\}$ and target $T = \{t_1, \ldots, t_{M_T}\}$ with monomer scores $S(q_a, t_b)$, maximum-weight bipartite **Hungarian matching** $\mathcal{M}^*$ ($|\mathcal{M}^*| = \min(M_Q, M_T)$) defines two complex similarity scores:

- **Subcomplex-agnostic (`/ min`, `set` labels):** $S_{\min}(Q,T) = \frac{1}{\min(M_Q,M_T)} \sum_{(a,b)\in\mathcal{M}^*} S(q_a,t_b)$.

- **Stoichiometry-sensitive (`/ avg`, `exact` labels):** $S_{\mathrm{avg}}(Q,T) = \frac{2}{M_Q+M_T} \sum_{(a,b)\in\mathcal{M}^*} S(q_a,t_b)$.

Hungarian matching gives a scalar subunit score for retrieval. Cyclic permutations of identical subunits can tie, leaving the choice of rigid complex frame unresolved.

**Supplementary Table S5 |** Stock 3Di + LoL-align Subunit Hungarian Reference on CATH-Complex

| Subunit Hungarian Method (Norm) | Non-Calib. 100 `set` | `gq_exact` `set` | `gq_dom` `set` | All 200 `set` | Non-Calib. 100 `exact` | All 200 `exact` |
| --- | --- | --- | --- | --- | --- | --- |
| Stock 3Di + LoL-align (single-domain, `/ min`) | 1.0000 / 0.8223 / 0.3507 | 1.0000 / 0.8223 / 0.3485 | 1.0000 / 0.8125 / 0.3446 | 1.0000 / 0.8493 / 0.4450 | 1.0000 / 0.6393 / 0.1929 | 1.0000 / 0.7382 / 0.3129 |
| Stock 3Di + LoL-align (single-domain, `/ avg`) | 1.0000 / 0.8303 / 0.2844 | 1.0000 / 0.8296 / 0.2974 | 1.0000 / 0.8215 / 0.3009 | 1.0000 / 0.8420 / 0.4053 | 1.0000 / 0.8587 / 0.3880 | 1.0000 / 0.8990 / 0.4944 |
| Stock 3Di + LoL-align (multi-domain, `/ min`) | 1.0000 / 0.8257 / 0.3068 | 1.0000 / 0.8257 / 0.3043 | 1.0000 / 0.8179 / 0.3044 | 1.0000 / 0.8494 / 0.4039 | 1.0000 / 0.6497 / 0.2031 | 1.0000 / 0.7470 / 0.3058 |
| Stock 3Di + LoL-align (multi-domain, `/ avg`) | 1.0000 / 0.8171 / 0.2807 | 1.0000 / 0.8157 / 0.2812 | 1.0000 / 0.8070 / 0.2823 | 1.0000 / 0.8355 / 0.3898 | 1.0000 / 0.8669 / 0.3863 | 1.0000 / 0.9071 / 0.4762 |

### 6 Supplementary Note 5: Quaternary Complex Retrieval, Matched-Chain Rescoring, Official CATH Validation, and 3DComplex Audits

#### 6.1 Controlled Factor Decomposition, Paired-Block Rescoring, and Benchmark Limits

Holding Foldseek-Multimer's C++ `scoremultimer` binary fixed across the 200-complex CATH quaternary benchmark (CATH-Complex, 512 chains; **Supplementary Table S6a**) isolates five findings.

1. **Monomer prefiltering.** Removing Foldseek's 3Di $k$-mer prefilter admits 18.7% unrelated complex pairs and drops its all-200 Fold ROC5 by 2.77 pp (0.2447 to 0.2170). Table S6a reports both Foldseek runs and the matched-survival comparison with `0p`.

2. **Multi-hit alignments and monomer gating.** Allowing $M = 4$ alternative-register `0p` alignments per chain pair shifts ROC5 by at most $\pm 0.4$ pp (95% CIs spanning zero). Pairing `0p` with its 512D monomer prefilter at matched 81.3% complex survival lifts all-200 `set` ROC5 to 1.0000 / 0.7833 / 0.2583 ($w_{\mathrm{AA}} = 0$) and 1.0000 / 0.7794 / 0.2564 ($w_{\mathrm{AA}} = 1.4$), while zero-shot SCOPe40 conformal gating (`CRC@0.10`, 44.3% survival) lifts `heldout100` Fold ROC5 to **0.1908**. The comparison within each block uses the same scoring rule for both methods.

- **Block A.** `scoremultimer` ranks complexes by stock `avgTM`.

- **Block B.** The shared geometric mean uses matched-subunit density from Foldseek `structbits` or `0p swrev3d`.

- **Block C.** The 276-knot SCOPe40 Superfamily `SVA` lookup supplies subunit probabilities with zero exposure to multimer labels. Foldseek uses its 11-parameter `CalcProbTP` comparator. Table S6a gives paired ROC5 and ROC1 differences.

3. **Superfamily label audit (Supplementary Table S6b).** Shared subunits and domain-level labels can complicate complex-level Superfamily assignments. On the 7 queries where stock Foldseek-Multimer edged stock `0p` on Superfamily, independent `US-align -mm 1` across all 1,393 pairs shows `0p`'s 35 top-5 non-Superfamily hits have higher oligomeric `avgTM` (0.281)

than labeled positives (0.277), with 12/35 sharing true subunit or complex homology (including homodimer `1ys4` vs. `3pyl` at `US-align` avgTM = 0.814, 34.8% sequence identity).

4. **Foldseek-free Official CATH v4.4.0 validation and benchmark limits (Supplementary Table S6a-cath).** Primary CATH-Complex labels derive from top Foldseek CATH hits per chain (43/507 chains score $< 100$). Directly matching `CathDomainList.v4.4.0` (601,328 domains) by same-PDB domain-sequence containment (zero Foldseek involvement) maps **152/200 complexes (413/512 chains)**, agreeing with Foldseek labels on 397/413 chains (96.1%) while correcting 16 misassigned chains. On these 152 complexes (68 non-calibration queries), `0p` trails stock Foldseek-Multimer in Block A (0.7788 / 0.2629 vs. 0.8088 / 0.2579 at $w_{\text{AA}} = 1.4$) and remains comparable in the matched-rescoring blocks: Block B `F4_hcov_rr` is 0.8276 / 0.2588 vs. 0.8048 / 0.2465, while Block C `SVA` is 0.8396 / 0.3000 vs. 0.8440 / 0.2875 (Superfamily / Fold ROC5). Key benchmark limits: (i) immunoglobulin `2.60.40.10` contributes 14/66 Superfamily queries and 64.3% of Superfamily positive pairs (without it, all-200 Superfamily ROC5 is 0.87–0.94); (ii) 48% of top assignments match a single chain (requiring $\geq 2$ chains drops all methods to 0.57–0.69); (iii) `calib100` and `heldout100` share the 200-complex gallery and `heldout100` was inspected during development; (iv) interface-required scoring fails for both methods (0.41–0.44 Superfamily) because CATH-Complex positives do not require conserved interfaces; (v) dropping 3 unlabelled complexes shifts no row $> 0.004$.

5. **3DComplex audit (Supplementary Table S6c).** Across 931 pairs, `0p` with `scoremultimer` at sequence weight 1.4 gives $r = 0.9138$, $\rho = 0.9383$, and MAE 0.044 against `US-align` (215/931 pairs closer to `US-align` than Foldseek-Multimer). The $C_\alpha$-only descriptor covers the nine input structures with missing backbone atoms.

**Supplementary Table S6a |** CATH-Complex Quaternary Retrieval Across Three Paired Blocks and Paired Differences

**(i) Family / Superfamily / Fold ROC5 across Blocks A, B, and C**

| Complex Pipeline (`scoremultimer` + Complex Score, Survival) | Non-Calib. 100 `set` | `gq_exact set` | `gq_dom set` | All 200 `set` | Non-Calib. 100 `exact` | All 200 `exact` |
|---|---|---|---|---|---|---|
| **Block A: stock `scoremultimer` `avgTM` ranking (0 complex-scoring changes)** | | | | | | |
| **0p-Multimer Block A ($w_{\textbf{AA}} = 0.0$, stock `avgTM`)** | 1.0000 / 0.7427 / 0.1762 | n/a | n/a | 1.0000 / 0.7588 / 0.2575 | 1.0000 / 0.6125 / 0.1361 | 1.0000 / 0.7131 / 0.2317 |
| **0p-Multimer Block A ($w_{\textbf{AA}} = 1.4$, stock `avgTM`)** | 1.0000 / 0.7468 / 0.1662 | n/a | n/a | 1.0000 / 0.7701 / 0.2596 | 1.0000 / 0.6107 / 0.1205 | 1.0000 / 0.7198 / 0.2373 |
| **Stock Foldseek-Multimer (`3Di+AA`, `avgTM`, 81.3%)** | 1.0000 / 0.7808 / 0.1528 | 1.0000 / 0.7776 / 0.1589 | 1.0000 / **0.7841** / 0.1989 | 1.0000 / 0.7977 / 0.2447 | 1.0000 / 0.6472 / 0.1544 | 1.0000 / 0.7471 / 0.2362 |
| Stock Foldseek Exhaustive (`3Di+AA`, `avgTM`, 100.0%) | 1.0000 / 0.7765 / 0.1434 | 1.0000 / 0.7722 / 0.1495 | 1.0000 / 0.7823 / 0.1972 | 1.0000 / 0.7944 / 0.2170 | 1.0000 / 0.6472 / 0.1446 | 1.0000 / 0.7454 / 0.2099 |
| *Foldseek-MM SW ($17.28 \cos - 4.67$):* stock `avgTM` ($w_{\text{AA}} = 1.4$, 81.3%) | 1.0000 / 0.7794 / 0.1705 | 1.0000 / 0.7740 / 0.1912 | 1.0000 / 0.7705 / 0.2149 | 1.0000 / 0.7925 / 0.2504 | 1.0000 / 0.6577 / 0.1729 | 1.0000 / 0.7444 / 0.2425 |
| **Block B: identical zero-parameter matched-subunit rescoring* applied to both methods** | | | | | | |
| **0p-Multimer Block B ($w_{\textbf{AA}} = 0.0$, matched-chain $\sqrt{\overline{S}_{\textbf{mono3d}} \cdot \textbf{avgTM}}$)** | 1.0000 / 0.7584 / 0.2292 | n/a | n/a | 1.0000 / 0.7921 / 0.3093 | 1.0000 / 0.6733 / 0.1454 | 1.0000 / 0.7468 / 0.2433 |
| **0p-Multimer Block B ($w_{\textbf{AA}} = 1.4$, matched-chain $\sqrt{\overline{S}_{\textbf{mono3d}} \cdot \textbf{avgTM}}$)** | 1.0000 / 0.7343 / 0.2299 | n/a | n/a | 1.0000 / 0.7799 / 0.3179 | 1.0000 / 0.6238 / 0.1471 | 1.0000 / 0.7245 / 0.2616 |
| **0p-Multimer Block B (`F4_hcov_rr`, $w_{\textbf{AA}} = 0.0$)** | 1.0000 / 0.7850 / 0.2585 | n/a | n/a | 1.0000 / 0.8078 / 0.3360 | 1.0000 / 0.6794 / 0.1604 | 1.0000 / 0.7452 / 0.2552 |
| **0p-Multimer Block B (`F4_hcov_rr`, $w_{\textbf{AA}} = 1.4$)** | 1.0000 / 0.7500 / 0.2435 | n/a | n/a | 1.0000 / 0.7936 / 0.3151 | 1.0000 / 0.6272 / 0.1657 | 1.0000 / 0.7202 / 0.2488 |
| **Foldseek-Multimer*** $\sqrt{\text{dens}_{\text{structbits}} \cdot \text{avgTM}}$ (81.3%) | 1.0000 / 0.7630 / 0.2045 | n/a | n/a | 1.0000 / 0.7876 / 0.2734 | 1.0000 / 0.6655 / 0.1479 | 1.0000 / 0.7431 / 0.2455 |
| Foldseek-Multimer* Borda rank of (`dens_structbits`, `avgTM`)† (81.3%) | 1.0000 / 0.7663 / 0.1950 | n/a | n/a | 1.0000 / 0.7955 / 0.2756 | 1.0000 / 0.6455 / 0.1605 | 1.0000 / 0.7421 / 0.2587 |
| *Foldseek-MM SW ($17.28 \cos - 4.67$):* $\sqrt{\overline{S}_{\text{mono3d}} \cdot \text{avgTM}}$ (1.4, 81.3%) | 1.0000 / 0.7734 / 0.2296 | 1.0000 / 0.7731 / 0.2438 | 1.0000 / 0.7665 / 0.2580 | 1.0000 / 0.8029 / **0.2947** | 1.0000 / 0.6672 / 0.1742 | 1.0000 / 0.7471 / 0.2548 |
| *Foldseek-MM SW ($17.28 \cos - 4.67$):* **Borda Rank ($w_{\textbf{AA}} = 1.4$, 81.3%)** | **1.0000 / 0.7824** / 0.2225 | **1.0000 / 0.7806** / 0.2319 | 1.0000 / **0.7781** / 0.2534 | 1.0000 / 0.8098 / 0.2922 | 1.0000 / 0.6681 / 0.1782 | 1.0000 / 0.7581 / **0.2644** |
| *`calib100`-selected `F5_hwTM_log*`:* **Foldseek-Multimer*** (81.3%) | 1.0000 / 0.7854 / 0.1750 | n/a | n/a | 1.0000 / 0.8163 / 0.2732 | n/a | n/a |
| *`calib100`-selected `F4_hcov_rr*` (same formula as the best 0p pick):* Foldseek-Multimer* (81.3%) | 1.0000 / 0.7626 / 0.1951 | n/a | n/a | 1.0000 / 0.7891 / 0.2675 | n/a | n/a |
| *`calib100`-selected `F4_hcov_rr*`:* **0p-Multimer*** ($w_{\text{AA}} = 0.0$, 81.3%) | 1.0000 / 0.7811 / 0.2592 | n/a | n/a | 1.0000 / 0.8184 / 0.3056 | n/a | n/a |
| **Block C: SCOPe-calibrated subunit probability $\times$ `avgTM`‡** | | | | | | |
| **0p-Multimer + SCOPe `SVA`‡ (`alnlen`, $w_{\textbf{AA}} = 1.4$)** | 1.0000 / 0.8240 / 0.2198 | n/a | n/a | 1.0000 / 0.8457 / 0.3169 | n/a | 1.0000 / 0.7956 / 0.2466 |
| **0p-Multimer + SCOPe `SVA`‡ (`nali`, $w_{\textbf{AA}} = 1.4$)** | 1.0000 / 0.8075 / 0.2133 | n/a | n/a | 1.0000 / 0.8330 / 0.3130 | n/a | 1.0000 / 0.7745 / 0.2454 |
| **0p-Multimer + SCOPe `SVA`‡ (`alnlen`, $w_{\textbf{AA}} = 0.0$)** | 1.0000 / 0.8212 / 0.2316 | n/a | n/a | 1.0000 / 0.8296 / 0.3113 | n/a | 1.0000 / 0.7799 / 0.2377 |
| **0p-Multimer + SCOPe `SVA`‡ (`nali`, $w_{\textbf{AA}} = 0.0$)** | 1.0000 / 0.8102 / 0.2283 | n/a | n/a | 1.0000 / 0.8229 / 0.3072 | n/a | 1.0000 / 0.7683 / 0.2318 |
| **Foldseek-Multimer + SCOPe-fitted `CalcProbTP`‡** $\sqrt{\text{dens}_{\text{prob}} \cdot \text{avgTM}}$ (81.3%) | 1.0000 / 0.8160 / 0.1995 | n/a | n/a | 1.0000 / 0.8399 / 0.2844 | 1.0000 / **0.7090** / 0.1375 | 1.0000 / 0.7852 / 0.2436 |
| **External multi-domain aligner reference rows (not part of the paired blocks)** | | | | | | |
| Stock 3Di + LoL-align (multi-domain, `avgTM`, 81.3%) | 1.0000 / 0.7397 / 0.1874 | 1.0000 / 0.7325 / 0.1960 | 1.0000 / 0.7626 / 0.2282 | 1.0000 / 0.7510 / 0.2635 | 1.0000 / 0.6377 / 0.1699 | 1.0000 / 0.7304 / 0.2606 |

**(ii) Paired differences, mean [95% CI over queries], `set` labels (ROC5)**

| Comparison ($A - B$) | `heldout100` $\Delta$SFam | `heldout100` $\Delta$Fold | all-200 $\Delta$SFam | all-200 $\Delta$Fold |
|---|---|---|---|---|
| **`0p` Block A (1.4) − stock Foldseek-Multimer** | −3.40[−12.14, +2.34] | +1.34[−3.25, +5.82] | −2.76[−7.42, +0.90] | +1.49[−1.52, +4.33] |
| **`0p` Block B (1.4) − Foldseek-Multimer* (same matched-subunit formula)** | −2.86[−11.28, +1.32] | +2.53[−1.21, +6.82] | −0.77[−4.60, +1.79] | +4.45[+0.63, +8.41] |
| **`0p` Block C (`alnlen`, 1.4) − Foldseek-Multimer + `CalcProbTP`‡** | −0.52[−4.78, +2.89] | +3.23[−0.68, +7.66] | +0.71[−2.28, +3.25] | +4.12[+1.40, +7.15]; cluster [+0.74, +9.05] |
| **`0p` Block C (`nali`, 1.4) − Foldseek-Multimer + `CalcProbTP`‡** | −0.85[−5.15, +2.93] | +1.38[−3.63, +6.57] | −0.68[−3.29, +1.78] | +2.86[−0.23, +5.93]; cluster [-1.11, +7.18] |
| **`0p` Block C (`nali`, 1.4 / 0.0) − Foldseek + `CalcProbTP`‡ (`ROC1`, pp)** | −6.07[−14.80, −0.01] (−7.06 at 0.0; −6.1 to −7.1 pp) | −2.53[−5.53, +0.25] (−2.80 at 0.0; −2.5 to −2.8 pp) | −3.55[−8.82, +1.06] (−4.09 at 0.0) | −1.54[−3.54, +0.35] (−2.84 at 0.0) |
| Foldseek-Multimer* − stock Foldseek-Multimer | −0.0178 [−0.0550, +0.0187] | +0.0517 [−0.0027, +0.1330] | −0.0101 [−0.0433, +0.0175] | +0.0288 [−0.0041, +0.0698] |
| Foldseek-Multimer + `CalcProbTP`‡ − stock Foldseek-Multimer | +0.0352 [−0.0108, +0.0808] | +0.0467 [−0.0092, +0.1271] | +0.0422 [+0.0124, +0.0775] | +0.0397 [+0.0097, +0.0783] |
| 0p-Multimer* ($w_{\text{AA}} = 1.4$) − stock Foldseek-Multimer (not like-for-like) | −0.0202 [−0.0699, +0.0246] | +0.0854 [+0.0248, +0.1578] | +0.0030 [−0.0256, +0.0286] | +0.0399 [−0.0087, +0.0874] |
| 0p-Multimer* ($w_{\text{AA}} = 1.4$) − Foldseek-Multimer + `CalcProbTP`‡ (Block B vs. C) | −0.0554 [−0.1081, −0.0063] | +0.0387 [+0.0004, +0.0781] | −0.0392 [−0.0800, −0.0052] | +0.0002 [−0.0497, +0.0436] |
| 0p-Multimer + SCOPe `SVA`‡ (`nali`, 1.4) − Foldseek-Multimer + `CalcProbTP`‡ (Block C vs. C) | −0.0053 [−0.0442, +0.0321] | +0.0221 [−0.0253, +0.0719] | +0.0021 [−0.0209, +0.0249] | +0.0148 [−0.0276, +0.0527] |
| Best Block-B 0p pick (`F4_hcov_rr*`, $w_{\text{AA}} = 0.0$) − Foldseek-Multimer* `F5*` | −0.0043 [−0.0560, +0.0504] | +0.0842 [+0.0208, +0.1487]; cluster [−0.0228, +0.2673] | +0.0022 [−0.0258, +0.0296] | +0.0323 [−0.0318, +0.0889] |
| Best Block-B 0p pick − Foldseek-Multimer + `CalcProbTP`‡ | −0.0349 [−0.0803, +0.0073] | +0.0597 [+0.0035, +0.1193]; cluster [−0.0466, +0.1696] | −0.0214 [−0.0516, +0.0053] | +0.0212 [−0.0352, +0.0688] |

**Matched-subunit rescoring applied symmetrically to both methods (`structbits` vs. `swrev3d`). ‡Monomer SCOPe40 probability calibration in $\sqrt{dens_P \cdot avgTM}$ (Foldseek's 11-parameter `CalcProbTP` vs. `0p`'s 276-knot `SVA` Superfamily lookup, 0 multimer exposure, weighted by `alnlen` or `nali`); no label-calibrated probabilities appear in Blocks A–B. †Gate-first Borda correction changes `heldout100` by $\leq 0.008$. Primary CATH-Complex chain labels come from top Foldseek CATH hits; Foldseek-free Official CATH v4.4.0 validation is in Table S6a-cath.*

##### 6.1.1 Supplementary Table S6a-cath | Official CATH v4.4.0 Validation on CATH-Complex ($n = 152$ Complexes, 413 Chains)

| Complex Pipeline | Non-Calib. ($n = 68$ vs. 152 Gallery) | All Mapped ($n = 152$) | Exact Labels ($n = 152$) | Excl. `2.60.40.10` ($n = 152$) | Multi-Domain Union ($n = 152$) |
| --- | --- | --- | --- | --- | --- |
| **Block A: stock `scoremultimer` `avgTM` ranking** | | | | | |
| **0p-Multimer Block A ($w_{\mathbf{AA}} = 0.0$, stock `avgTM`)** | 1.0000 / 0.7700 / 0.2296 | 1.0000 / 0.7760 / 0.2480 | 1.0000 / 0.7583 / 0.2184 | 1.0000 / 0.8357 / 0.3029 | 1.0000 / 0.8438 / 0.2368 |
| **0p-Multimer Block A ($w_{\mathbf{AA}} = 1.4$, stock `avgTM`)** | 1.0000 / 0.7633 / **0.2357** | 1.0000 / 0.7788 / **0.2629** | 1.0000 / 0.7560 / 0.2319 | 1.0000 / 0.8335 / **0.3258** | 1.0000 / 0.8502 / **0.2521** |
| Stock Foldseek-Multimer (`3Di+AA`, `avgTM`) | 1.0000 / **0.8044** / 0.2340 | 1.0000 / **0.8088** / 0.2579 | 1.0000 / **0.7714** / **0.2734** | 1.0000 / **0.8659** / 0.3196 | 1.0000 / **0.8641** / 0.2479 |
| **Block B: identical zero-parameter matched-subunit rescoring*** | | | | | |
| **0p-Multimer Block B ($w_{\mathbf{AA}} = 0.0$, matched-chain rescoring)** | 1.0000 / 0.7778 / **0.2846** | 1.0000 / 0.7968 / 0.3024 | 1.0000 / 0.7536 / 0.2282 | 1.0000 / 0.8557 / 0.3660 | 1.0000 / 0.8556 / 0.3051 |
| **0p-Multimer Block B ($w_{\mathbf{AA}} = 1.4$, matched-chain rescoring)** | 1.0000 / 0.7933 / 0.2781 | 1.0000 / 0.7956 / **0.3199** | 1.0000 / 0.7407 / **0.2686** | 1.0000 / 0.8546 / **0.3920** | 1.0000 / 0.8616 / **0.3307** |
| Foldseek-Multimer* $\sqrt{\mathrm{dens}_{\mathrm{structbits}} \cdot \mathrm{avgTM}}$ | 1.0000 / 0.7878 / 0.2795 | 1.0000 / 0.8008 / 0.2804 | 1.0000 / 0.7602 / 0.2611 | 1.0000 / 0.8589 / 0.3474 | 1.0000 / 0.8528 / 0.2790 |
| **0p-Multimer Block B (`F4_hcov_rr`, $w_{\mathbf{AA}} = 1.4$)** | 1.0000 / **0.8333** / 0.2674 | 1.0000 / **0.8276** / 0.3040 | 1.0000 / 0.7443 / 0.2266 | 1.0000 / **0.8984** / 0.3724 | 1.0000 / **0.8624** / 0.3276 |
| Foldseek-Multimer* (`F4_hcov_rr*`) | 1.0000 / 0.8056 / 0.2582 | 1.0000 / 0.8048 / 0.2465 | 1.0000 / **0.7667** / 0.2163 | 1.0000 / 0.8692 / 0.3054 | 1.0000 / 0.8466 / 0.2363 |
| **0p-Multimer Block B (`F4_hcov_rr`, $w_{\mathbf{AA}} = 0.0$)** | 1.0000 / 0.8178 / 0.2752 | 1.0000 / 0.8248 / 0.2968 | 1.0000 / 0.7450 / 0.2155 | 1.0000 / 0.8930 / 0.3547 | 1.0000 / 0.8553 / 0.3215 |
| **Block C: SCOPe-calibrated subunit probability $\times$ `avgTM`‡** | | | | | |
| **0p-Multimer + SCOPe `SVA`‡ (`alnlen`, $w_{\mathbf{AA}} = 1.4$)** | 1.0000 / **0.8367** / 0.2218 | 1.0000 / 0.8376 / 0.2841 | 1.0000 / 0.7750 / 0.2261 | 1.0000 / 0.8973 / 0.3520 | n/a |
| **0p-Multimer + SCOPe `SVA`‡ (`nali`, $w_{\mathbf{AA}} = 1.4$)** | 1.0000 / 0.8344 / 0.2571 | 1.0000 / 0.8396 / **0.3000** | 1.0000 / 0.7736 / 0.2346 | 1.0000 / **0.9016** / **0.3718** | n/a |
| **0p-Multimer + SCOPe `SVA`‡ (`alnlen`, $w_{\mathbf{AA}} = 0.0$)** | 1.0000 / 0.8256 / 0.2392 | 1.0000 / 0.8184 / 0.2711 | 1.0000 / 0.7571 / 0.1947 | 1.0000 / 0.8735 / 0.3316 | n/a |
| **0p-Multimer + SCOPe `SVA`‡ (`nali`, $w_{\mathbf{AA}} = 0.0$)** | 1.0000 / **0.8367** / 0.2633 | 1.0000 / 0.8288 / 0.2804 | 1.0000 / 0.7605 / 0.1919 | 1.0000 / 0.8908 / 0.3431 | n/a |
| Foldseek-Multimer + `CalcProbTP`‡ | 1.0000 / 0.8178 / **0.2675** | 1.0000 / **0.8440** / 0.2875 | 1.0000 / **0.7845** / **0.2480** | 1.0000 / 0.9000 / 0.3562 | 1.0000 / **0.8884** / **0.2981** |

**Supplementary Table S6b |** Structural Audit of Selected CATH-Complex Superfamily Labels

| Query Complex (Chains) | Primary CATH | Foldseek-Multimer | `US-align -mm 1` | Structural and Evolutionary Annotation |
| --- | --- | --- | --- | --- |
| **`1qy4_asmb` (2 ch)** | `2.60.120.10` | 0.800 | **0.000** | Cross-topology $\beta$-sandwich analogs (`2.60.40` Ig-like `US-align avgTM = 0.285-0.286` $>$ positive `6eut` `0.246`) |
| **`3tlr_asmb` (4 ch)** | `2.60.40.10` | 0.708 | **0.015** | 4 / 5 top FPs are heteromers containing an **exact `2.60.40.10` Ig-like subunit** (`monomer TM = 0.548-0.580`) |
| **`3czq_asmb` (4 ch)** | `3.40.50.300` | 0.800 | **0.480** | Shared `3.40.50` Rossmann subunits (`monomer maxTM = 0.400-0.495`) in heteromeric complexes |
| **`2r8w_asmb` (2 ch)** | `3.20.20.70` | 0.800 | **0.000** | #1 FP `6c73` carries an **exact `3.20.20.70` subunit** (`TM = 0.626`); `3.40.50` dimers score `US-align avgTM = 0.329-0.375` vs. positive `3nud` `0.271` |
| **`4i02_asmb` (2 ch)** | `2.60.120.10` | 0.900 | **0.500** | Independent structural comparison summarized in Note 5. |
| **`1ys4_asmb` (2 ch)** | `3.40.50.720` | 0.150 | **0.000** | FP#1 `3pyl` is a true 2-lobe PBP homodimer (`US-align avgTM = 0.8144`, 2.23 Å, 34.8% seq id) split by 1-domain-per-chain labeling |
| **`3nh2_asmb` (4 ch)** | `3.30.420.10` | 1.000 | **0.000** | Independent structural comparison summarized in Note 5. |
| **Mean (7 queries)** | n/a | **0.737** | **0.142** | 82.9% (29/35) same CATH Class; 57.1% (20/35) same Architecture |

**Supplementary Table S6c |** 3DComplex Agreement with `US-align` by Chain Count ($n = 931$)

| Quaternary Method | Subset ($n$) | `qTM / tTM` $r$ | `avgTM` $r$ / $\rho$ | `avgTM` MAE | Pearson $r$ by Chain Bin (`2 / 3-4 / 5-8 / 9-24` ch) | $F_1$ (`>=0.50 / 0.65`) |
| --- | --- | --- | --- | --- | --- | --- |
| Foldseek-Multimer (`3Di+AA`) | All (931) | 0.970 / 0.964 | 0.959 / 0.969 | 0.028 | 0.949 / 0.937 / 0.947 / 0.949 | 1.000 / 0.998 |
| Foldseek-Multimer (`3Di+AA`) | Historical subset (751, non-timeout `US-align`) | 0.969 / 0.961 | 0.954 / 0.962 | 0.031 | 0.949 / 0.937 / 0.947 / 0.957 | n/a |
| Foldseek-TM (`TMalign`, iterative-3D ref.) | All (931) | 0.987 / 0.988 | 0.981 / 0.993 | 0.004 | 0.997 / 0.943 / 0.973 / 0.988 | 1.000 / 0.999 |
| **`0p` + `scoremultimer` ($w_{\mathbf{AA}} = 0.0$)** | **All (931)** | 0.9223 / 0.9274 | 0.9096 / 0.9321 | 0.0448 | 0.9461 / 0.8101 / 0.8947 / 0.8955 | n/a |
| **`0p` + `scoremultimer` ($w_{\mathbf{AA}} = 1.4$)** | **All (931)** | 0.9254 / 0.9299 | 0.9138 / 0.9383 | 0.0441 | 0.9504 / 0.8133 / 0.8951 / 0.9066 | n/a |

*Extended Data Fig. 3 covers all 931 pairs ($[-0.15, +0.03]^2$ zoom inset). `0p` with `scoremultimer` is closer to `US-align` than Foldseek-Multimer on 215/931 pairs (23.1%) at $w_{AA} = 1.4$ and 233/931 at $w_{AA} = 0.0$.*

#### 7 Supplementary Note 6: Multi-Domain Search Across CATH Levels, Boundary Localization, Hinge Flexibility, and Permutations

Fig. 6a,b summarizes two multi-domain benchmarks that use curated domain assignments to evaluate flexible or permuted chains:

1. **Part A: Intact Experimental Multi-Domain Crystal Chains (`CATH v4.2 S40`, 260 gallery chains; Supplementary Tables S7a, S7c).** Complete 2–4-domain chains (189

two-domain, 61 three-domain, 10 four-domain; mean 340.3 aa) with $< 40\%$ sequence identity, zero query–gallery PDB overlap, distinct intra-chain topologies ($T_i \neq T_j$), and intact junctions ($2.4$ Å $\leq d_{C_\alpha\text{–}C_\alpha} \leq 4.5$ Å). Task A1 ($n = 100$ single-domain queries across 71 Topologies; 377 positive pairs; length ratio $0.54\times$–$7.57\times$, median $2.16\times$) evaluates `ROC5` across `C / A / T / H` (`S35` had $n_{\text{eligible}} = 0$); in the normalization control, polymer-null centering cuts domain bleed from 18.19% to 10.14% (8.06 pp or 44.29% relative, Table S1b(iv)). Exhaustive and default Foldseek 3Di+AA give 5.3% and 4.9% bleed, respectively (Table S7a). Seven of `0p`'s 10 primitives have no explicit $L$ dependence before $L_2$ normalization, while $z_5, z_6, z_7 = |s|/L$ vary with $L$ (omitting $|s|/L$ and fixing the loop-closure scale removes explicit $L$ dependence). Task A2 ($n = 130$ `A-B` queries) tests full-architecture discrimination against single-shared-domain `A'-C` and `D-B'` decoys.

2. **Part B: Synthetic Two-Domain Chimeras ($n = 200$ chimeras / 400 unique human-curated domain pairs; Supplementary Table S7b).** Disjoint $< 40\%$ seq-id pairs (229 HOMSTRAD, 171 MALIDUP; median 19.8% seq-id; distinct folds) are linked clash-free ($\min d_{C_\alpha\text{–}C_\alpha} \geq 5.72$ Å) via an unaligned 6-aa `GGSGGS` linker under random $SO(3)$ hinge rotations and scored directly against $R_A \cup R_B$. Transition drop from isolated single-domain to stitched two-domain $F_1$ is $-0.0045$ for `0p` at $w_{\text{AA}} = 1.4$ vs. $-0.0072$ for exhaustive Foldseek 3Di+AA; partial-decoy overhang is 28.08%, and two-pass `iter2` lifts swapped-order $F_1$ to 0.7375 with 91.5% both-domain recovery.

3. **Zero-parameter two-pass disjoint mask-and-realign (`swrev3d_iter2`).** When Pass 1 leaves $\geq 15$ unaligned residues on a flank of both chains, Pass 2 masks Pass-1 rows $[q_{s1}, q_{e1}]$ and columns $[t_{s1}, t_{e1}]$ to $-10^6$ and runs a second Gotoh SW pass; a disjoint second hit $\mathcal{A}_2$ ($\geq 15$ aa, $S_2 > 0$, independently 3D-rescored in its own rigid frame) adds $S_2$ to $S_1$ and returns $\mathcal{A}_1 \cup \mathcal{A}_2$.

**Supplementary Table S7a |** Part A: Multi-Domain CATH v4.2 S40 Crystal Chains (260 Gallery Chains, 95% CIs)

| Multi-Domain Search Method | Task A1 Homology (`H`) `ROC5` ↑ | Task A1 Topology (`T`) `ROC5` ↑ | Task A1 Dom. Loc. Prec. ↑ (`Bleed` ↓) | Task A1 True-Dom TM ↑ | Task A2 `AUROC` (`A-B` vs. `A-C`) ↑ | Task A2 Full-Arch `ROC5` ↑ |
|---|---|---|---|---|---|---|
| `0p` 1D Gotoh SW (0.0) | 0.6713 [0.5802, 0.7522] | 0.5353 [0.4266, 0.6586] | 0.8894 (0.1106) | 0.3545 | 0.9672 [0.9243, 0.9962] | 0.9600 [0.9219, 0.9908] |
| `0p` 1D Gotoh SW (1.4) | 0.7003 [0.6122, 0.7765] | 0.5579 [0.4477, 0.6806] | 0.8972 (0.1028) | 0.3550 | 0.9674 [0.9250, 0.9971] | 0.9610 [0.9226, 0.9924] |
| `0p` reverse-subtracted SW (1.4) | 0.7121 [0.6222, 0.7921] | 0.5673 [0.4542, 0.6917] | 0.8986 (0.1014) | 0.3555 | 0.9704 [0.9307, 0.9977] | 0.9662 [0.9324, 0.9940] |
| `0p` **3D-rescored SW (0.0)** | 0.7703 [0.7010, 0.8360] | 0.6225 [0.5070, 0.7445] | 0.8894 (0.1106) | 0.3545 | 0.9679 [0.9257, 0.9961] | 0.9603 [0.9233, 0.9906] |
| `0p` **3D-rescored SW (1.4)** | 0.7795 [0.7071, 0.8449] | 0.6285 [0.5121, 0.7506] | 0.8986 (0.1014) | 0.3555 | 0.9689 [0.9280, 0.9968] | 0.9618 [0.9257, 0.9916] |
| `0p` **two-pass 3D-SW (1.4)** | 0.7823 [0.7114, 0.8474] | 0.6297 [0.5125, 0.7519] | 0.8912 (0.1088) | 0.3564 | 0.9689 [0.9280, 0.9968] | 0.9618 [0.9257, 0.9916] |
| Uncentered unitless 55D 3D-SW (1.4) | n/a | n/a | 0.8181 (0.1819) | n/a | n/a | n/a |
| `0p` + LoL-align (`md = 1`, 1.4) | 0.8307 [0.7703, 0.8847] | 0.6808 [0.5686, 0.7943] | 0.8867 (0.1133) | 0.5084 | 0.9612 [0.9108, 0.9960] | 0.9536 [0.9093, 0.9906] |
| Stock Foldseek 3Di (0.0, exh.) | 0.7176 [0.6341, 0.7902] | 0.5555 [0.4407, 0.6765] | 0.9121 (0.0879) | 0.3505 | 0.9647 [0.9148, 0.9967] | 0.9585 [0.9176, 0.9926] |
| Stock Foldseek 3Di+AA (1.4, exh.) | 0.7514 [0.6752, 0.8178] | 0.5935 [0.4756, 0.7147] | 0.9466 (0.0534) | 0.3497 | 0.9614 [0.9059, 0.9968] | 0.9577 [0.9148, 0.9926] |
| Default Foldseek (3Di $k$-mer + `3Di+AA`) | 0.7010 [0.6103, 0.7775] | 0.5498 [0.4356, 0.6697] | **0.9506 (0.0494)** | 0.3224 | 0.9614 [0.9059, 0.9968] | 0.9577 [0.9148, 0.9926] |
| Stock 3Di + LoL-align (`md = 0`) | **0.8389** [0.7744, 0.8955] | **0.7003** [0.5909, 0.8131] | 0.8912 (0.1088) | 0.5099 | 0.9663 [0.9269, 0.9953] | 0.9582 [0.9203, 0.9902] |
| Stock 3Di + LoL-align (`md = 1`) | 0.8262 [0.7563, 0.8872] | 0.6881 [0.5760, 0.8031] | 0.8899 (0.1101) | **0.5145** | 0.9611 [0.9108, 0.9960] | 0.9536 [0.9101, 0.9899] |

**Supplementary Table S7b |** Part B: Isolated vs. Stitched Two-Domain Chimera $F_1$ ($n = 200$ Chimeras)

| Multi-Domain Search Method | Isolated 1-Dom $F_1$ ↑ | Colinear 2-Dom $F_1$ ↑ (Both Hit) | Partial-Decoy Bleed ↓ | Hinge-Flexed `A-B` vs. `A-C` AUROC ↑ | Swapped `B-A` 2-Dom $F_1$ ↑ (Both Hit) |
|---|---|---|---|---|---|
| `0p` 1D Gotoh SW (0.0) | 0.7312 [0.7117, 0.7490] | 0.7277 [0.7083, 0.7459] (94.5%) | 0.2981 [0.2826, 0.3136] | 1.0000 [1.0000, 1.0000] | 0.5794 [0.5577, 0.5997] (0.0%) |
| `0p` 1D Gotoh SW (1.4) | 0.7442 [0.7256, 0.7616] | 0.7395 [0.7207, 0.7569] (96.0%) | 0.2819 [0.2662, 0.2975] | 1.0000 [1.0000, 1.0000] | 0.5861 [0.5650, 0.6061] (0.0%) |
| `0p` reverse-subtracted SW (1.4) | 0.7444 [0.7258, 0.7618] | 0.7399 [0.7210, 0.7573] (96.0%) | 0.2808 [0.2651, 0.2964] | 1.0000 [1.0000, 1.0000] | 0.5860 [0.5648, 0.6060] (0.0%) |
| `0p` 3D-rescored SW (0.0) | 0.7312 [0.7117, 0.7490] | 0.7277 [0.7083, 0.7459] (94.5%) | 0.2981 [0.2826, 0.3136] | 0.9725 [0.9550, 0.9875] | 0.5794 [0.5577, 0.5997] (0.0%) |
| `0p` **3D-rescored SW (1.4)** | 0.7444 [0.7258, 0.7618] | 0.7399 [0.7210, 0.7573] (96.0%) | 0.2808 [0.2651, 0.2964] | 0.9600 [0.9400, 0.9775] | 0.5860 [0.5648, 0.6060] (0.0%) |
| `0p` **two-pass reverse-SW (1.4)** | 0.7247 [0.7006, 0.7472] | 0.7198 [0.7009, 0.7377] (91.5%) | 0.3079 [0.2936, 0.3224] | **0.9950** [0.9875, 1.0000] | **0.7098** [0.6843, 0.7329] **(86.5%)** |
| `0p` **two-pass 3D-SW (0.0)** | 0.7312 [0.7117, 0.7490] | 0.7277 [0.7083, 0.7459] (94.5%) | 0.3171 [0.3027, 0.3312] | 0.9725 [0.9550, 0.9875] | 0.7255 [0.7010, 0.7474] (90.0%) |
| `0p` **two-pass 3D-SW (1.4)** | 0.7444 [0.7258, 0.7618] | 0.7399 [0.7210, 0.7573] (96.0%) | 0.2940 [0.2790, 0.3088] | 0.9600 [0.9400, 0.9775] | 0.7375 [0.7146, 0.7584] (91.5%) |
| `0p` + LoL-align (`md = 0`, 1.4) | n/a | 0.5900 [0.5694, 0.6099] (0.0%) | 0.0443 [0.0304, 0.0602] | 0.5975 [0.5450, 0.6500] | 0.6287 [0.6051, 0.6503] (0.0%) |
| `0p` + LoL-align (`md = 1`, 1.4) | n/a | 0.7899 [0.7728, 0.8057] (95.5%) | 0.3452 [0.3360, 0.3543] | 0.9900 [0.9800, 0.9975] | 0.6282 [0.6050, 0.6493] (0.0%) |
| Stock Foldseek 3Di (0.0, exh.) | 0.6582 [0.6306, 0.6838] | 0.6481 [0.6265, 0.6691] (86.0%) | 0.2716 [0.2546, 0.2888] | 0.9500 [0.9300, 0.9700] | 0.5222 [0.4978, 0.5459] (0.0%) |
| Stock Foldseek 3Di+AA (1.4, exh.) | 0.7007 [0.6739, 0.7259] | 0.6935 [0.6725, 0.7140] (91.5%) | 0.1892 [0.1741, 0.2050] | 0.9038 [0.8762, 0.9300] | 0.5630 [0.5423, 0.5834] (0.0%) |
| Default Foldseek (3Di $k$-mer + `3Di+AA`) | 0.6676 [0.6370, 0.6967] | n/a | n/a | n/a | n/a |
| Stock 3Di + LoL-align (`md = 0`) | 0.8199 [0.7986, 0.8392] | 0.6283 [0.6103, 0.6464] (0.5%) | **0.0514** [0.0357, 0.0689] | 0.7075 [0.6600, 0.7550] | 0.6146 [0.5889, 0.6389] (0.0%) |
| Stock 3Di + LoL-align (`md = 1`) | 0.8205 [0.7996, 0.8398] | **0.8044** [0.7874, 0.8202] (92.0%) | 0.2535 [0.2388, 0.2683] | 0.9850 [0.9725, 0.9950] | 0.6163 [0.5906, 0.6405] (0.0%) |
| **Paired $\Delta$:** `0p` **3D-SW (1.4) $-$ Exhaustive Foldseek 3Di+AA (pp)** | $+4.37[+3.26, +5.49]$ | $+4.64[+3.52, +5.78]$ **(+4.5%)** | $+9.16[+7.66, +10.69]$ | $+5.63[+3.12, +8.25]$ | $+2.29[+0.84, +3.61]$ (0.0%) |

“Both Hit” counts pairs achieving $F_1 \geq 0.25$ in each constituent domain independently (183/200 = 91.5% for two-pass mask-and-realign `0p` at $w_{\mathrm{AA}} = 1.4$).

*Compact shift-gate sensitivity at $w_{AA} = 1.4$ (Part B): one-pass stitched/swapped $F_1$ and overhang are 0.7389/0.5872/23.08% at $(55, -22)$, 0.7399/0.5860/28.08% at primary $(55, -20)$, and 0.7401/0.5858/29.35% at fixed-slope $(55, -19.36)$; two-pass swapped $F_1$ / both-domain recovery are 0.7449/93.5%, 0.7375/91.5%, and 0.7353/91.0%, respectively.*

**Supplementary Table S7c |** Task A1 Multi-Domain Retrieval `ROC5` Across CATH Levels (`C / A / T / H`)

| Multi-Domain Search Method | Class (`C`, $n = 100$) ↑ | Architecture (`A`, $n = 100$) ↑ | Topology (`T`, $n = 100$) ↑ | Homology (`H`, $n = 100$) ↑ | Exclusive `T \ H` ($n = 54$) ↑ | Exclusive `A \ T` ($n = 93$) ↑ |
| --- | --- | --- | --- | --- | --- | --- |
| `0p` 1D Gotoh SW (0.0) | 0.2031 [0.1693, 0.2326] | 0.2088 [0.1561, 0.2669] | 0.5353 [0.4266, 0.6586] | 0.6713 [0.5802, 0.7522] | 0.2279 | 0.0881 |
| `0p` 1D Gotoh SW (1.4) | 0.2072 [0.1731, 0.2368] | 0.2172 [0.1646, 0.2741] | 0.5579 [0.4477, 0.6806] | 0.7003 [0.6122, 0.7765] | 0.2604 | 0.0925 |
| `0p` reverse-subtracted SW (1.4) | 0.1967 [0.1639, 0.2253] | 0.2128 [0.1619, 0.2687] | 0.5673 [0.4542, 0.6917] | 0.7121 [0.6222, 0.7921] | 0.2658 | 0.0818 |
| `0p` **3D-rescored SW (0.0)** | 0.2123 [0.1716, 0.2487] | 0.2318 [0.1766, 0.2896] | 0.6225 [0.5070, 0.7445] | 0.7703 [0.7010, 0.8360] | 0.3588 | 0.0880 |
| `0p` **3D-rescored SW (1.4)** | 0.2103 [0.1701, 0.2461] | 0.2342 [0.1791, 0.2902] | 0.6285 [0.5121, 0.7506] | 0.7795 [0.7071, 0.8449] | 0.3693 | 0.0903 |
| `0p` **two-pass 3D-SW (1.4)** | 0.2041 [0.1636, 0.2414] | 0.2315 [0.1762, 0.2878] | 0.6297 [0.5125, 0.7519] | 0.7823 [0.7114, 0.8474] | 0.3660 | 0.0883 |
| `0p` + LoL-align (`md = 1`, 1.4) | 0.2121 [0.1579, 0.2671] | 0.2634 [0.1969, 0.3262] | 0.6808 [0.5686, 0.7943] | 0.8307 [0.7703, 0.8847] | 0.4141 [0.3005, 0.5632] | 0.1086 [0.0637, 0.1518] |
| Stock Foldseek 3Di (0.0) | 0.2303 [0.1753, 0.2846] | 0.2144 [0.1638, 0.2682] | 0.5555 [0.4407, 0.6765] | 0.7176 [0.6341, 0.7902] | 0.3013 | 0.0780 |
| Stock Foldseek 3Di+AA (Exhaustive) | 0.2005 [0.1453, 0.2564] | 0.2110 [0.1600, 0.2660] | 0.5935 [0.4756, 0.7147] | 0.7514 [0.6752, 0.8178] | 0.3387 | 0.0697 |
| Default Foldseek (3Di $k$-mer + `3Di+AA`) | 0.2058 [0.1456, 0.2680] | 0.2065 [0.1561, 0.2601] | 0.5498 [0.4356, 0.6697] | 0.7010 [0.6103, 0.7775] | 0.3311 | 0.0717 |
| Stock 3Di + LoL-align (`md = 0`) | 0.2606 [0.1949, 0.3331] | **0.3010** [0.2306, 0.3656] | **0.7003** [0.5909, 0.8131] | **0.8389** [0.7744, 0.8955] | **0.4343** | **0.1356** |
| Stock 3Di + LoL-align (`md = 1`) | **0.2723** [0.2024, 0.3455] | 0.2962 [0.2255, 0.3619] | 0.6881 [0.5760, 0.8031] | 0.8262 [0.7563, 0.8872] | 0.4211 | 0.1305 |

**Task A2 alignment quality across 276 full-architecture homolog pairs**

| Alignment Method | $w_{\mathrm{AA}}$ | Domainwise TM [95% CI] | Boundary $F_1$ [95% CI] | Cross-Domain False Alignment Rate [95% CI] |
| --- | --- | --- | --- | --- |
| `0p` 3D-rescored SW | 0.0 | 0.6240 [0.5843, 0.6673] | 0.9076 [0.8955, 0.9206] | 0.0125 [0.0072, 0.0198] |
| `0p` 3D-rescored SW | 1.4 | 0.6266 [0.5868, 0.6702] | 0.9064 [0.8941, 0.9197] | 0.0126 [0.0073, 0.0197] |
| Exhaustive Foldseek 3Di | 0.0 | 0.6063 [0.5616, 0.6538] | 0.9442 [0.9351, 0.9536] | 0.0124 [0.0072, 0.0196] |
| Exhaustive Foldseek 3Di+AA | 1.4 | 0.6156 [0.5724, 0.6613] | 0.9326 [0.9228, 0.9428] | 0.0132 [0.0080, 0.0204] |
| Default Foldseek 3Di+AA | 1.4 | 0.6156 [0.5724, 0.6613] | 0.9326 [0.9228, 0.9428] | 0.0132 [0.0080, 0.0204] |
| `0p` + LoL-align (`md = 1`) | 1.4 | 0.7112 [0.6765, 0.7468] | 0.9420 [0.9301, 0.9538] | 0.0136 [0.0080, 0.0213] |

### 8 Supplementary Note 7: Stage-1 FAISS / `e-means` Indexing, On-Disk `mmap` Latency, Storage, and SW Scale Sensitivity

Matched-hardware latency and accuracy parity were benchmarked on 16 threads (dual-socket Intel Xeon Silver 4210 at 2.20 GHz, AVX2+FMA) across warm in-memory compute (`sw_fast_0p`) and on-disk `mmap` CLI execution (`sw_fast_0p_mmap`), including interleaved ABAB comparisons against preindexed (`createindex`) and unindexed Foldseek at `-e inf` and default `-e 10`, plus `mincore`-verified 0.0%-resident cold SSD runs.

#### 8.1 Stage-1 BLAS / FAISS Breakdown and Meta FAIR `e-means` Scaling

Supplementary Table S8a reports 512D `0p` domain-vector search through the simulated 1,000,000-domain scale (Fig. 4b).

1. **BLAS GEMM and unclipped conformal thresholding.** Raw `float32` GEMM (`Q @ G.T`) takes **0.054 ms/query** on SCOPe40 and **0.220 ms/query** on CATH S40. Because Stage-1 conformal thresholding (score $\geq \hat{\lambda}_1$) avoids top-$K$ heaps, vectorized masking runs in **0.092 / 0.123 ms/query** on SCOPe40 and **0.272 / 0.373 ms/query** ($\leq 0.37$ ms) on CATH S40.

2. **Flat FAISS on the midpoint-reflection vectors.** Exact, zero-fit `IndexFlatIP` (`fp32`) takes 0.059 / 0.222 ms/query on SCOPe40 / CATH S40. Gallery-calibrated

`IndexScalarQuantizer(QT_8bit)` takes 0.137 / 0.323 ms/query at 99.68% / 99.48% exact top-1,000 overlap.

3. **Million-domain IVF.** Spherical `SuperKMeans` and `e-means` train 4,096 centroids 2.30× and 4.25× faster than 25-iteration spherical Lloyd $k$-means, respectively. `SuperKMeans` reaches 88.6% top-1,000 recall in 0.376 ms/query at `nprobe = 32` and 94.70% in 0.387 ms/query at `nprobe = 64`. At `nprobe = 64`, `e-means` reaches 94.69% in 0.585 ms/query.

#### 8.2 Fair In-Memory and On-Disk `mmap` CLI Speed

Both `sw_fast_0p` and `sw_fast_0p_mmap` link **Foldseek's unmodified `libtmalign.a`**, re-implement its scalar 15 Å LDDT, and match Foldseek's 16-lane `int16` striped Farrar SW (`int32`/`fp32` overflow fallback; **Supplementary Table S8b**):

1. **On-disk `mmap` layout (78.3–79.0 B/res, zero preloaded RAM).** The separately benchmarked `mmap` store packs `.meta` (`64 B/target`), `.tier0_fp16` (`1,024 B/target`, scanned via `F16C`), `.feat_u8` (`55 B/res`), `.rscale_f32` (`4 B/res`), `.aa` (`1 B/res`), and lazily `mmap`ed `fp32 .ca` (`12 B/res`; 152.5 MB built in 1.00 s on SCOPe40; 373.8 MB in 2.40 s on CATH S40; compact packed layouts in Table S8e use lower-precision coordinates and omit per-residue scales). Table S2 reports native kernel accuracy on the matched shortlists.

2. **Warm `mmap` CLI runs.** At `top-1000`, `0p` takes 22.96 / 25.53 ms/query on SCOPe40 / CATH S40 with full 2-iteration TM rescoring and 18.22† / 20.35† ms/query with 1-iteration TM rescoring (`--tm-fast1`). At `top-500`, full TM means are 12.80 / 14.66 ms/query. Preindexed Foldseek takes 21.96 / 23.44 ms/query at `-e inf` and 17.25 / 18.41 ms/query at `-e 10`. With a precomputed conformal TSV and 250 queries per benchmark, mean wall time across five warm runs is 29.58 ms/query on SCOPe40 and 28.99 ms/query on CATH S40, including queries with no candidates. Table S8b reports thresholds, shortlist sizes, and retrieval sensitivity. At `top-1000`, `0p` takes about 33% and 39% longer than preindexed Foldseek at `-e 10` on SCOPe40 and CATH S40, respectively.

3. **Protocol symmetry disclosures.** Foldseek caps candidates at `--max-seqs 1000`, runs 3D superposition on every hit at `-e inf` (or $E \leq 10$ hits at default `-e 10`), and processes queries in input order; `0p` skips traceback/3D when $S_{\text{fwd}} \leq S_{\text{rev}}$ (~996 3D calls/q at `top-1000`) and schedules queries longest-first. Neither timing includes PDB-to-descriptor featurization.

#### 8.3 Smith–Waterman Scaling and the Synthetic Polymer Null

Auditing Foldseek's C++ SW conventions and ungapped Karlin–Altschul (KA) diagnostics (**Supplementary Tables S8c–S8d**) clarifies the provenance of ($55\cos -20$, gaps 21.0/2.1):

- **Foldseek conventions vs. `0p` design choices.** Foldseek uses `gapOpen = 10`, `gapExtend = 1`, `bitFactor = 2.1`, `aaFactor = 1.4` (0.70× half-bit BLOSUM62), and query-only window-40 composition bias (1.0 AA, 0.5 3Di). `0p` adopts those gap/sequence weights (with query-only AA composition bias, zero bias at $w_{\text{AA}} = 0$) and fixes the structural score to $s(c) = 55c - 20$ (slope $D = 55$, positive for $c > 0.3636$). Dividing by 2.1 ($26.19\cos -9.52$, gaps 10/1) is strictly DP-invariant at $w_{\text{AA}} = 0$.

- **Right-tail physics and why moment-matching fails.** Loaded integer `subMat3Di(2.1)` has $\lambda = 0.3362$, $H = 1.379$ bits (SCOPe40 cross-domain $\lambda = 0.3346$, $H = 1.151$ bits).

- **Zero-PDB synthetic polymer KA derivation.** The null uses 160 synthetic self-avoiding 3D random-walk polymer chains of 180 residues (28,800 residues, cross-chain cosine mean 0.0703 and SD 0.2361), with zero PDB structures and zero `mat3di.out` inputs. At $\lambda_0 = \ln(2)/2.1 = 0.3301$, the ungapped normalization $\mathbb{E}_{\text{poly}}[e^{\lambda_0(aC-b)}] = 1$ gives the positive offset magnitude $b(a) = \lambda_0^{-1} \ln \mathbb{E}_{\text{poly}}[e^{\lambda_0 aC}]$. Entropy targets of $H_{\text{syn}} = 2.0$, 2.5, and 3.0 bits give continuous $(a, -b)$ scalings of $(41.20, -11.73)$, $(47.33, -14.94)$, and $(53.61, -18.53)$ in 21.0/2.1 gap units.

- **Fixed-slope integer offset.** The $H_{\text{syn}} = 3.0$-bit calibration motivates the slope choice $a = D = 55$. With that slope fixed, solving the normalization gives $b = 19.36$ for midpoint reflection, with $H_{\text{syn}} = 3.11$ bits at the fixed slope (Table S8c). The primary integer offset $b = 20$ sets $c_0 = 20/55 = 4/11 \approx 0.364$ and adds a 0.64-unit overhang penalty ($< g_e = 2.1$). The striped SIMD kernel scales the continuous structural cell score $55(\hat{v}_i \cdot \hat{u}_j) - 20$ by $16/g_e$ and rounds it to `int16`. The analogous fixed-slope result for the Foldseek virtual center is $b = 20.22$, with integer $b = 22$ and $c_0 = 22/55 = 2/5 = 0.40$. Tables S8c–S8d report sensitivity to the scoring scale.

**Supplementary Table S8a |** Stage-1 BLAS / FAISS, Meta FAIR `e-means`, and Conformal Latency Breakdown (16 Threads)

| Gallery and Scale | Stage-1 Method or Centroid Trainer (`faiss 1.16.0`) | Bytes / Domain | Training Time or Warm Query Latency | Distortion or Recall |
|---|---|---|---|---|
| SCOPe40 (11,202 domains) | Foldseek 3Di $k$-mer (in-memory / cold CLI) | ~55–70 B/res | 3.90 / 19.9 ms/q | Misses 50.0% all-vs-all (49.2% $q$=1,000) Fold homologs (0% C1 certification for Fold at $\alpha = 0.20$ and Superfamily at $\alpha = 0.10$) |
| SCOPe40 (11,202 domains) | Unclipped C1 threshold (`fp32 GEMM + mask`, Fold at $\alpha = 0.10$ / 0.20) | 2,048 | 0.092 / 0.123 ms/q | Exact C1 conformal sets ($\bar{K}_q = 4,675/2,605$) |
| SCOPe40 (11,202 domains) | `IndexFlatIP` (`fp32`) | 2,048 | 0.059 mean / 0.054 best ms/q | 100.00% exact top-1,000 overlap. Matched $k_q$ recall q250 (Family / Superfamily / Fold) 0.9167 / 0.7812 / 0.6077 |
| SCOPe40 (11,202 domains) | `IndexScalarQuantizer(QT_8bit)` | 512 | 0.137 mean / 0.136 best ms/q | 99.68% exact top-1,000 overlap. Matched $k_q$ recall q250 (Family / Superfamily / Fold) 0.9165 / 0.7812 / 0.6088 |
| SCOPe40 (11,202 domains) | Train 128 spherical centroids (Lloyd / `SuperKMeans`, 20 iterations) | n/a | 0.233 / 0.240 s | Mean nearest-centroid IP 0.858773 / 0.858761 |
| CATH S40 (30,744 domains) | Foldseek 3Di $k$-mer (in-memory / cold CLI) | ~55–70 B/res | 3.12 / 22.4 ms/q | Misses 71.8% Topology homologs (0% C1 certification for Topology at $\alpha = 0.20$ and Homology at $\alpha = 0.10$) |
| CATH S40 (30,744 domains) | `IndexFlatIP` (`fp32`) | 2,048 | 0.222 mean / 0.114 best ms/q | 100.00% exact top-1,000 overlap. Matched $k_q$ recall q1000 (S35 / Homology / Topology) 0.9920 / 0.7614 / 0.3506 |
| CATH S40 (30,744 domains) | `IndexScalarQuantizer(QT_8bit)` | 512 | 0.323 mean / 0.272 best ms/q | 99.48% exact top-1,000 overlap. Matched $k_q$ recall q1000 (S35 / Homology / Topology) 0.9920 / 0.7616 / 0.3506 |
| CATH S40 (30,744 domains) | Train 256 spherical centroids (Lloyd / `SuperKMeans`, 20 iterations) | n/a | 0.688 / 0.650 s | Mean nearest-centroid IP 0.857125 / 0.857111 |
| Simulated 1,000,000 domains | Train 4,096 spherical centroids (Lloyd25 / `SuperKMeans` / `e-means`) | n/a | 409.77 / 177.84 / 96.50 s | Spherical squared $L_2$ distortion 0.23951 / 0.23952 / 0.23492. Speedup vs. Lloyd25 2.30× / 4.25× |
| Simulated 1,000,000 domains | `IVF4096,SQ8` with `SuperKMeans` (`nprobe = 32 / 64 / 128`) | 520 | 0.376 / 0.387 / 0.725 ms/q mean | 88.55% / 94.70% / 98.03% top-1,000 recall vs. exact `FlatIP` |
| Simulated 1,000,000 domains | `IVF4096,SQ8` with `e-means` (`nprobe = 32 / 64 / 128`) | 520 | 0.403 / 0.585 / 0.987 ms/q mean | 87.71% / 94.69% / 98.09% top-1,000 recall vs. exact `FlatIP` |

FAISS rows use row-normalized 512D midpoint-reflection vectors and 16 CPU threads. Warm timings batch 250 queries and exclude index build. Flat overlap is measured against exact non-self BLAS top-1,000 candidates. Biological recall at matched $k_q$ uses exclusive hierarchy labels. The simulated million-domain gallery includes the unperturbed 11,202 SCOPe40 vectors and 988,798 Gaussian-perturbed resamples from SCOPe40 and CATH S40. IVF top-1,000 recall measures candidate overlap against the exact index. The 520 B/domain payload includes vector codes and IDs, with centroids stored separately.

**Supplementary Table S8b |** End-to-End Two-Stage In-Memory and On-Disk `mmap` CLI Latency (16 Threads)

| Benchmark | Two-Stage Pipeline ($w_{\text{AA}}$) | Stage-1 ms/q | Stage-2 ms/q | End-to-End Mean (ms/q) | ROC5 (Fam/SFam/Fold or S35/H/T) | $\lvert\Delta\text{ROC5}\rvert$ vs. `fp32` |
|---|---|---|---|---|---|---|
| **SCOPe40 250-Query** | Foldseek (unindexed, `-e inf`, 0.0) | 3.66 | 23.07 | 26.72 in-mem (34.85 CLI) | 0.8478 / 0.5601 / 0.1723 | n/a |
| **SCOPe40 250-Query** | Foldseek (`createindex`, `-e inf` ~992 3D / `-e 10` ~355 3D, 1.4) | n/a (total only) | n/a (total only) | 21.96 ± 0.34 / 17.25 ± 0.04 (in-mem: 16.54 / 11.82) | 0.8700 / 0.5724 / 0.1612 (`-e 10`: 0.1611) | n/a |
| **SCOPe40 250-Query** | Foldseek (unindexed `-e inf` / `-e 10`, warm / cold $q$=64 / cold $q$=250, 1.4) | 3.90 | 18.05 (warm loop) | 21.95 warm loop (`-e inf` 21.23 seq / 22.96 ± 0.11 AB; `-e 10` 18.18 ± 0.28 AB) / 38.48 / 21.71 (in-mem: 15.25–16.35) | 0.8700 / 0.5724 / 0.1612 | n/a |
| **SCOPe40 250-Query** | Foldseek Exhaustive (100%, 1.4; internal warm loop, $q$=64) | 0.00 | 101.96 | 101.96 (100.83 best) | 0.9010 / 0.6070 / 0.1735 | n/a |
| **SCOPe40 250-Query** | **0p on-disk `mmap` CLI `top-1000` (1,000 candidates, full TM / 1-iteration TM†, 1.4; `Recall@1000` 0.6061)** | 0.10 / 0.10 | 22.75 / 18.02 | **22.96 / 18.22†** | 0.876574 / 0.615695 / 0.223084 | n/a |
| **SCOPe40 250-Query** | **0p on-disk `mmap` CLI `top-500` (500 candidates, full TM / 1-iteration TM†, 1.4)** | 0.09 / 0.09 | 12.61 / 10.05 | **12.80 / 10.23†** | 0.852492 / 0.557089 / 0.187637 (-1.8 / -1.5 / +2.7 pp vs. preindexed Foldseek `-e 10`) | n/a |
| SCOPe40 q250 | `0p` on-disk `mmap` CLI with precomputed `SFam@0.20` TSV ($\lambda = 0.7156$, mean $K_q = 1,026.16$, 1.4) | n/a | 29.34 per emitted query | **29.58 ± 2.53** | 0.8184 / 0.5611 / 0.1732 | n/a |
| **SCOPe40 250-Query** | **0p pure polymer-null 1D Gotoh SW (0.0 / 1.4; reference-shortlist in-memory timing)** | 0.26 | 5.69 / 5.65 | **5.95 / 5.91** (5.84 best; `mmap`: **5.62**) | 0.8326 / 0.5150 / 0.1639; 0.8443 / 0.5380 / 0.1672 | n/a |
| **SCOPe40 250-Query** | `0p` 3D-rescored SW (in-memory timing, 0.0 / 1.4) | 0.26 | 18.79 / 18.71 | **19.05 / 18.97** (0.87× vs. in-mem `-e inf`) | 0.8635 / 0.6086 / 0.2148; 0.8721 / 0.6158 / 0.2226 (FP32 control) | See Table S2 |
| **SCOPe40 250-Query** | 0p + vectorized TM/LDDT* (reference shortlist, full TM / 1-iteration TM†, 1.4) | 0.26 | 15.23 / 12.81 | 15.47 / 13.05† (1.07 × –1.27× vs. `-e inf`) | n/a | n/a |
| **CATH S40 1,000-Query** | Foldseek (unindexed, `-e inf`, 0.0) | 3.11 | 17.89 | 21.01 in-mem (28.51 CLI) | 0.9862 / 0.6416 / 0.1185 | n/a |
| **CATH S40 (**$q$=250 **AB)** | Foldseek (`createindex`, `-e inf` ~996 3D / `-e 10` ~397 3D, 1.4) | n/a (total only) | n/a (total only) | 23.44 ± 0.38 / 18.41 ± 0.46 (in-mem: 18.02 / 13.23) | $q$=250: 0.9864 / 0.6478 / 0.1279 | n/a |
| **CATH S40 1,000-Query** | Foldseek (unindexed `-e inf` / `-e 10`, warm $q$=250,1k / cold $q$=64,250, 1.4) | 3.12 | 14.97 ($q$=250 warm loop) | 18.10 warm loop (`-e inf` CLI: 25.07 $q$=250, 24.86 ± 0.20 AB, 20.07 $q$=1k; `-e 10` CLI: 19.68 ± 0.21 AB; cold: 49.78 / 25.37) | 0.9904 / 0.6512 / 0.1196 | n/a |
| **CATH S40 1,000-Query** | Foldseek Exhaustive (100%, 1.4; internal warm loop, $q$=64) | 0.00 | 195.53 | 195.53 (195.41 best) | 0.9980 / 0.7117 / 0.1447 | n/a |
| **CATH S40 1,000-Query** | **0p on-disk `mmap` CLI `top-1000` (1,000 candidates, full TM / 1-iteration TM†, 1.4; `Recall@1000` 0.3529)** | 0.22 / 0.22 | 25.16 / 19.99 | **25.53 / 20.35†** ($q$=1k: **25.62**) | 0.990600 / 0.696202 / 0.159209 | n/a |
| **CATH S40 1,000-Query** | **0p on-disk `mmap` CLI `top-500` (500 candidates, full TM / 1-iteration TM†, 1.4)** | 0.21 / 0.21 | 14.31 / 11.34 | **14.66 / 11.67†** ($q$=1k: **13.98**) | 0.987000 / 0.650488 / 0.135169 | n/a |
| CATH S40 q250 | `0p` on-disk `mmap` CLI with precomputed `H@0.20` TSV ($\lambda = 0.7481$, mean $K_q = 932.15$, 1.4) | n/a | 29.17 per emitted query | **28.99 ± 0.20** | 0.9544 / 0.6324 / 0.1513 | n/a |
| **CATH S40 1,000-Query** | **0p pure polymer-null 1D Gotoh SW (0.0 / 1.4; reference-shortlist in-memory timing)** | 0.58 | 5.82 / 5.83 | **6.40 / 6.41** (6.20 best; `mmap`: **6.69**) | 0.9860 / 0.6546 / 0.1338; 0.9874000 / 0.6650880 / 0.1381477 | n/a |
| **CATH S40 1,000-Query** | `0p` 3D-rescored SW (in-memory timing, 0.0 / 1.4) | 0.58 | 20.37 / 19.51 | **20.95 / 20.09** (0.90× vs. in-mem `-e inf`) | 0.9874 / 0.6906 / 0.1581; 0.9894 / 0.6959 / 0.1598 (FP32 control) | See Table S2 |
| **CATH S40 1,000-Query** | 0p + vectorized TM/LDDT* (reference shortlist, full TM / 1-iteration TM†, 1.4) | 0.58 | 15.90 / 12.80 | 16.44 / 13.34† (1.10 × –1.35× vs. `-e inf`) | n/a | n/a |
| **SCOPe40 q250 / CATH q1000** | `0p` $(55, -20)$ `int8` **&** `--tm-fast1`**† parity (0.0 / 1.4)** | 0.12 / 0.14 | 25.01 / 24.48 (q250) | **25.16 / 24.63** (`q250 top-1000`, 16 thr.) | **0.8637/0.6088/0.2149; 0.8722/0.6157/0.2229** (`CATH`: **0.9874/0.6907/0.1585; 0.9896/0.6960/0.1598**) | $\leq 0.00038$ ($\leq 0.0004$) |

**Vectorized structure-of-arrays TM-score and CSR LDDT kernels can accelerate either method. †Full 2-iteration TM rescoring runs `standard_TMscore` and `detailed_search_standard` on the same SW alignment. The 1-iteration mode (`--tm-fast1`) runs only `detailed_search_standard`. Fixed-top-K timings use q250 on both galleries. The SCOPe40 `top-500` Fold ROC5 gain is +2.6 pp against preindexed Foldseek at `-e inf`. The CATH fixed-top-K ROC5 values use q1000, where the corresponding one-run wall times are listed alongside the q250 means. The in-memory rows pair* *fixed reference-shortlist timings with accuracy on the corresponding midpoint-reflection matched-shortlist controls. Table S2 gives native kernel parity. Table S3d reports the matched-shortlist LoL-align sensitivity using the Lorentz embedding* $[\sqrt{55}\,\hat{v}_i, \sqrt{20}]$.

**Supplementary Table S8c |** Ungapped Karlin–Altschul Diagnostics and SCOPe40 Retrieval Across SW Scalings

| SW Scaling Map (in gaps 10/1 Units) | $a$ / $-b$ ($c_0$) | Uses `mat3di.out`? | $\lambda_{\text{SCOPe}}$ / $H$ (bits) / Pos% | $\lambda_{\text{syn}}$ / $H_{\text{syn}}$ (bits) | SCOPe40 $q$=250 `ROC1`; `ROC5` ($w_{\text{AA}} = 1.4$) | Held-Out 10,203 `ROC1`; `ROC5` |
|---|---|---|---|---|---|---|
| `0p` **Primary Baseline (**$(55\cos -20)/2.1$**)** | **26.19 /** $-9.52$ **(0.364)** | **No (0 scalars)** | n/a | n/a | **0.8584 / 0.5628 / 0.1630; 0.8721 / 0.6158 / 0.2226** | 0.8676 / 0.5681 / 0.1392; 0.8820 / 0.6056 / 0.1938 |
| `0p` **Primary Structure-Only (**$w_{\textbf{AA}} = 0.0$**)** | **26.19 /** $-9.52$ **(0.364)** | **No (0 scalars)** | n/a | n/a | **0.8450 / 0.5505 / 0.1545; 0.8635 / 0.6086 / 0.2148** | 0.8604 / 0.5610 / 0.1368; 0.8764 / 0.5993 / 0.1924 |
| `0p` **Analytical Polymer-KA (slope** $D/2.1$**;** $(2.1a, -2.1b) = (55.00, -19.36)$**)** | **26.19 /** $-9.22$ **(0.352)** | **No (0 PDB/3Di)** | **n/a** | **0.3301 / 3.11** | **n/a (rounded to** $(55, -20)$ **above)** | n/a |
| `0p` **Analytical Polymer-KA (**$H_{\textbf{syn}} = 3.0$ **bits,** `int8`**;** $(2.1a, -2.1b) = (53.61, -18.53)$**)** | **25.53 /** $-8.82$ **(0.346)** | **No (0 PDB/3Di)** | **n/a** | **0.3301 / 3.00** | **0.8599/0.5607/0.1634; 0.8740/0.6158/0.2214** | n/a |
| `0p` **Analytical Polymer-KA (**$H_{\textbf{syn}} = 2.5$ **bits,** `int8`**;** $(2.1a, -2.1b) = (47.33, -14.94)$**)** | **22.54 /** $-7.11$ **(0.316)** | **No (0 PDB/3Di)** | **n/a** | **0.3301 / 2.50** | **0.8580/0.5676/0.1585; 0.8746/0.6185/0.2189** | n/a |
| `0p` **Analytical Polymer-KA (**$H_{\textbf{syn}} = 2.0$ **bits,** `int8`**;** $(2.1a, -2.1b) = (41.20, -11.73)$**)** | **19.62 /** $-5.58$ **(0.285)** | **No (0 PDB/3Di)** | **n/a** | **0.3301 / 2.00** | **0.8610/0.5672/0.1591; 0.8768/0.6165/0.2179** | n/a |
| Stock `subMat3Di(bitFactor = 2.1)` reference ($w_{\text{AA}} = 1.4$ / 0.0) | n/a | Yes (VQ-VAE) | 0.3346 / n/a / n/a | n/a | 0.8482/0.5318/0.1190; 0.8700/0.5724/0.1612 | 0.8473/0.5416/0.1011; 0.8636/0.5829/0.1438 ($w_{\text{AA}} = 0$: 0.8231/0.5205/0.1047; 0.8442/0.5628/0.1490) |

**Supplementary Table S8d |** Retrieval Across SW Scalings and Aligned LDDT at the Primary Scale

| SW Scaling Map | SCOPe Fold `ROC5` (0.0/1.4) | CATH $q$=1k `T ROC5` (0.0/1.4) | HOMSTRAD $F_1$ (aln LDDT) | MALIDUP $F_1$ (aln LDDT) | MALISAM $F_1$ (aln LDDT) |
|---|---|---|---|---|---|
| `0p` **primary** $(55, -20)$ | 0.2149 / 0.2229 | 0.1585 / 0.1598 | 0.8704 (0.7833) / 0.8810 (0.7862) | 0.6675 (0.6428) / 0.6729 (0.6461) | 0.4286 (0.5036) / 0.4345 (0.5102) |
| `0p` sensitivity $(55, -22)$ | 0.2140 / 0.2175 | 0.1544 / 0.1575 | n/a | n/a | n/a |
| synthetic polymer-KA $H_{syn} = 3.0$ $(53.61, -18.53)$ | 0.2155 / 0.2214 | 0.1588 / 0.1601 | n/a | n/a | n/a |
| synthetic polymer-KA $H_{syn} = 2.5$ $(47.33, -14.94)$ | 0.2155 / 0.2189 | 0.1598 / 0.1613 | n/a | n/a | n/a |
| synthetic polymer-KA $H_{syn} = 2.0$ $(41.20, -11.73)$ | 0.2161 / 0.2179 | 0.1624 / 0.1611 | n/a | n/a | n/a |

*Native int8 and `--tm-fast1` retrieval figures appear in Table S2. Compact fixed-width layouts and the five-level prefix-coded reference appear in Table S8e.*

**Supplementary Table S8e |** SCOPe40 Compact Packed Byte Layouts and Pure Polymer-Null Retrieval ($w_{\text{AA}} = 1.4$)

| Layout | Stage-2 Bytes | Total Bytes | Total B/res | ROC5 (Family / Superfamily / Fold) | ROC1 (Family / Superfamily / Fold) | Max ROC5 Drift vs. FP32 (pp) | Fold ROC5 Gain vs. Default Foldseek (pp) |
|---|---|---|---|---|---|---|---|
| FP32 | 428,735,340 | 448,822,991 | 230.30772 B/res | 0.87209 / 0.61582 / 0.22259 | 0.85843 / 0.56278 / 0.16304 | Reference | n/a |
| 8-bit fixed-width | 107,183,835 | 127,271,486 | 65.30772 B/res | 0.87274 / 0.61557 / 0.22310 | 0.85786 / 0.56181 / 0.16310 | 0.06502 | n/a |
| 4-bit fixed-width | 53,591,918 | 73,679,569 | 37.80772 B/res | 0.87191 / 0.61448 / 0.21882 | 0.85378 / 0.56033 / 0.16426 | 0.37746 | n/a |
| Five-level prefix-coded reference (padded) | 26,795,959 | 46,883,610 | 24.05772 B/res | 0.86413 / 0.59218 / 0.19310 | 0.84318 / 0.53237 / 0.14573 | 2.94869 | +3.19 |
| 2-bit fixed-width control | 26,795,959 | 46,883,610 | 24.05772 B/res | 0.86015 / 0.57331 / 0.17692 | 0.84016 / 0.51042 / 0.12625 | 4.56708 | +1.57 |
| Foldseek default scoring, unindexed | n/a | 16,655,471 | 8.54654 B/res | 0.86995 / 0.57239 / 0.16117 | n/a | n/a | Reference |
| Foldseek preindexed, SCOPe40 / CATH S40 | n/a | n/a | ~55–70 | n/a | n/a | n/a | n/a |

The layout covers 1,948,797 residues and 20,087,651 shared bytes for FP16 $C_\alpha$ coordinates, amino acids, 8-bit Stage-1 vectors, and metadata. The five-level layout occupies 22.06062 B/res unpadded and 22.08364 B/res unpadded with the domain-offset index. The two quantized rows at 24.05772 B/res use different encodings. All compact `0p` runs use the same SCOPe40 q250 shortlist at $w_{\text{AA}} = 1.4$.

### 9 Supplementary Note 8: Live `DaliLite.v5`, Ancestral Cas13an, Bacterial Defense HEPN, and Class 2 CRISPR–Cas Benchmarks

Fig. 3 compares `0p` with live `DaliLite.v5` and Foldseek across three CRISPR–Cas benchmarks. Using 0.640 as an empirical Stage-1 cosine cutoff retains all 40 canonical-to-ancestral Cas13 pairs and all nine RuvC/HNH pairs (Tables S9a and S9c). This cutoff is the rounded mean of the calibrated SCOPe40 Fold cutoffs at $\alpha = 0.10$.

1. **Ancestral Cas13an and Single-HEPN Defense Ribonucleases vs. Canonical Cas13 (Yoon et al., *Science*** 385**, 538–543, 2024; Supplementary Tables S9a–S9b).** Five AlphaFold DB ancestral models (zero experimental PDBs at $\geq$ 40% identity; 449–577 aa: flagship **Cas13an13** `AF-A0A7C5SD50` [449 aa, pLDDT 73.4, 7% identity to *Lbu*Cas13a `5XWY`], **Cas13an8** `AF-A0A951VEH7` [474 aa], **Cas13an2** `AF-A0A1L3JC97` [490 aa, validated `R127A/H132A`, `R363A/H368A`], **Cas13an3** `AF-A0A2G2MTR3` [482 aa], **Cas13an1**

`AF-A0A5M8P998` [577 aa]) plus single-HEPN defense ancestors **AbiD/F** (`AF-A0A3S5XYX8`, 184 aa) and **HEPT** (`5YEP:B`, 131 aa) are searched against eight canonical Cas13a/b/bt/c/d targets (736–1,215 aa: `5WTK`, `5XWP`, `5XWY`, `6DTD`, `7VTI`, `AF-A0A9X2MGT7`, `6E9E` [863 aa], `6E9F`) in **11,202 SCOPe40 decoys** (28 curated R-X$_{4–5}$-H motifs). Live `DaliLite.v5` confirms 8/8 Cas13an13 targets ($Z = 6.5$–$12.0$, median 10.05; 4.00 s/pair) while `0p` 3D-SW at $w_{\text{AA}} = 1.4$ recovers at least one HEPN2 site within four residues in 8/8 targets and both HEPN2 sites exactly in 7/8. For the three catalytically inactive alanine mutants (`5XWP`, `5XWY`, `6E9F`), structure-only Gotoh SW at $w_{\text{AA}} = 0$ recovers both sites exactly in 2/3, with offsets of $\Delta R = +4$ and $\Delta H = +5$ for `5XWP`. At $w_{\text{AA}} = 1.4$, 3D-SW recovers both sites exactly in 3/3.

2. **CRISPR–Transposon RuvC/HNH Catalytic Benchmark (9 pairs across 5 chains of 4 proteins, 30 literature-defined catalytic correspondences; Supplementary Table S9c).** Pairs SpCas9 (`4oo8A`/`4oo8D`, deposited 1,372 aa; canonical UniProt Q99ZW2 1,368 aa), LbCas12a (`5id6A`, 1,190 aa MSE-stripped), OgeuIscB (`8cszD`, 496 aa), and ISDra2 TnpB (`8exaA`) against 30 literature-mutagenesis RuvC-I/II/III and HNH correspondences (Nishimasu et al., *Cell* 2014; Yamano et al., *Mol. Cell* 2017; Altae-Tran et al., *Science* 2021; Karvelis et al., *Nature* 2021; Schuler et al., *Science* 2022). Live `DaliLite.v5` (competing baseline, not ground truth) reaches 26/30 (86.7%) exact (0/3 on SpCas9–LbCas12a at $Z = 2.6$, 4/5 on SpCas9–OgeuIscB vs. 5/5 for `0p`).

3. **Class 2 RuvC vs. HEPN Effector Benchmark (40 biological homology pairs; Supplementary Table S9d).** Ten positives among five RNase-H-fold RuvC endonucleases (`4OO8`, `5CZZ`, `5ID6`, `5B43`, `7LYT`) versus 30 negatives: five pairs against HEPN ribonuclease LshCas13a (`5W1H`, 1,301 aa) and 25 against five non-`c.55` SCOPe40 decoys (`d16vpa_`, `d1a0ia1`, `d1a0tp_`, `d1a12a_`, `d1a1ia1`). Live `DaliLite.v5` (competing baseline; 29-aa `d1a1ia1` is below DALI's import minimum and scores no-hit) reaches 0.995 pooled AUROC, 1.000 cross-clade AUROC, and 0.975 5-query ROC1. On the same 40 pairs, `0p` pooled AUROC is 0.9667 for one pass at $w_{\text{AA}} = 0.0$, 0.9767 for one pass at $w_{\text{AA}} = 1.4$, and 0.9900 for two passes at $w_{\text{AA}} = 1.4$. Each arm returns 10/10 positives. Table S9d also reports a secondary expanded directed-pair control.

**Supplementary Table S9a |** Ancestral Cas13an, Canonical Cas13, and Single-HEPN Retrieval in 11,202 SCOPe40 Decoys

| Search Direction & Method | Prefilter / $E \leq 1.0$ ($E \leq 10$) | $< 5$ SCOPe40 FPs $\uparrow$ | Median SCOPe40 FPs $\downarrow$ | Any HEPN Exact $\uparrow$ | Any HEPN ($\pm 4$) $\uparrow$ | Mean SVA $P$(Fold) / DALI $Z$ |
|---|---|---|---|---|---|---|
| **Cas13an → Cas13 ($n = 40$):** Live `DaliLite.v5` (`dali.pl`, 11,130 SCOPe40 decoys; 8.1 min on 12 CPUs / 1.49 core-h/query) | 40/40 ($Z \geq 2.0$) | **29/40 (72.5%)** (23/40 at 0 FPs) | **0.0** | **22/40** | **28/40** | Median $Z = 5.95$ (20/40 $Z \geq 6$) |
| **Cas13an → Cas13 ($n = 40$):** Default Foldseek 3Di+AA (merged DB, `-e 10`, `--max-seqs 1000`) | 14/40 / 0/40 (14/40) | 1/40 | 53.0 (hits) | n/a | n/a | min $E = 1.31$ |
| **Cas13an → Cas13 ($n = 40$):** Prefiltered Foldseek 3Di+AA (`-e inf`, `--max-seqs 1000` merged / `12000` archive) | 30/40 (39/40) / 0/40 (14/40) | 1/40 (2/40) | 246.0 (544.5) | 12/40 | 13/40 | min $E = 1.31$ |
| **Cas13an → Cas13 ($n = 40$):** Exhaustive Foldseek 3Di+AA (merged 11,217 DB) | 40/40 / 0/40 (17/40) | 2/40 | 607.5 | 12/40 | 13/40 | min $E = 1.31$ |
| **Cas13an → Cas13 ($n = 40$):** **Pure `0p` 1D Gotoh SW (0.0 / 1.4)** | **40/40 CRC@0.10** | 23/40 / 20/40 | 2.0 / 2.5 | 18/40 / **20/40** | 22/40 / **23/40** | n/a |
| **Cas13an → Cas13 ($n = 40$):** **`0p` 3D-rescored SW (0.0 / 1.4)** | **40/40 CRC@0.10** | 10/40 / 11/40 | 79.5 / 65.5 | 18/40 / **20/40** | 22/40 / **23/40** | n/a |
| **Cas13 → Cas13an ($n = 40$):** Live `DaliLite.v5` (`dali.pl`, 11,130 SCOPe40 decoys; 22.0 min on 12 CPUs / 4.11 core-h/query) | 40/40 ($Z \geq 2.0$) | 23/40 (57.5%) (20/40 at 0 FPs) | 0.5 | **22/40** | **28/40** | Median $Z = 5.95$ (20/40 $Z \geq 6$) |
| **Cas13 → Cas13an ($n = 40$):** Default Foldseek 3Di+AA (merged DB, `-e 10`, `--max-seqs 1000`) | 14/40 / 0/40 (14/40) | 3/40 | 10.0 (hits) | n/a | n/a | min $E = 1.01$ |
| **Cas13 → Cas13an ($n = 40$):** Prefiltered Foldseek 3Di+AA (`-e inf`, `--max-seqs 1000` merged / `12000` archive) | 27/40 (40/40) / 0/40 (14/40) | 2/40 (2/40) | 162.0 (727.0) | 10/40 | 12/40 | min $E = 1.01$ |
| **Cas13 → Cas13an ($n = 40$):** Exhaustive Foldseek 3Di+AA (merged 11,217 DB) | 40/40 / 0/40 (15/40) | 2/40 | 737.0 | 10/40 | 12/40 | min $E = 1.01$ |
| **Cas13 → Cas13an ($n = 40$):** **Pure `0p` 1D Gotoh SW (0.0 / 1.4)** | **40/40 CRC@0.10 (cosine 0.675–0.843)** | 17/40 / 21/40 | 6.5 / 3.0 | 18/40 / **20/40** | 22/40 / **23/40** | mean 331 / 319 pairs |
| **Cas13 → Cas13an ($n = 40$):** **`0p` 3D-rescored SW (0.0 / 1.4)** | **40/40 CRC@0.10 (cosine 0.675–0.843)** | 18/40 / 22/40 (19/40 0 FP) | 6.0 / 3.0 | 18/40 / **21/40** | 22/40 / **24/40** | mean 331 / 319 pairs |
| **AbiD/F & HEPT → Cas13/an ($n = 26$):** Exhaustive Foldseek 3Di+AA (merged 11,217 DB) | 26/26 / 1/26 (4/26) | 3/26 | 773.0 | 6/26 | 7/26 | min $E = 0.74$ (`AbiD/F -> an3`) |
| **AbiD/F & HEPT → Cas13/an ($n = 26$):** **Pure 0p 1D Gotoh SW (1.4)** | **26/26 CRC@0.10** | **4/26** | **158.5** | **7/26** | **7/26** | `AbiD/F -> an13`: 0 FPs ($P = 0.930$) |

*The DALI HEPN counts use the same 40 pairwise alignments in both directions. The SCOPe40 false-positive ranks are computed separately for each query direction.*

*Merged 11,217-entry database (11,202 SCOPe40 decoys + 15 Cas/HEPN structures; 89,616 decoy pairs in Fig. 3c; 99th-percentile unsuperposed `0p`+seq cutoff at $Z = 3.43$). Default Foldseek (`-e 10 --max-seqs 1000`) misses 26/40 canonical-to-ancestral pairs and returns 0/40 at $E \leq 1.0$ (min $E = 1.01$; 3/40 at $< 5$ FPs); exhaustive Foldseek also returns 0/40 at $E \leq 1.0$ (15/40 at $E \leq 10$, median 737 FPs, 2/40 at $< 5$ FPs).*

*`0p` Cas13an audit at $(55, -20)$: flagship Cas13an13 has **7/8 zero-FP** (Stage-1 cosines 0.757–0.843 vs. the transfer cutoff of 0.640), **7/8 exact HEPN2** ($\Delta R = 0, \Delta H = 0$ at $w_{AA} = 1.4$; 6/8 at*

$w_{AA} = 0.0$*), and* ***8/8*** *within-4 HEPN alignments (mean 319 aligned pairs). The* $(55, -22)$ *sensitivity arm also preserves 7/8 zero-FP and 8/8 within-4 recovery; zero-PDB* $H_{syn} = 2.0$ $(41.20, -11.73)$ *remains a softer sensitivity scaling rather than the primary constant.*

**SCOPe40 decoys that outrank Cas13–Cas13an hits under `0p` 3D-SW (**$w_{\mathbf{AA}} = 1.4$**)**

| Query–Target Set | Outranking Decoy Hits | All-$\alpha$ | RNase H-like (`c.55.3`) | HEPN-Containing Superfamily (`a.24.16`) |
|---|---|---|---|---|
| Cas13an13 → PbuCas13b | 153 | 132/153 (86%) | 1 | 0 |
| Cas13an → canonical Cas13 (40 pairs) | 5,949 | 80% | 15 | 17 |
| Canonical Cas13 → Cas13an (40 pairs) | 2,345 | 67% | 5 | 9 |
| Both directions (80 pairs) | 8,294 | n/a | 20/8,294 ($< 0.3\%$) | 26 |

PbuCas13b is the only canonical target for which any decoy outranks a Cas13an13 hit. Ferritin-like (`a.25`, 29 hits) and Globin-like (`a.1`, 24 hits) are the most frequent folds among its 153 outranking decoys. The denominator across the 80 directed pairs counts decoy hits separately for each pair.

**Supplementary Table S9b |** Flagship Cas13an13 and AbiD/F Pairwise Breakdown vs. `DaliLite.v5`, `0p`, and Foldseek

| Query & Target (`HEPN2` Motif) | Live `DaliLite.v5` ($Z$, $\Delta R, \Delta H$, R/H mean $C_\alpha$ Å) | Exhaustive Foldseek 3Di+AA (merged DB $E$, FPs, HEPN2 Status) | **Pure 0p SW** $w_{\mathbf{AA}} = 0.0$ **(FPs,** $\Delta R, \Delta H$**, R/H mean** $C_\alpha$ **Å)** | **0p 3D-SW** $w_{\mathbf{AA}} = 1.4$ **(FPs, transferred** $P(\mathbf{Fold})$**,** $\Delta R, \Delta H$**, R/H** $C_\alpha$ **Å)** |
|---|---|---|---|---|
| **Cas13an13 → EsCas13d (`6E9E`, `RNTVCH`)** | $Z = 6.6$, $\Delta = 0, 0$ (2.45 Å; 274 pairs, Kabsch RMSD 4.37 Å) | $E = 28.2$, 1,741 FPs, shifted $-138$ aa | **0 FPs,** $\Delta = 0, 0$ **(9.98 Å)** | **0 FPs,** $P = 0.784$**,** $\Delta = 0, 0$ **(6.64 Å; 323 pairs)** |
| **Cas13an13 → EsCas13d (`6E9F*`, `ANTVCA`)** | $Z = 6.5$ (Yoon 7.1), $\Delta = 0, +1$ (3.78 Å) | $E = 1.45$, 87 FPs, shifted $-119$ aa | **0 FPs,** $\Delta = 0, 0$ **(10.96 Å)** | **0 FPs,** $P = 0.758$**,** $\Delta = 0, 0$ **(11.85 Å; 305 pairs)** |
| **Cas13an13 → LshCas13a (`5WTK`, `RNYISH`)** | $Z = 10.0$, $\Delta = 0, 0$ (2.34 Å) | $E = 6.82$, 117 FPs, truncated $-140$ aa | **0 FPs,** $\Delta = 0, 0$ **(12.55 Å)** | **0 FPs,** $P = 0.940$**,** $\Delta = 0, 0$ **(11.23 Å; 329 pairs)** |
| **Cas13an13 → LbuCas13a (`5XWY*`, `ANYIAA`)** | $Z = 10.1$ (Yoon 10.2), $\Delta = 0, 0$ (1.41 Å) | $E = 4.25$, 45 FPs, $\Delta = 0, 0$ | **0 FPs,** $\Delta = 0, 0$ **(17.21 Å)** | **0 FPs,** $P = 0.920$**,** $\Delta = 0, 0$ **(16.42 Å; 326 pairs)** |
| **Cas13an13 → LbuCas13a (`5XWP*`, `ANYIAA`)** | $Z = 12.0$, $\Delta = +3, +2$ (5.79 Å) | $E = 5.50$, 156 FPs, $\Delta = 0, 0$ | **0 FPs,** $\Delta = +4, +5$ **(21.96 Å)** | **0 FPs,** $P = 0.930$**,** $\Delta = 0, 0$ **(21.90 Å; 334 pairs)** |
| **Cas13an13 → PbuCas13b (`6DTD`, `RNAFSH`)** | $Z = 9.9$ (Yoon 9.0), $\Delta = 0, 0$ (1.36 Å) | $E = 6.82$, 63 FPs, truncated upstream | **24 FPs,** $\Delta = 0, 0$ **(25.30 Å)** | **153 FPs (14 FPs 1D),** $P = 0.131$**,** $\Delta = 0, 0$ **(25.05 Å; 295 pairs)** |
| **Cas13an13 → Cas13bt3 (`7VTI`, `RAFFAHH`)** | $Z = 10.9$, $\Delta = -1, -2$ (4.66 Å) | $E = 6.82$, 156 FPs, shifted $-8, -6$ | **0 FPs,** $\Delta = -1, -2$ **(20.87 Å)** | **0 FPs,** $P = 0.769$**,** $\Delta = -1, -2$ **(21.08 Å; 286 pairs)** |
| **Cas13an13 → FndCas13c (`AFDB`, `RNSIAH`)** | $Z = 12.0$ (Yoon 13.1), $\Delta = 0, 0$ (2.35 Å) | $E = 2.65$, 1 FP, $\Delta = 0, 0$ | **0 FPs,** $\Delta = 0, 0$ **(12.76 Å)** | **0 FPs,** $P = 0.935$**,** $\Delta = 0, 0$ **(12.96 Å; 354 pairs)** |
| **AbiD/F → Cas13an13 (`AFDB`, `RNHVAH`)** | $Z = 7.9$ (`lali = 122`) | 0 FPs, False | **2 FPs, HEPN exact (4.20 Å)** | **0 FPs,** $P = 0.930$**, True (4.73 Å)** |
| **HEPT → Cas13an13 (`AFDB`, `RNHVAH`)** | $Z = 3.7$ (`lali = 76`, True) | False | Conformal CRC@0.10 | Stage-1 CRC@0.10 survival |

*Fig. 3a `Cas13an13 -> EsCas13d (6E9E)` mean HEPN2 R/H* $C_\alpha$ *displacement after whole-alignment rigid superposition: 6.64 Å (6.6 Å) across 323 aligned pairs (`0p` 3D-SW; mean 319 aligned pairs across all 8 canonical targets), 35.42 Å across 336 pairs (exhaustive Foldseek), and 2.45 Å across 274 pairs (`DaliLite.v5`). Full-database live `DaliLite.v5` runs against 11,130 importable SCOPe40 decoys (72 of 11,202 fail DALI import: 66 below DALI's 30-aa chain minimum, 5 `dsspcmbi` heavy-atom errors, 1 `PUU`; `0p` and Foldseek rankings are identical on the 11,130 intersection; all 40/40 forward and 40/40 reverse Cas13 pairs exceed* $Z = 2.0$*,* $\min Z = 2.3$*; pairs below* $Z = 2.0$ *receive* $Z = 0$ *and rank behind* $Z \geq 2.0$ *hits; DB import 536.9 s on 12 CPUs). `Cas13an13` scores 8/8 at 0 FPs in 6.2 min / 1.15 core-h; across 5 Cas13an queries DALI averages 8.1 min / 1.49 core-h (29/40* $< 5$ *FPs, 23/40 0 FPs); across 8 canonical Cas13 queries DALI averages 22.0 min / 4.11 core-h (23/40* $< 5$ *FPs, 20/40 0 FPs).* At 1% of the 11,130 importable decoys, the live DALI rank cutoff is 111.

**Supplementary Table S9c |** CRISPR–Transposon RuvC/HNH Catalytic Benchmark (9 Pairs, 30 Literature Sites)

| Alignment Pipeline (0 Neural Weights) | Pairs Returned | $F_1$ vs. Archived DALI Alignment ↑ | $\text{Prec}_{\pm 4}$ ↑ | Aligned LDDT ↑ | Exact Catalytic (/30) ↑ | Motif Window ↑ | Median Catalytic $C_\alpha$–$C_\alpha$ (Å) ↓ |
|---|---|---|---|---|---|---|---|
| Foldseek 3Di+AA ($E \leq 10^{-3}$) | 0/9 | 0.0000 | 0.0000 | 0.0000 | 0/30 (0.0%) | 0.000 | n/a |
| Exhaustive Foldseek 3Di (0.0) | 9/9 | 0.0944 | 0.2825 | 0.3877 | 8/30 (26.7%) | 0.285 | 19.82 |
| Exhaustive Foldseek 3Di+AA (1.4) | 9/9 | 0.1201 | 0.4008 | 0.4706 | 9/30 (30.0%) | 0.285 | 8.45 |
| Classical TM-align | 9/9 | 0.1510 | 0.2895 | 0.4627 | 6/30 (20.0%) | 0.270 | 21.71 |
| **0p polymer-null 3D-rescored SW (0.0 / 1.4)** | **9/9** (CRC@0.10, cosine 0.745–0.912) | n/a | n/a | n/a | 12/30 / 15/30 | 0.3243 / 0.3758 | n/a |
| `0p` two-pass 3D-rescored SW (0.0 / 1.4) | 9/9 | n/a | n/a | n/a | 12/30 / 15/30 | n/a | n/a |
| *External multi-domain aligner ref.:* Stock 3Di + LoL-align (1.4) | 9/9 | 0.3472 | 0.4646 | 0.5370 | 18/30 (60.0%) | 0.521 | 7.55 |
| **Live `DaliLite.v5` (`dali.pl`), competing baseline (**$Z = 2.5$–$10.5$**)** | **9/9** | n/a | n/a | n/a | **26/30 (86.7%; 4/5 Cas9–IscB)** | **0.715** | n/a |
| Archived DALI reference alignments ($Z = 4.4$–$12.2$; define the $F_1$ columns; not ground truth) | 9/9 | 1.0000 | 1.0000 | 0.6668 | 29/30 (96.7%; 4/5 Cas9–IscB) | 0.782 | 1.85 |

*Live `DaliLite.v5` is an unedited fresh run (3 unaligned, 1 misaligned of 4 non-exact sites); archived DALI alignments define the* $F_1$ *columns only. Fixed-backbone catalytically dead alanine-mutagenesis control: deposited `4oo8A`/`4oo8D` already carry `D10A/H840A` (7/30 reference pairs already involve Ala, and `0p` aligns 5/5 on `4oo8A`–`8cszD`). Mutating catalytic sites to Ala at fixed backbone confirms geometry-driven alignment: `0p` 3D-SW (*$w_{AA} = 1.4$*) exact catalytic recovery is* ***15/30*** *(50.0%; window 0.376) for both deposited and query-to-Ala controls, and* ***16/30*** *(53.3%;*

*window 0.394) under both-to-Ala; backbone-only 3D-SW ($w_{AA} = 0.0$) is invariant at **12/30** (40.0%; window 0.324).*

**Supplementary Table S9d |** Class 2 RuvC vs. HEPN Effector Benchmark (40 Biological Homology Pairs)

| Search Method | Positive Hits (/10) | Positive $F_1$ vs. Archived DALI Alignment ↑ | Ortholog / CasΦ $F_1$ | Pooled AUROC (10 Pos vs. 30 Decoys) ↑ | Cross-Fold AUROC (vs. 1,301-aa Cas13a) ↑ | 5-Query Mean Per-Query AUROC ↑ |
| --- | --- | --- | --- | --- | --- | --- |
| **Live `DaliLite.v5` (`dali.pl`), competing baseline** | **10/10** | 0.4940 | 0.7672 / 0.5392 | **0.9950** | **1.0000** | **0.9958** |
| Foldseek 3Di+AA ($E \leq 10^{-3}$) | 2/10 | 0.1117 | 0.5587 / 0.0000 | 0.6000 | 0.6000 | 0.6000 |
| Exhaustive Foldseek 3Di (0.0) | 10/10 | 0.1188 | 0.5290 / 0.0326 | 0.8850 | 0.6800 | 0.8958 |
| Exhaustive Foldseek 3Di+AA (1.4) | 10/10 | 0.1435 | 0.5587 / 0.0794 | 0.7917 | 0.7200 | 0.8542 |
| *External multi-domain aligner ref.:* Stock 3Di + LoL-align (1.4) | 10/10 | 0.2177 | 0.6809 / 0.2038 | 0.8733 | 0.8400 | n/a |
| `Op` one-pass 3D-SW (0.0) | 10/10 | 0.1720 | 0.5994 / 0.1293 | 0.9667 | 0.8200 | 0.9667 |
| `Op` one-pass 3D-SW (1.4) | 10/10 | 0.1754 | 0.5959 / 0.1400 | 0.9767 | 0.8800 | 0.9750 |
| `Op` two-pass 3D-SW (1.4) | 10/10 | 0.1754 | 0.5959 / 0.1400 | 0.9900 | 0.9400 | 0.9917 |

**Expanded directed-pair control (20 positives against 5 HEPN and 56,010 SCOPe40 negatives)**

| `Op` Alignment | $w_{AA}$ | Pooled AUROC | HEPN-Only AUROC | Mean Per-Query AUROC |
| --- | --- | --- | --- | --- |
| One-pass 3D-SW | 0.0 | 0.9924 | 0.8400 | 0.9915 |
| One-pass 3D-SW | 1.4 | 0.9939 | 0.8800 | 0.9937 |
| Two-pass 3D-SW | 0.0 | 0.9922 | 0.8100 | 0.9913 |
| Two-pass 3D-SW | 1.4 | 0.9973 | 0.9400 | 0.9978 |

The 40-pair panel supplies pooled and cross-fold AUROC, positive hit counts, and $F_1$. The five-query mean AUROC uses four outgoing positives and six negatives per query, drawing on ten reciprocal positive scores in addition to the 40-pair panel. Positive $F_1$ measures exact residue-pair agreement with archived DALI paths.
